# Modern Tree View: a script–GUI hybrid workflow with many alternative layouts for interactive phylogenetic and clustering tree visualization

**DOI:** 10.64898/2026.12.27.776856

**Authors:** Dalang Yu, Jiayun Xv, Tong Zhou, Xia Wu, Fengwang Wang, Haipeng Li, Guangchuang Yu, Ming Zhao

## Abstract

Visualizing phylogenetic and clustering trees alongside multi-omic data is critical to evolutionary genomics and comparative biology. Yet current tools face two limitations: scripted frameworks ensure reproducibility but hinder interactive refinement, whereas graphical user interfaces enable direct manipulation without converting manual edits back into executable code; likewise, classic rectangular layouts are suitable for interpretation, whereas circular layouts gain compactness to accommodate large numbers of tips. Here we introduce Modern Tree View (MTV), a dual-module architecture (the MTV duology) orchestrating a desktop module (MTV-GUI) and an R package (MTV-yytree, distributed as yytree) atop a shared Java Swing rendering engine, paired with a novel half-stadium arch layout. By separating R-based figure specifications from the rendering process and using cached graphics, MTV-yytree maintains responsive interaction with 5,000 tip trees without redrawing the base layer across 600 stable frames. Interactive edits to nine types of graphical elements, including node snapping, are converted into executable R code, with reproducibility tests confirming byte-for-byte identical results across different viewing conditions. Together, MTV-GUI (22 total layouts including alpha and beta spiral layouts) and MTV-yytree (7 most practical layouts) span diverse trees; across 63 evaluations, the arch layout reduced tilted labels from 96-98% (full circle) to 39-40% while requiring less area on tall 193 tip canvases (2.07 vs 2.82 million px²). Applied to 57 human cytochrome P450 proteins with 11 tracks, fresh R sessions reproduced all 1,660,000 pixels while distinguishing fixed-geometry replay from layout-changed repositioning. By uniting interactive editing with reproducible R scripting, MTV advances publication-grade tree visualization for evolutionary and multi-omic communities.

## Introduction

Phylogenetic and hierarchical clustering trees have become foundational visual scaffolds for integrating evolutionary relationships and heterogeneous biological data across diverse research fields. Clear, space-efficient, and reproducible tree visualization is therefore critical to both biological discovery and scientific communication. Over the past two decades, tree visualization tools have evolved along three major technical paradigms, each reflecting distinct design priorities. First, standalone desktop graphical user interfaces (GUI), exemplified by FigTree(Rambaut 2018) and the earlier eGPS platform(Yu, et al. 2019), offer immediate visual feedback, intuitive zooming, and rapid styling without requiring programming expertise; however, they typically lack programmatic multitrack data binding and leave manual adjustments locked inside application-specific session files. Second, web-based interactive platforms—including iTOL(Letunic and Bork 2024), Evolview(Subramanian, et al. 2019), and tvBOT(Xie, et al. 2023)—provide rich browser controls, curated annotation templates, and, in the case of tvBOT, exportable JSON drawing states, yet they rely on remote web sessions, impose access or storage tiers for persistent projects, and are less readily embedded in offline automated bioinformatics pipelines. Third, scripting ecosystems bring rigorous reproducibility and programmatic data operations: in R, ape provides core phylogenetic structures(Paradis and Schliep 2019), ggtree and ggtreeExtra establish a layered grammar for mapping data onto trees and composing concentric or adjacent annotation tracks(Yu, et al. 2018; Xu, et al. 2021), serialized ggtree objects preserve trees, data, and drawing directives together(Xu, et al. 2022), and spiralize extends circular geometries to Archimedean spirals(Gu and Hübschmann 2022). In Python, ETE 4 and TreeProfiler scale interactive exploration and metadata summarization to massive phylogenies(Deng, et al. 2026), while recent hybrid tools such as TreeViewer(Bianchini and Sánchez-Baracaldo 2024)and Heat-tree(Foster, et al. 2026) bridge modular GUI manipulation with command-line or multi-language interfaces.

Despite the diversity of available tools, two fundamental bottlenecks remain in preparing publication-quality annotated phylogenies. The first is the disconnection between scripted reproducibility and graphical interactivity. Script-generated figures offer limited support for both direct graphical refinement (e.g., adding arrows, rectangles, and Bézier curves) and interactive exploration of node-level information. Refining figures in external vector editors breaks the link to the underlying analysis script, whereas manually specifying graphical coordinates in code is tedious and unintuitive. Bridging this gap requires translating direct graphical edits into executable scripts while distinguishing canvas-anchored callouts from identifier-anchored tree annotations across changes in tree layout or canvas dimensions. The second bottleneck is the geometric trade-off between label legibility and spatial compactness in standard tree layouts. Rectangular layouts facilitate easy interpretation of the tree and annotation track alignment but become vertically inefficient as tip counts increase. Circular layouts improve spatial compactness but rotate most tip labels away from horizontal, reducing readability. Semicircular layouts alleviate angular wraparound but remain susceptible to label crowding. Combining straight flanks with a curved crown could offer a middle ground, provided that its spatial trade-offs are quantitatively evaluated across tree sizes and canvas aspect ratios.

Building on our previous development of the eGPS platform(Yu, et al. 2019; Zhang, et al. 2026) and eGPS-oneBuilder(Yu, et al. 2026) for integrated tree construction and interactive interpretation, we designed MTV as a complementary dual-module system that addresses both bottlenecks within one unified rendering engine. On one hand, MTV-GUI operates inside the eGPS2 desktop workbench for interactive exploration, 22-layout switching, Creative mode topology and branch-length editing, and JSONC parameter reuse. Complementarily, MTV-yytree (R package) brings declarative ggplot-style multitrack annotation, interactive hover inspection, direct manipulation of nine free-form graphical primitives with node snapping, real-time R code generation for reproducible replay, and native editable vector export into R workflows. Alongside this hybrid architecture, we formulate and systematically evaluate a novel half-stadium arch layout that combines two straight vertical flanks with a semicircular crown. Below, we present the architecture and cached rendering performance of the MTV duology, validate pixel-exact recovery of human interactive edits as R code, detail its multitrack and free-form annotation suite, survey its 29 combined layouts across MTV-GUI and MTV-yytree, quantitatively benchmark the arch layout across 63 tree–canvas configurations, and demonstrate the complete workflow on the evolution and multi-tissue expression of the 57-member human cytochrome P450 protein superfamily.

## Results

### The architecture of MTV orchestrates the strengths of standalone GUI and R communities

MTV consists of two complementary modules that support interactive tree exploration and reproducible figure generation through a shared layout and rendering engine (Fig. 1a; Table 1). **MTV-GUI** is integrated into the cross-platform eGPS2 desktop workbench (Fig. 1b; Supp. Fig. S1) for interactive browsing, multi-selection styling, clade collapsing, subtree extraction, creative mode tree curation, and declarative styling through standardized VOICE(Zhang, et al. 2026) parameters. **MTV-yytree** (R package yytree) combines the flexibility of R for data manipulation and analysis with the rendering capabilities of Java. It directly integrates R data structures with an independent, reusable Java process for tree visualization (Fig. 1a). Each yytree object contains only standard R data structures, allowing figures to be saved, restored, and reproduced using standard R functions. Both interactive and scripted figure exports use the same vector rendering engine, ensuring consistent graphical output in editable PDF, SVG, and native PPTX formats.

**Figure 1.**
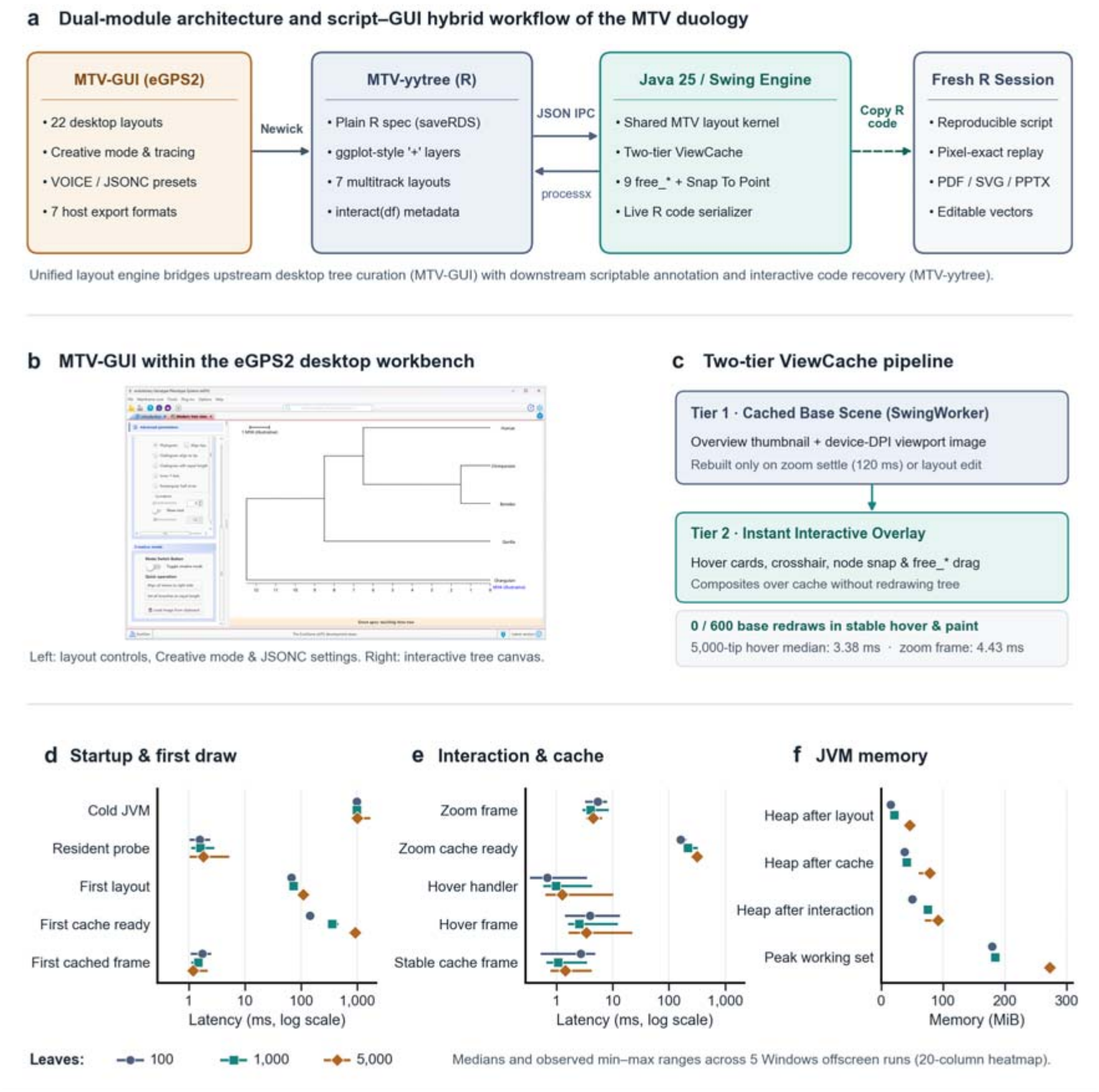
Dual-module architecture, desktop interface, and cached rendering performance of Modern Tree View. **a** MTV duology architecture linking upstream desktop curation (MTV-GUI, exporting Newick) with downstream plain-R specifications (MTV-yytree) rendered by a shared Java 25/Swing engine via processx JSON-lines IPC and manually copied R code (dashed arrow) for editable PDF/SVG/PPTX export. **b** Default MTV-GUI interface in eGPS2 showing layout, Creative mode, and JSONC controls beside the great-ape teaching tree. **c** Two-tier ViewCache pipeline separating background SwingWorker viewport caching (Tier 1, 120 ms zoom settle) from zero-redraw overlay compositing (Tier 2; 0/600 base redraws). **d–f** Offscreen Windows benchmark across 100-, 1,000-, and 5,000-tip aligned rectangular trees with 20 heatmap columns and hover metadata (five formal runs per size; points show medians, lines show min–max ranges): startup and initial rendering (**d**), interactive zoom/hover latency (**e**; 5,000-tip hover median 3.38 ms), and JVM heap / peak working set (**f**; 272.46 MiB at 5,000 tips). *Alt text:* Six-panel figure displaying the MTV duology workflow diagram, eGPS2 desktop interface, two-tier cache schematic, and dot-and-range plots of startup latency, hover/zoom latency, and memory across 100 to 5,000 tips.

**Table 1.** Complementary capabilities and scope boundaries of MTV-GUI and MTV-yytree within the MTV duology.

| **Dimension** | **MTV-GUI (within eGPS2 workbench)** | **MTV-yytree (R package yytree + Java 25 engine)** | **Integration & boundary notes** |
|---|---|---|---|
| **Runtime & deployment** | Desktop plugin inside eGPS2 workbench (Java 25+) | Independent Swing preview spawned from R via processx (R 4.2+, eGPS2 runtime, Java 25+) | Shares core Java layout kernel; no shared binary project file |
| **Supported inputs** | Newick (formats 0–9), ITP tabular trees, node-style TSV | Newick strings/files, ape::phylo, hclust, R data frames & matrices | Neither natively parses NEXUS/BEAST; R users convert via ape/treeio |
| **Tree layouts** | 22 layouts: rectangular (6, incl. arch), circular (5, incl. inward), spiral (4), slant (1), unrooted (6) | 7 multitrack layouts: rect/rect_align, circ/circ_align, arch/arch_align, 4-way slant | Desktop favors broad exploration; R focuses on aligned multitrack publication figures |
| **Topology & branch editing** | Creative mode (add/merge/delete branches, multi-select drag, clipboard background tracing, collapse/extract) | Read-only topology in preview (upstream edits performed in R or MTV-GUI) | Upstream MTV-GUI edits hand off to MTV-yytree via standard Newick |
| **Annotations & inspection** | Clade callouts (sideward, in-situ, node-to-leaf), name search highlighting, batch styling | ggplot-style + layers: categorical strips, shared-scale heatmaps, MRCA callouts/shading, 9 free_* primitives, interact(df) hover cards | Complementary roles: desktop inspection vs scripted multi-omic integration |
| **State & code reproducibility** | 57 canonical VOICE parameters (51 synced to JSONC snapshots); no Undo in Creative mode | Plain serializable R objects (saveRDS) + live R code generator for free_* (100-step Undo, manual copy) | Both declarative, but parameter formats are distinct |
| **Export formats & backends** | 7 formats via eGPS host exporters: NWK, PDF, SVG, EPS, PPTX, PNG, JPG | 3 editable vector formats via shared drawScene(): PDF (Unicode fallback), SVG (Batik), PPTX (native text & vector cells) | Distinct export backends between desktop host and R engine |

To ensure smooth interaction with large, densely annotated trees, MTV-yytree uses a two-layer caching strategy that runs in the background (Fig. 1c). The first layer stores rendered images of the tree, and its associated data tracks at both overview and screen resolutions. These images are updated only when the layout changes or 120 ms after zooming stops. The second layer handles interactive elements, such as hover information, crosshairs, snapping guides, and shape dragging, without redrawing the underlying tree and data tracks.

Offscreen Windows benchmarks on 100-, 1,000-, and 5,000-tip trees with 20 heatmap columns and hover metadata confirmed stable, low-latency scaling (Fig. 1d–f). Starting the Java environment took a median of 0.97–1.00 s, while subsequent communication with the running Java process averaged 1.58–1.81 ms. For the 5,000-tip tree, the initial layout required 110.17 ms (full initial cache in 912.65 ms). Subsequent interactions remained responsive, with a median immediate display update time of 4.43 ms after zooming (full cache rebuild 316.81 ms including the 120 ms timer) and a median hover response time of 3.38 ms (Fig. 1e). Across all tree sizes, none of the 600 hover or routine screen updates required redrawing the underlying tree (0/600), while each of the 60 completed zoom operations triggered only one redraw. Memory usage increased predictably with tree size, with the 5,000-tip tree requiring a median Java heap memory of 92.17 MiB after interaction and a peak working set of 272.46 MiB (range 269.63–280.29 MiB; Fig. 1f).

### Human interactive edited graphics are recoverable from R code

In our previous efforts, MTV-GUI enabled reproducible visual styling through human-editable JSONC files (through VOICE feature on the eGPS platform(Zhang, et al. 2026)) in the dual-pane “Advanced parameters editor” (Fig. 2a; Supp. Figs. S2–S4). Reloading a saved configuration onto an 11-tip primate tree reproduced branch colors, support values, and tip alignment; however, it is still not powerful enough for complex figures. To achieve the greater flexibility of R scripting, we developed MTV-yytree, which converts direct graphical refinements into executable R expressions. Inside the interactive preview, users create, move, restyle, reorder (Z-order Forward/Backward), or delete nine free-form primitives with undo/redo (Fig. 2b,c). Pointer locations map to viewport-independent logical canvas coordinates—relative (0–1), percent (0–100%), or pixel—ensuring that zooming and panning never alter saved geometry or export dimensions. With “Snap To Point” enabled, anchors, line/arrow endpoints, polygon vertices, and Bézier control points lock onto tree nodes or aligned tips (Fig. 2b; Supp. Figs. S5–S6). Every edit updates a live code panel serializing all active free layers in drawing order as + free_*() calls; clicking *Copy code* transfers this block back into the user’s R script (Fig. 2c; Supp. Fig. S7). With “Follow snapped nodes” enabled, the endpoints of lines, arrows and cubic Bézier curves can follow a tip or a branching node across layouts. Other points retain their specified canvas coordinates.

**Figure 2.**
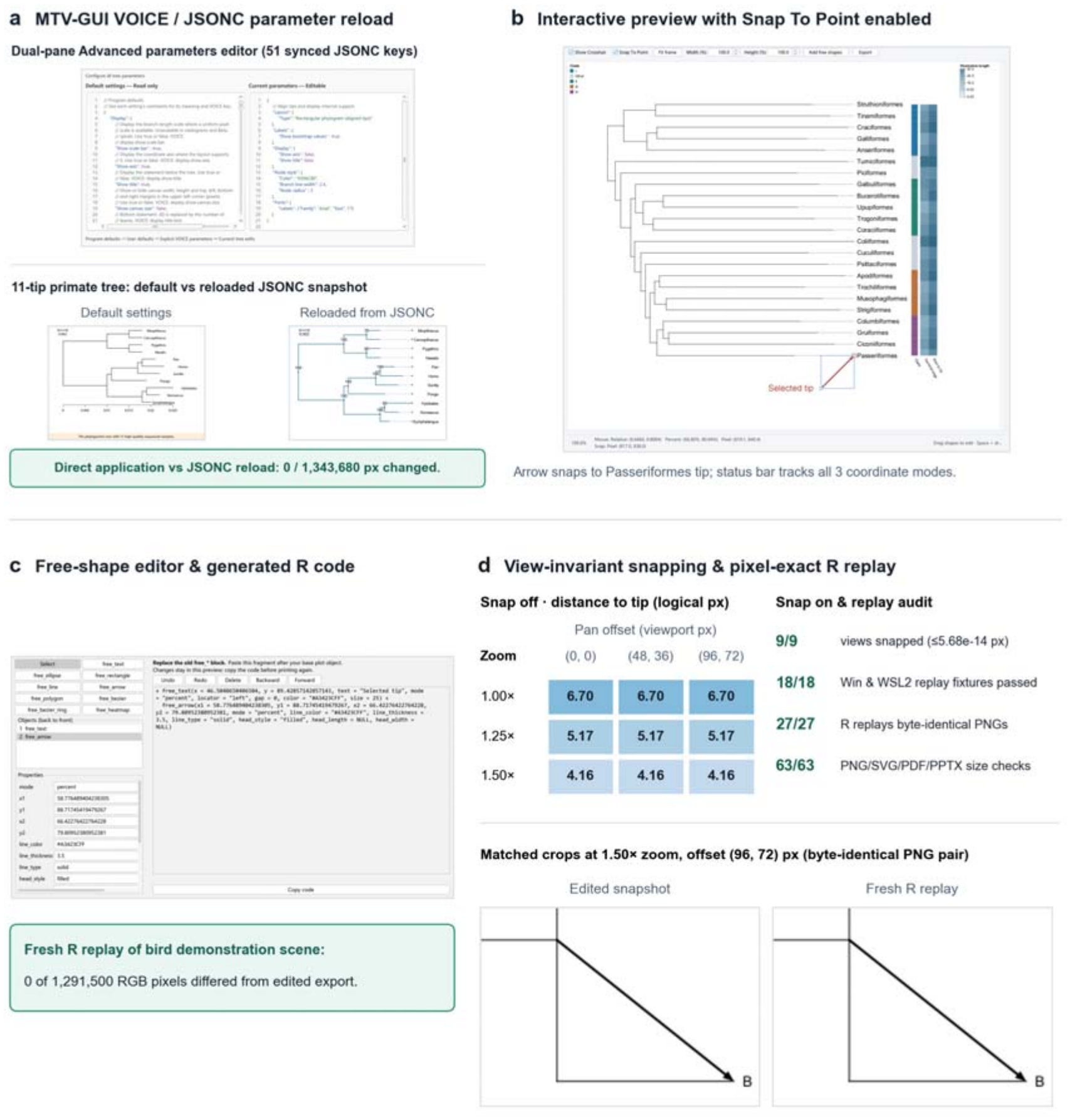
Desktop JSONC parameter reload, interactive graphical editing, and pixel-exact R code recovery. **a** Upstream MTV-GUI configuration reproducibility: dual-pane Advanced parameters JSONC editor (top, 51 synced keys) and 11-tip primate tree comparing default settings against reloaded JSONC (bottom; 0 of 1,343,680 pixels differed from direct application). **b** MTV-yytree preview on a three-track 23-tip bird-order tree with Snap To Point locking a red arrow onto the aligned Passeriformes tip; the status bar displays relative, percent, and pixel coordinates. **c** Free-shape editor listing all nine free_* primitives, active layer stack, live R code (+ free_text(…) + free_arrow(…)), and Copy code (fresh R replay matched all 1,291,500 RGB pixels). **d** View-invariance matrix (3 zooms × 3 pan offsets): snap-off distances (left), snap-on and replay audit summary (9/9 views ≤ 5.68 × 10^−14^ px; 18/18 Windows & WSL2 replay fixtures; 27/27 byte-identical R replays; 63/63 export dimension checks; right), and matched crops at 1.50× zoom and (96, 72) px offset (bottom). *Alt text:* Four-panel figure showing the MTV-GUI JSONC editor and primate-tree reload comparison, the yytree preview with snapped arrow, live R code generator, and 3-by-3 zoom-and-pan replay matrix with matched crops.

Replay fidelity was verified across 18 archived fixtures spanning all nine free_* primitives, three coordinate modes, node snapping, Z-order changes, empty-layer clearing, multi-line free_text, and heatmap edge cases. All 18/18 fixtures passed clean-session execution, numerical tolerance checks (10^−12^ geometry; 10^−9^ snapped coordinates), and within-platform offscreen pixel equivalence with zero-pixel difference (Fig. 2d). On a three-track 23-tip bird-order tree, adding a text callout and snapping an arrow to the aligned Passeriformes tip, copying the generated free_text() and free_arrow() calls, and re-running them in a fresh R session reproduced all 1,291,500 RGB pixels identically (Fig. 2b,c; Supp. Figs. S5–S8). Across a 3 × 3 view-invariance matrix crossing zoom (1.00×, 1.25×, 1.50×) and pan offset ((0, 0), (48, 36), (96, 72) px) on a 1,000 × 800 logical canvas, snapping locked both arrow endpoints onto target nodes in 9/9 views (maximum error 5.68 × 10^−14^ logical px), whereas disabling snapping left endpoints 4.16–6.70 logical px off target (Fig. 2d). Replaying generated fragments across all three coordinate modes (including saveRDS/readRDS round trips) produced identical PNGs and passed 63/63 native dimension checks across PNG, SVG, PDF, and PPTX.

### The rich annotation operations with ggplot-style grammar provided by the MTV-yytree

MTV-yytree adopts a ggplot-style additive grammar, allowing users to build complex phylogenetic figures by combining annotation layers and free-form graphical elements (Fig. 3). Starting from a base tree object (yytree(tree) + layout(…)), users can add leaf-label highlights (leaf_label_render), custom node markers (leaf_render, inner_node_render), clade highlighting (inner2leaf_highlight), multi-shape ancestral node annotations (inner_node_annotation), categorical annotations (leaf_annotation_rect), customizable spacing between annotation tracks (leaf_annotation_gap), continuous heatmaps (leaf_annotation_heatmap), and automatically arranged legends. Annotations are matched to their corresponding tips or internal nodes independently of the input data order (demonstrated on a nine-species eukaryote tree in Fig. 3a).

**Figure 3.**
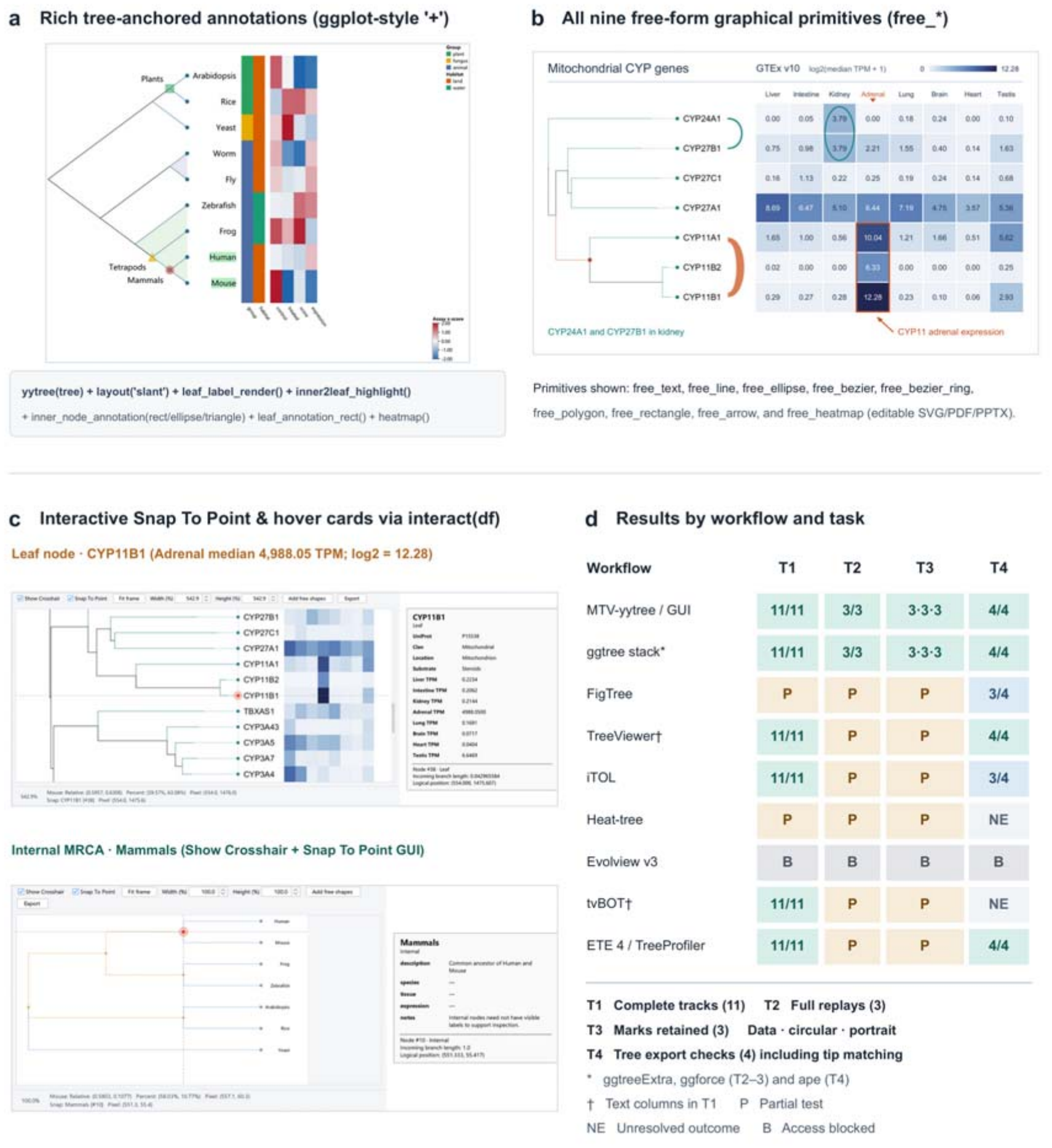
Rich ggplot-style, free-form, and interactive annotations across the MTV duology. **a** Rich tree-anchored multitrack showcase built with ggplot-style + grammar on a nine-species eukaryote tree in slant layout, combining leaf-label highlights (leaf_label_render on Human/Mouse), custom node markers (leaf_render, inner_node_render), translucent clade shading (inner2leaf_highlight), three MRCA badge shapes (rect Plants, triangle Tetrapods, ellipse Mammals), two categorical tracks (leaf_annotation_rect), a track spacer (leaf_annotation_gap), a four-column diverging z-score heatmap (leaf_annotation_heatmap), and corner legends. **b** All nine free_* primitives combined on the mitochondrial CYP subtree, linking CYP24A1/CYP27B1 to kidney expression (3.79) and the CYP11 clade to adrenal expression (6.33–12.28) inside a 7 × 8 free_heatmap. **c** Interactive Show Crosshair, Snap To Point, and interact(df) hover metadata cards: leaf node CYP11B1 on CYP57 (adrenal 4,988.05 TPM; log_2_ = 12.28; top; CYP46A1 in Supp. Fig. S11) and internal MRCA node Mammals (node #10) in the full Swing preview showing separate pointer and snapped pixel readouts (bottom). **d** Results by workflow. T1 counts tracks matched at all 57 tips (†, text columns). T2 counts full replays. T3 counts marks retained after a data update, circular layout and portrait resize. T4 counts checks on one export. All four 4/4 workflows exported 20.8. The ggtree workflow (*) used ggtreeExtra, ggforce for T2–T3 and ape for T4. P denotes partial evidence, NE an unresolved outcome and B blocked access (Supplementary Tables S1–S4). *Alt text:* A nine-species tree with aligned tracks, nine drawing primitives on a CYP subtree, hover cards for CYP11B1 and Mammals, and a nine-row task matrix. MTV and the ggtree combination retained all marks after each revision. Four workflows exported the exact target length and passed all four transfer checks.

Nine free-form primitives (free_text, free_line, free_ellipse, free_rectangle, free_polygon, free_arrow, free_bezier, free_bezier_ring, and free_heatmap) compose through the same + syntax and interactive editor, avoiding external vector-editor post-processing. On the seven-member human mitochondrial CYP subtree (Fig. 3b; Supp. Fig. S9), a Bézier curve and ellipse connect CYP24A1 and CYP27B1 to their shared kidney expression, while a Bézier ribbon, triangle indicator, rectangle, and arrow highlight adrenal enrichment across the three CYP11 members within an embedded 7 × 8 free_heatmap.

For interactive exploration, interact(df) binds arbitrary R metadata frames to tips and internal nodes for zero-redraw HTML hover cards with Show Crosshair and “Snap To Point” locking (Fig. 3c; Supp. Figs. S10–S11). Hovering over leaf CYP11B1 links its adrenal heatmap cell to the raw GTEx median (4,988.05 TPM), UniProt accession (P15538), mitochondrial localization, and steroid class (Fig. 3c, top; CYP46A1 [Q9Y6A2] brain cortex 32.06 TPM in Supp. Fig. S11), while hovering near the unlabeled internal Mammals MRCA snaps the crosshair onto node #10 and displays separate pointer and snapped coordinates alongside its internal-node card (Fig. 3c, bottom). And in MTV-GUI, desktop annotations complement this with sideward, in-situ, and node-to-leaf clade callouts, name-search highlighting, and batch styling across multi-selected clades.

Six workflows matched all 11 tracks on the 57-tip CYP tree (Fig. 3d). Four used colour and two used aligned text. MTV and an R workflow combining ggtree, ggtreeExtra and ggforce reproduced the marked scene in three fresh sessions and retained all three marks after each revision. The result depended on how the R plot was specified. Using a plot tag and replacing the ggplot2 curve with a Bézier layer increased circular retention from one to three marks (Supplementary Table S4). MTV, TreeViewer, ETE 4 and the R workflow with ape exported the target branch length of 20.8 and matched all 22 remaining tips to metadata. FigTree selection and iTOL pruning exports retained 21.8.

### Creative mode in MTV-GUI and diverse layout choices for different types of trees across MTV duology

Before downstream multitrack annotation, researchers often build teaching trees, revise hypothesized topologies, or digitize published phylogenies. **Creative mode** in MTV-GUI provides an interactive builder on rectangular phylograms for direct structural and branch-length curation (Fig. 4a; Supp. Fig. S12). Via right-click node menus and keyboard-assisted dragging, users can add children or siblings, insert a parent branch while conserve root-to-tip distances, rename or reorder clades, delete clades with automatic branch-length accumulation across collapsed single-child parents, and horizontally drag multiple selected branches simultaneously. The “Set branch length” command also accepts a numeric value for the incoming edge of a non-root node and leaves its child branches unchanged.

**Figure 4.**
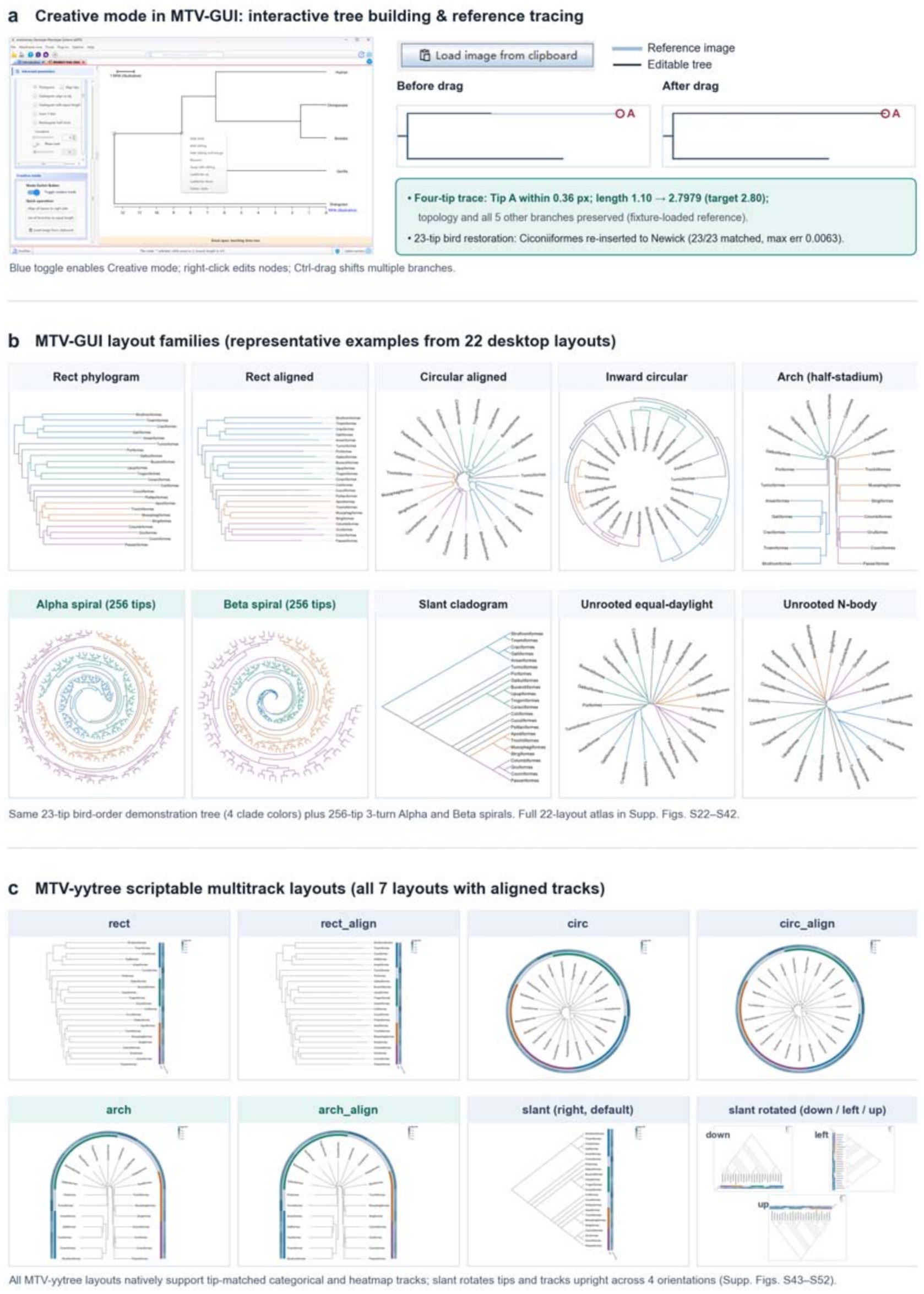
Creative mode in MTV-GUI and comprehensive 29-layout gallery across MTV-GUI and MTV-yytree. **a** Creative mode in MTV-GUI. Left: active desktop workbench with Creative mode enabled (blue switch) and node context menu (Add child, Add sibling, Add sibling and merge, Delete clade). Right: Load image from clipboard control, four-tip rectangular phylogram before and after one horizontal drag over a fixture-loaded reference image (Tip A within 0.36 canvas px; length 1.10 → 2.7979 vs target 2.80, topology and five other branches preserved), and summary of 23-tip bird-order restoration (Ciconiiformes re-inserted to Newick, 23/23 tips matched, max error 0.0063, unrounded 0.006329). **b** Ten representative desktop layouts across MTV-GUI’s five families (22 total layouts; full atlas in Supp. Figs. S22–S42) on the 23-tip bird-order demonstration tree (four clade colors) plus paired 256-tip three-turn Alpha and Beta spirals (full paired plate in Supp. Fig. S34). **c** All seven scriptable multitrack layouts in MTV-yytree (rect, rect_align, circ, circ_align, arch, arch_align, and four-way upright-rotated slant; full-size panels in Supp. Figs. S43–S52). *Alt text:* Three-panel figure showing MTV-GUI Creative mode editing and reference tracing on top, ten representative MTV-GUI desktop layouts including paired 256-tip Alpha and Beta spirals in the middle, and all seven multitrack MTV-yytree layouts including four-way slant on the bottom.

Creative mode further supports *Load image from clipboard*, placing a reference phylogeny behind the editable canvas for interactive tracing and standard Newick export (Fig. 4a). In a controlled four-tip tracing test, a single horizontal drag positioned tip A within 0.36 canvas px of the reference endpoint, updating its exported Newick branch length from 1.10 to 2.7979 (target 2.80) while preserving topology and all five remaining branches (Fig. 4a; Supp. Fig. S13). In a separate 23-tip bird-order clade-restoration test, re-inserting Ciconiiformes sister to Gruiformes and exporting Newick matched all 23/23 tips to downstream MTV-yytree tracks with a maximum branch-length error of 0.006329 (rounded to 0.0063 in Fig. 4a; Supp. Figs. S14–S15).

Across both modules, MTV provides **29 layouts** built on the shared layout kernel—**22 desktop layouts in MTV-GUI** across five families (accessible via a unified side panel preserving scale and aspect-ratio controls; Fig. 4b; Supp. Figs. S16–S21) and **7 multitrack scriptable layouts in MTV-yytree** (Fig. 4c):

1. **MTV-GUI Rectangular (6, including arch) and Circular (5)**: five standard rectangular views—left-to-right phylogram, tip-aligned phylogram, aligned and equal-length cladograms, and internal-nodes-on-Y-axis view (Supp. Figs. S22–S26)—followed by circular views (outward phylograms/cladograms, a 64-tip circular example, and an inward circular cladogram at 63% inner radius; Supp. Figs. S27–S32) and the desktop half-stadium arch (rect_half_circle; Supp. Fig. S33).
2. **MTV-GUI Spiral (4) and Slant (1)**: Alpha and Beta Archimedean spirals supporting multi-turn trees (e.g., 256 tips across three turns [1,080°] displayed side-by-side in Alpha and Beta modes in Fig. 4b; Beta screen distances vary with angle and do not represent a uniform Euclidean scale; Supp. Figs. S34–S35), plus a diagonal slant cladogram (Supp. Fig. S36).
3. **MTV-GUI Unrooted (6; Supp. Figs. S37–S42)**: phylogram and cladogram variants of equal-angle, equal-daylight, and N-body force-directed layouts for unrooted trees and crowded polytomies.
4. **MTV-yytree Multitrack (7; Fig. 4c; Supp. Figs. S43–S52)**: rect, rect_align, circ, circ_align, arch, arch_align, and four-orientation slant (right, down, left, up), which rotates branches, labels, aligned tracks, and headers in 90° steps while automatically keeping text upright.

### A novel arch layout combines the advantages of circular and rectangular layout

To combine horizontal flank readability with compact curved packing, we implemented a **half-stadium arch layout** across MTV-GUI and MTV-yytree (Fig. 5a; full piecewise equations in Materials and Methods). Such layout initially displayed on the book(Hartl and Clark 2007). Tips are positioned uniformly along an open contour formed by two vertical straight flanks joined by an upper semicircular crown, while cumulative branch lengths map linearly to radial offset from a central vertical spine. Branches on the left and right flanks run horizontally outward with uniform parallel spacing and horizontal tip labels, whereas crown branches radiate along outward normals to fold long trees back without a bottom circular discontinuity. In arch_align, dashed guides extend shorter branches to a common exterior contour so multitrack annotations wrap smoothly across the flank-to-crown shoulder (e.g., TBXAS1–CYP11B1 in CYP57; Fig. 5a, right; Supp. Figs. S53–S55).

**Figure 5.**
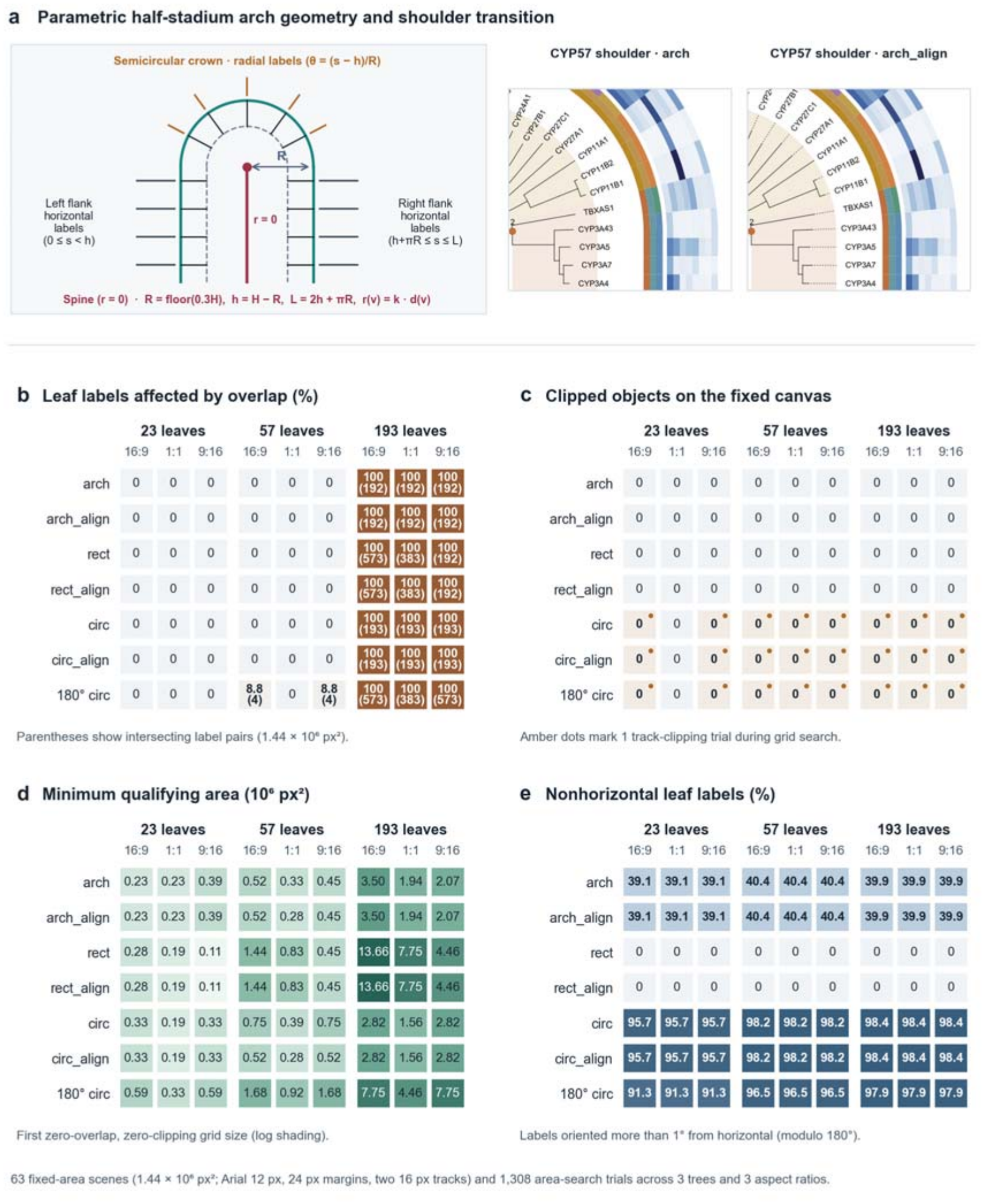
Parametric geometry and quantitative evaluation of the novel arch layout. **a** Half-stadium arch parameterization mapping branch length d(v) to radial offset r(v) = k · d(v) [0, R] along an open contour s [0, L] (R = 0.3H, h = H - R, L = 2h + π R) with horizontal flank labels, radial crown labels, and central spine (r = 0) (left), beside CYP57 shoulder transitions comparing arch and arch_align (right). **b–e** Benchmark crossing seven layouts, three trees (23, 57, and 193 tips), and three aspect ratios (16:9, 1:1, 9:16; fixed area 1.44 × 10^6^ px^2^ for **b,c,e**): **b** leaf labels with overlap >0.25 px² (pair counts in parentheses); **c** fixed-canvas clipped objects (all zero; amber dots mark 24 grid-search track-clipping trials); **d** minimum conflict- and clipping-free canvas area (10^6^ px^2^, log shading, 1,308 trials); **e** percentage of labels tilted >1° from horizontal (∼39–40% in arch vs 0% in rectangles and 96–98% in full circles). *Alt text:* Five-panel figure showing the half-stadium arch geometric schematic and CYP57 shoulder zooms above four heatmap matrices comparing label overlap, clipping, minimum qualifying area, and nonhorizontal label percentage.

We benchmarked arch and arch_align against rect, rect_align, full 360° circ/circ_align, and a 180° open circular fan (fan180) across three real trees—bird orders (23 tips), human CYP57 (57 tips), and HIV-1 group M (193 tips)—and three equal-area canvases (16:9, 1:1, and 9:16; 1.44 × 10^6^ px^2^ each) under identical font, margin, and track settings (Fig. 5b–e). At fixed area, 40/63 scenes had zero conflicts, 23 had label–label overlaps, and zero had boundary clipping or label–track/branch collisions (>0.25 px^2^). All 23-tip scenes passed cleanly. At 57 tips, all arch, rectangular, and circular layouts passed, whereas fan180 collided on wide and tall canvases (8.8% of labels, 4 pairs each). At 193 tips on a square canvas, arch and arch_align incurred 192 colliding label pairs—matching full circular (193 pairs) and halving collisions relative to rectangular and fan180 (383 pairs each; Fig. 5b). Meanwhile, only **39.1–40.4%** of arch tip labels tilted >1° from horizontal, keeping ∼60% strictly horizontal versus 95.7–98.4% tilted in full circles and 91.3–97.9% in fan180 (Fig. 5e).

Discrete canvas-area grid searches across 1,308 trials determined the minimum conflict- and clipping-free area for each of the 63 combinations (Fig. 5c,d). Small-canvas track clipping occurred exclusively in circular and open-fan layouts (24 trials; 0 in arch or rectangular layouts). Optimal geometry depended on both tree scale and aspect ratio (Fig. 5d). Thus, the arch layout pairs ∼60% horizontal flank labels with circular-grade packing on medium trees and superior space efficiency on portrait-constrained large trees; human reading speed and accuracy remain to be tested in user studies.

### Application of the MTV duology to human cytochrome P450 protein evolution and bulk-RNA-seq

We demonstrated the end-to-end MTV workflow on the 57 functional human cytochrome P450 (CYP) proteins (CYP57). Reviewed UniProtKB sequences were aligned with FAMSA (823 columns), built into a CYP51A1-rooted Poisson-distance BioNJ display tree, and linked by HGNC symbol to three categorical tracks (clan, subcellular localization, and substrate class) plus eight GTEx v10 gene-level tissue median expression tracks (log_2_(TPM + 1), shared 0–12.2845 scale; Fig. 6a–c).

**Figure 6.**
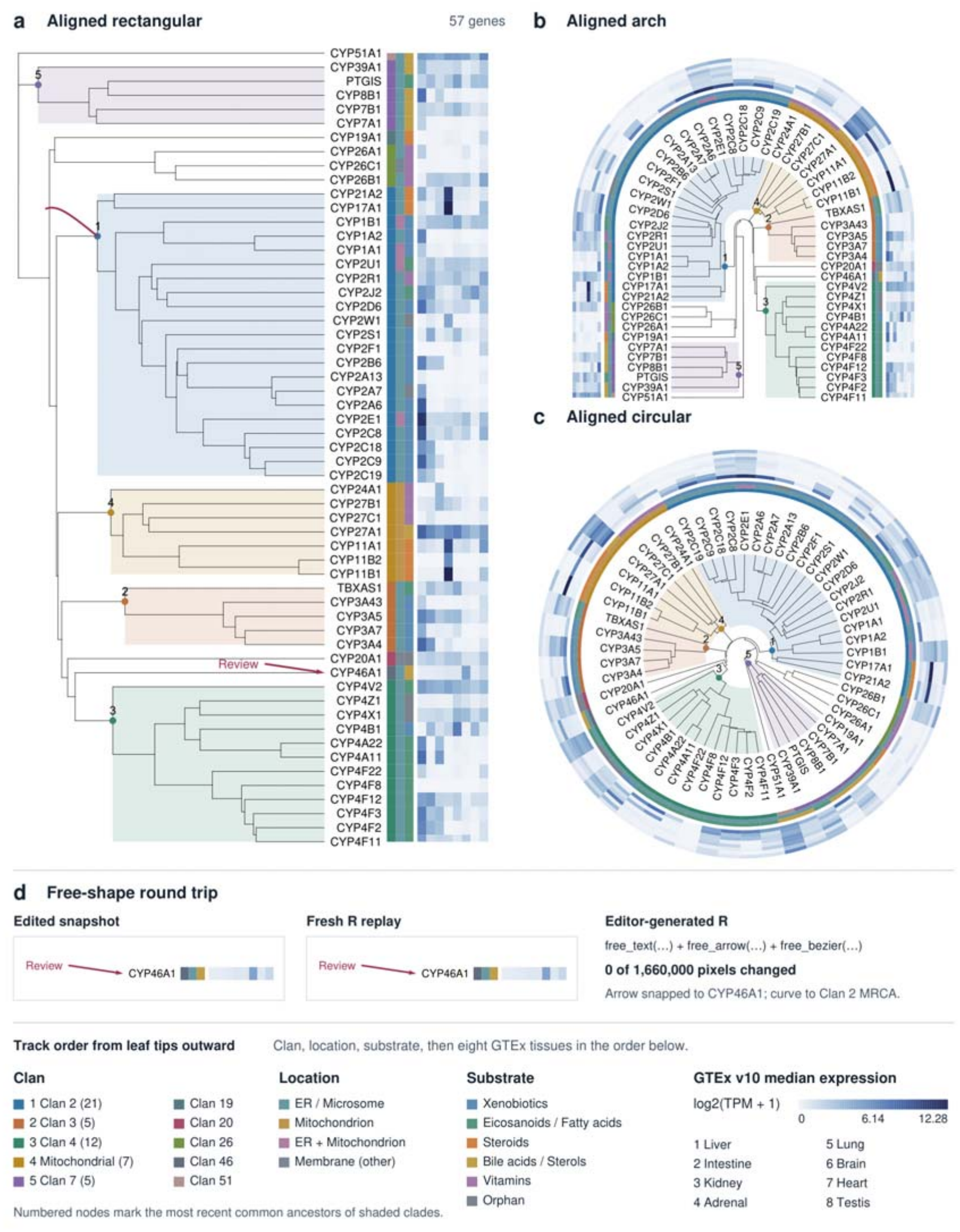
Integrative evolutionary, multitrack expression, and graphical round-trip analysis of the human CYP57 superfamily a–c. CYP51A1-rooted BioNJ display phylogeny of 57 human functional CYP proteins in rect_align (**a**), arch_align (**b**), and circ_align (**c**) layouts within MTV-yytree, displaying three categorical tracks (clan, subcellular localization, substrate) and eight GTEx v10 tissue expression tracks (log_2_(TPM + 1), 0–12.2845; 57 tips, 171 categorical cells, 456 expression cells) with the five largest monophyletic clades (≥ 5 members) shaded and marked by numbered MRCAs (1–5). **d** Interactive round-trip verification on **a**: an arrow snapped to CYP46A1, a Bézier curve snapped to Clan 2 MRCA, and a Review label serialized into R calls reproduced all 1,660,000 RGB pixels (1,000 × 1,660 px) identically in a fresh R session. *Alt text:* Four-panel case-study figure displaying the 57-protein human CYP phylogeny with 11 aligned tracks in rectangular, arch, and circular layouts alongside identical edited and R-replayed crops around CYP46A1 and bottom legends.

From one R specification, MTV-yytree rendered rect_align (Fig. 6a), arch_align (Fig. 6b), and circ_align (Fig. 6c), preserving all 57 tips, 171 categorical cells, and 456 non-missing expression values (Supp. Figs. S56–S57). Across all 10 CYP clans (six multigene, 53 proteins; four single-member), all six multigene clans formed strict monophyletic clades, with the five largest ( ≥ 5 members) shaded at MRCA nodes 1–5. These multitrack views highlight established specialization—not new evolutionary inference: liver and small-intestine enrichment in xenobiotic Clans 2 and 3; a mitochondrial split between adrenal steroidogenesis (CYP11B1 at 4,988.05 TPM, CYP11A1, CYP11B2) and renal vitamin D metabolism (CYP24A1, CYP27B1); and selective brain-cortex enrichment for CYP46A1 (32.06 TPM).In the rectangular preview, we interactively added a Review label, an arrow to CYP46A1, and a Bézier curve to the Clan 2 MRCA (node 1). Re-running the generated free_text(), free_arrow(), and free_bezier() calls in a fresh R session reproduced all 1,660,000 RGB pixels (1,000 × 1,660 px) with zero discrepancy (Fig. 6d).

We next applied MTV-yytree to a self-transcriptome bulk RNA-seq dataset comprising three 0 h and three 6 h samples. After CPM normalization and filtering for mean CPM ≥ 1, 15,285 genes were retained. Genes were ranked by the coefficient of variation (CV) of log2(CPM + 1) across the six samples, and the top 2,000 genes were clustered using pairwise Spearman correlations. MTV-yytree rendered the 2,000-leaf heatmap of row-wise z-scored in all 10 layout exports—rect, rect_align, circ, circ_align, arch, arch_align, and slant-oriented right, down, left, or up—with leaf labels hidden. Each layout was exported as PNG and PDF from the same R specification (Supp. Figs. S58–S67; Supplementary File 2), showing that MTV-yytree can directly display clustering trees with thousands of leaves across alternative layouts.

## Discussion

### Canvas-anchored versus node-anchored semantics in script–GUI workflows

Translating direct mouse edits into executable R calls bridges graphical refinement and computational reproducibility, enabling pixel-exact recovery under fixed geometry (Figs. 2 and 6). However, interactive graphical refinement introduces a fundamental distinction between canvas coordinates and node identity. Canvas-anchored annotations remain stable during viewport navigation but may become misaligned when tree geometry changes, whereas node-anchored annotations automatically follow their associated nodes. Accordingly, data tracks and clade highlights should remain identifier-anchored, panel labels should be canvas-anchored, and interactively snapped callouts should be finalized after layout selection. Future releases could integrate semantic node anchors with canvas offsets.

### Geometric trade-offs and layout selection guidelines

The half-stadium arch demonstrates that simple piecewise-continuous geometry can ease the classic readability–compactness trade-off without introducing circular discontinuities (Fig. 5). Importantly, our 63-scene evaluation shows that optimal layout choice is conditional on both tree size and target page proportion: small trees favor tall rectangles, medium gene families allow arch_align to match circular compactness on square frames while retaining ∼60% horizontal labels, and large trees exhibit an aspect-ratio crossover favoring full circles on 1:1 canvases but the arch on 9:16 portrait columns. Authors should therefore benchmark candidate projections at the actual journal column ratio rather than defaulting to one geometry. Because our evaluation relied on three real trees whose topology, branch lengths, and label lengths co-varied—and measured geometric bounds rather than human perception—controlled factorial sweeps over synthetic tree balance/label length and timed reader comprehension trials are needed to quantify perceptual gains directly.

### Technical boundaries, future directions and integrated into the existing visualization ecosystem

Several limitations remain. The MTV duology exchanges trees through Newick without a unified project format or automatic style translation. Code generation is currently limited to nine free_* primitives and requires manual integration into R scripts. Native support for NEXUS and BEAST annotations, interactive topology manipulation, and Creative mode undo/redo remains unavailable. Creative mode is restricted to rectangular phylograms, and direct branch-length modifications should be distinguished from inferred evolutionary branch lengths. Additionally, circular and arch layouts lack outer track titles, and free-form annotations occupy a fixed graphical layer. Future development will focus on interoperability, editing flexibility, cross-hardware performance evaluation, and perceptual validation of the arch layout.

MTV complements rather than replaces existing phylogenetic visualization frameworks. ggtree and ggtreeExtra provide extensive integration with Bioconductor and the ggplot2 ecosystem(Yu, et al. 2018; Xu, et al. 2021; Xu, et al. 2022). Web platforms facilitate browser-based visualization and sharing, while ETE 4 and TreeProfiler support large-scale tree exploration and summarization. Desktop and hybrid tools such as FigTree, TreeViewer, and Heat-tree offer complementary capabilities. MTV distinguishes itself by combining an offline desktop workbench with 22 layouts and a Java-backed R package that translates interactive graphical edits into reproducible R code and supports editable vector graphics.

## Materials and Methods

### Architecture, dual-module workflow, and runtime communication

MTV comprises MTV-GUI (an eGPS2 desktop workbench plugin) and MTV-yytree (R package yytree paired with a standalone Java 25 runtime). MTV-GUI reads Newick (formats 0–9), tabular ITP trees, and node-style TSV files, managing 57 canonical VOICE parameters (51 synchronized with JSONC snapshots via TreeSettingsDialog) and exporting standard Newick files downstream.

MTV-yytree represents plots as plain R lists (schema_version, tree parsed from Newick, ape::phylo, or hclust, logical canvas dimensions, and ordered layers) free of Java references so saveRDS()/readRDS() work cleanly across sessions. R communicates with a resident Java 25 child process (YyTreeProcess) via processx stdin/stdout JSON-lines IPC, supporting process reuse, explicit shutdown (quit_yytree()), automatic crash recovery, and exit cleanup. R uses ape for Newick parsing and grDevices for color interpolation, while layout, YyTreePreview, and vector exports (PdfExport, SvgExport via Apache Batik 1.20, and PptxExport) execute in Java 25. ViewCache renders overview and device-DPI viewport bitmaps asynchronously on SwingWorker threads, compositing hover cards, crosshairs, snapping guides, and free-shape drags atop the cached layer without base-scene redraws.

### Interactive editing, snapping, and R code replay validation

In YyTreePreview, viewport coordinates transform to logical canvas coordinates before editing any of the nine free_* primitives (free_text, free_ellipse, free_rectangle, free_line, free_arrow, free_polygon, free_bezier, free_bezier_ring, free_heatmap). With “Snap To Point” active, FreeShapeEditor snaps anchors, endpoints, and control points to tree nodes or aligned tips within 12 viewport pixels. Active shapes serialize in drawing order as R calls in relative, percent, or pixel mode, with Forward/Backward reordering among free layers and a 100-step undo/redo stack; users copy generated fragments manually via Copy code. The optional start_anchor and end_anchor arguments of free_line, free_arrow and free_bezier store one tip label or two labels that identify a common ancestor. The renderer resolves these names after computing the layout. Moving a whole object detaches both endpoints. Earlier scripts without selectors retain their original coordinate behaviour.

Eighteen archived replay fixtures per platform tested all nine primitives, three coordinate modes, snapping, Z-order changes, empty-list clearing (“# No free shapes”), multi-line free_text (normalizing \r\n/\r to \n and rejecting ISO control characters), and missing-source heatmap rejection. Acceptance required: (1) clean-session R execution; (2) reconstructed layer equivalence within 10^−12^ (geometry) and 10^−9^ (snapped coordinates); and (3) within-platform offscreen PNG equivalence (mean absolute normalized RGB difference ≤ 10^−4^, max 8-bit channel difference ≤ 2; all 18/18 achieved zero-pixel difference). Structural and text checks validated PDF, SVG, and PPTX outputs (multi-line PDF raster discrepancies 0.00377 on Windows and 0.00610 on WSL2 vs 0.03 threshold).

For view-invariance validation, a four-tip rectangular tree on a 1,000 × 800 logical canvas was rendered in an 860 × 620 offscreen viewport across 3 zooms (1.00×, 1.25×, 1.50×) × 3 pan offsets ((0, 0), (48, 36), (96, 72) px), contrasting snapped versus unsnapped arrow endpoints; 27 fresh-session replays across all three coordinate modes (including saveRDS/readRDS) and 63 native dimension checks across PNG, SVG, PDF, and PPTX were audited. Desktop JSONC reload was tested on an 11-tip primate tree (1,360 × 988 px; 1,343,680 pixels) comparing direct application against reloaded JSONC.

### Creative mode, layout families, and arch layout parameterization

Creative mode (CreativeModeTaskPanel and TreeListener) operates on existing rectangular phylograms (RECT_PHYLO_LEFT, RECT_PHYLO_ALIGN2TIP), implementing right-click node addition, merging, renaming, reordering, and clade deletion alongside GroupDragSession multi-branch dragging and clipboard reference-image overlay (PhylogeneticTreePanel). Tracing validation loaded a synthetic reference image behind a four-tip phylogram, dispatched one horizontal drag to TreeListener, measured residual canvas distance, and checked the exported Newick in ape. The numeric dialog accepts finite nonnegative lengths and writes the stored edge value before recalculating the layout. We checked the exported length independently of display scaling.

MTV-GUI exposes 22 layouts across rectangular (6), circular (5, including inward circular), Alpha/Beta Archimedean spiral (4), slant (1), and unrooted equal-angle, equal-daylight, and N-body (6) projections; MTV-yytree exposes 7 multitrack layouts (rect, rect_align, circ, circ_align, arch, arch_align, and four-way slant). Layout galleries used the classic 23-tip DNA-hybridization bird.orders benchmark topology (Sibley and Ahlquist 1990; ape 5.8-1; used strictly as a standard software test tree rather than a modern avian phylogeny, with terminal multipliers of 0.82–1.16 applied solely in visual tip-alignment demos while original branch lengths were retained in spirals, geometric benchmarks, and restoration tests) plus a 256-tip synthetic four-clade tree for the three-turn Alpha spiral.

In the half-stadium arch layout (RectHalfCircleLayout and YyTreeBridge), given available width W and height H_0_, effective height is H = min(H_0_, □ W / 0.6 □), crown radius R = □ 0.3 H □, flank height h = H - R, and total outer contour length L = 2h + π R. With semicircle center (x_c_, y_top_ + R) and baseline y_bot_ = y_top_ + H, each node v maps cumulative display branch length d(v) to radial coordinate r(v) = k · d(v) □ [0, R] (k = R / d_max_ for d_max_ > 0, else 0). Leaves v_i_ (i □ {0, …, n-1}) sample uniformly at s(v_i_) = i · L / max(1, n-1), and internal nodes take the arithmetic mean s of immediate children, mapping piecewise continuously as:

**•** Left flank (0 ≤ s < h): F(r, s) = (x_c_ - r, y_bot_ - s), horizontal outward labels;
**•** Semicircular crown (h ≤ s < h + π R, θ = (s - h) / R): F(r, s) = (x_c_ - r cosθ, y_top_ + R - r sinθ), outward-normal radial labels;
**•** Right flank (h + π R ≤ s ≤ L): F(r, s) = (x_c_ + r, y_bot_ - (L - s)), horizontal outward labels.

At d(v) = 0, r(v) = 0 collapses both flanks onto the central vertical spine x = x_c_, y □ [y_top_ + R, y_bot_] and the crown onto (x_c_, y_top_ + R). On all-zero-branch-length trees, arch retains nodes on the spine (outer = 0), while arch_align preserves zero true lengths on the spine and extends dashed guides outward to R.

### Geometric evaluation across trees and aspect ratios

Seven layouts (arch, arch_align, rect, rect_align, 360° circ, 360° circ_align, and 180° fan180) were evaluated across three fixed real trees (bird.orders, 23 tips; CYP57, 57 tips; hivtree.newick, 193 tips [Strimmer and Pybus 2001]) and three equal-area canvases (1,600 × 900, 1,200 × 1,200, and 900 × 1,600 px; 1.44 × 10^6^ px^2^) on Windows 11 (R 4.5.2, ape 5.8-1, JDK 25.0.4.1) using uniform 12 px Arial labels, 24 px margins, and two 16 px tracks. Pre-clipping bounding boxes quantified label–label, label–track/branch, and track intersections, boundary clipping (events > 0.25 px^2^), and nonhorizontal labels (> 1° modulo 180°). Minimum qualifying areas were located across discrete sizes (16s, 9s), (12s, 12s), and (9s, 16s) for s □ {16, 20, …, 384} (1,308 trials: 273 unable to fit reserves, 972 conflicting/clipped, 63 passing).

### Human cytochrome P450 phylogeny and multi-omic annotation

Querying reviewed human cytochrome P450 entries in UniProtKB/Swiss-Prot on 9 December 2026(UniProt Consortium 2025) returned 60 entries; excluding the three Swiss-Prot-listed pseudogene entries (CYP2D7, CYP4Z2P, and CYP2G1P; out of 58 known human CYP pseudogenes(Nelson, et al. 2004) yielded the 57 canonical functional CYP proteins. Sequences were aligned with FAMSA via pyFAMSA(Deorowicz, et al. 2016) 0.7.0 (823 columns; Deorowicz et al. 2016), converted to pairwise Poisson distances (-ln(1 - p), capped at p = 0.95), assembled with ape::bionj()(Gascuel 1997; Paradis and Schliep 2019), and display-rooted by convention at CYP51A1. Because deep inter-clan divergence exhibits substantial rate heterogeneity, this BioNJ tree serves purely as a rapid visualization scaffold after verifying strict monophyly across all six multigene clans (rather than for deep inter-clan phylogenetic inference; yytree equally accepts maximum-likelihood or Bayesian phylo trees from IQ-TREE, RAxML, or BEAST). Clan and substrate annotations followed curated classifications(Nelson, et al. 2004; Guengerich 2015); subcellular localizations came from UniProtKB; and gene-level median TPM values across eight non-diseased tissues were fetched from GTEx Portal(GTEx Project 2024) API v2 and transformed as log_2_(TPM + 1) (0–12.2845), achieving 100% 1:1 symbol matching with zero missing entries. For the CYP57 round-trip test (1,000 × 1,660 px rectangular canvas), offscreen Swing events snapped an arrow to CYP46A1 and a Bézier curve to the Clan 2 MRCA alongside Review text, verifying clean-session replay across all 1,660,000 RGB pixels.

### The application to the bulk RNA-seq clustering

Raw FASTQ reads were quality-checked with FastQC and aligned with STAR (two-pass mode), and raw counts were quantified using Subread. Full details and reproducible pipelines are provided in Supplementary File 2.

### Cross-tool comparison tasks and rendering performance benchmark

We tested nine workflows on fixed inputs (Supplementary Tables S1–S4). The main comparison includes named public packages and native modules. We report alternative routes separately. We optimized routes after inspecting initial results, including adding two features to MTV. T1 required all 57 assignments in each track to match. T2 compared each of three fresh sessions with its own reference rendering. T3 independently changed three expression values, selected a circular layout or resized the canvas from 1,600 × 1,400 to 1,400 × 1,600 pixels. We checked canvas-relative text and the arrow and curve endpoints within one logical pixel. MTV records a snapped endpoint as a tip name or a pair of descendant names and resolves the tip or most recent common ancestor after layout. T4 tested removal of Ciconiiformes from bird.orders, a change in Tinamiformes terminal length from 21.8 to 20.8, Newick readback and a 22-tip metadata join. We used numeric entry for MTV and assessed all exports at a tolerance of 10□ □. We retained the earlier drag and coordinate-only tests as controls. Reference-image restoration was evaluated separately.

Performance benchmarks ran on Windows 11 (Intel Core i5-1340P, 31.6 GiB RAM, R 4.5.2, OpenJDK 25.0.4.1) using fixed-seed random trees of 100, 1,000, and 5,000 tips with 20 heatmap columns and hover metadata (rect_align, 1,600 × 1,000 logical canvas, 1,000 × 700 offscreen viewport; one rehearsal plus five formal runs per size). Measurements recorded cold JVM startup, five resident IPC probes, first layout, cache preparation, and an interaction sequence of 4 zooms, 20 hovers, and 20 stable-cache paints per run (20 zooms, 100 hovers, 100 stable paints per size), logging base-layer redraw counts, stage-wise JVM heap, and process working-set peaks (∼40 ms sampling).

## Conclusion

Modern Tree View unites desktop interactivity (MTV-GUI) and declarative R scripting (MTV-yytree) over a shared Java Swing rendering kernel, closing the gap between manual figure refinement and reproducible phylogenetic analysis. Its two-tier viewport cache sustains millisecond-scale hover and zooms responsiveness while preserving plain, serializable R specifications, and live R code serialization recovers direct edits to nine free-form primitives with pixel-exact fidelity under fixed geometry. Paired with Creative mode tree curation, 29 combined layouts, and a quantitatively validated half-stadium arch layout, the MTV duology offers a transparent, flexible framework for publication-grade evolutionary and multi-omic visualization.

## Supporting information

Supplemental Vedios

## Data Availability

The 23-tip bird.orders and 193-tip hivtree.newick trees originate from ape(Sibley and Ahlquist 1990; Strimmer and Pybus 2001; Paradis and Schliep 2019) 5.8-1 and are redistributed in an isolated GPL v3 benchmark-tree directory with upstream attributions. Human CYP57 protein sequences were retrieved from UniProtKB/Swiss-Prot(UniProt Consortium 2025) on 9 December 2026 under CC BY 4.0 (UniProt Consortium 2025; release identifier unrecorded), and eight-tissue median TPM values were obtained on 9 December 2026 via GTEx Portal API v2 (gtex_v10; GTEx Project 2024; fixed v10 release prior to v11); we gratefully acknowledge the donors, investigators, and funding agencies of the Genotype-Tissue Expression (GTEx) Project and the curators of UniProtKB. All CYP57 sequences, alignments, trees, annotation matrices, rich-annotation and interactive GUI scene specifications, replay logs, geometric evaluation matrices, editor-generated R fragments, cross-tool placement errors, and performance records are compiled in the accompanying source-data package (MTV_source_data.zip). To evaluate its applicability to omics clustering, we tested the workflow on pilot experimental data (The bulk RNA-seq data); these data are available from the corresponding author upon reasonable request.

## Code Availability

Source code for MTV-GUI (eGPS Pathway Evolution Browser plugin) and MTV-yytree (R package yytree) is publicly available under Apache License 2.0 at https://github.com/yudalang3/egps-pathway.evol.browser (Yu 2026). The integrated eGPS2 desktop bundle is distributed under GNU AGPL v3 for Windows, Linux, and macOS at https://github.com/EvolGenLab/eGPS_2.0. Third-party comparison tools included R 4.5.2, Microsoft OpenJDK 25.0.4.1, ape 5.8-1, pyFAMSA 0.7.0, ggtree 4.0.1, ggtreeExtra 1.20.1, FigTree 1.4.4, TreeViewer 2.2.0, and Heat-tree 0.3.1. Analysis, benchmark, and figure-reproduction scripts will be permanently archived upon publication (xxx).

## Declaration of generative AI and AI-assisted technologies

This essay was inspired by recent visits to the Picasso museums in Malaga and Paris and was drafted in collaboration with Antigravity and Codex. After using this tool/service, the author reviewed and edited the content and takes full responsibility for the content of the publication.

## Author contributions

Dalang Yu: Conceptualization (lead), Methodology (lead), Software (lead), Formal analysis (lead), Investigation (lead), Resources (lead), Data curation (lead), Validation (lead), Visualization (lead), Project administration (lead), Funding acquisition (lead), Supervision (lead), Writing—original draft (lead), Writing—review & editing (lead).

Ming Zhao, Haipeng Li, Guangchuang Yu: Conceptualization (lead) and Writing—review & editing (lead)

Jiayun Xv, Tong Zhou and Xia Wu: Software (supporting), Formal analysis (supporting), Investigation (supporting), Data curation (supporting), Validation (supporting), Visualization (lead), Methodology (supporting), Resources (supporting), Writing—original draft (supporting), Writing—review & editing (supporting).

Fengwang Wang: Validation (supporting), Visualization (supporting), Writing—review & editing (supporting).

## Acknowledgments

We thank Professor Ya-Ping Zhang and Lin Li for valuable advice and encouragement.

