## Supplemental File 1 for "Modern Tree View: a script–GUI hybrid workflow with many alternative layouts for interactive phylogenetic and clustering tree visualization"

All 57 supplementary figures (Supp. Figs. S1–S57) are ordered strictly by first citation in the main manuscript and packaged self-contained within this directory.

**S1**	MTV-GUI workspace and default interface

**S2–S4**	Saving and reloading MTV-GUI display settings via VOICE / JSONC

**S5–S8**	Interactive free-shape editing, node snapping, and pixel-exact R replay

**S9–S11**	Nine free-form graphical primitives and hover metadata inspection

**S12–S15**	Creative mode editing, branch tracing, and Newick handoff

**S16–S42**	MTV-GUI controls and 22 desktop layouts (plus 64-tip and 256-tip examples)

**S43–S52**	Seven MTV-yytree multitrack layouts and four slant directions

**S53–S57**	Human CYP57 multitrack arch, shoulder transition, rectangular, and circular views

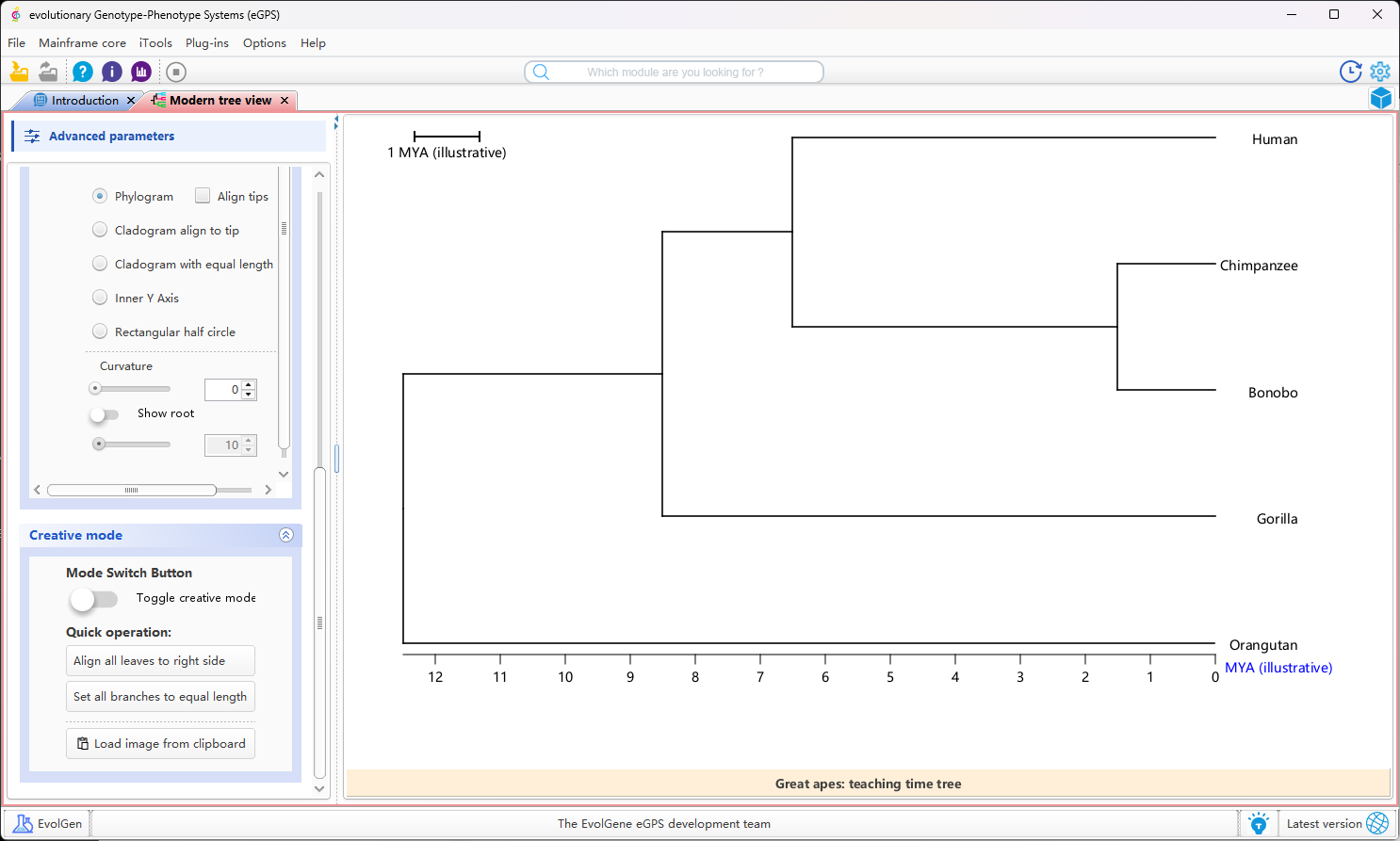

**Supp. Fig. S1. The MTV-GUI workspace.** The left panel shows controls for the rectangular phylogram and the Creative mode switch. Five great apes appear on the right; the time scale in millions of years (MYA) is illustrative.

### Saving and reloading tree display settings

Both views use the same 11-tip primate teaching tree read in Newick format 0, with internal numbers parsed as bootstrap support values.

| 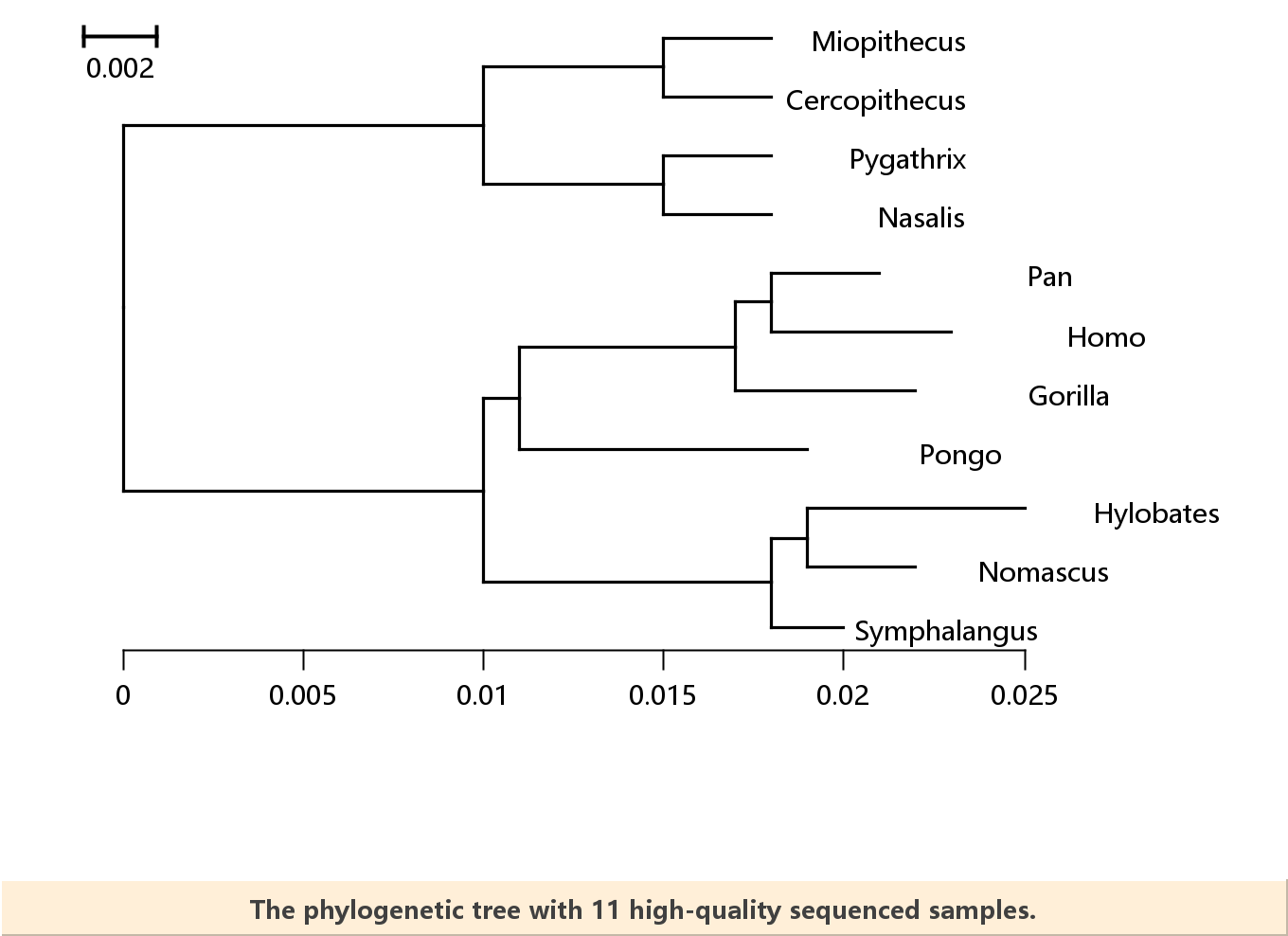 | 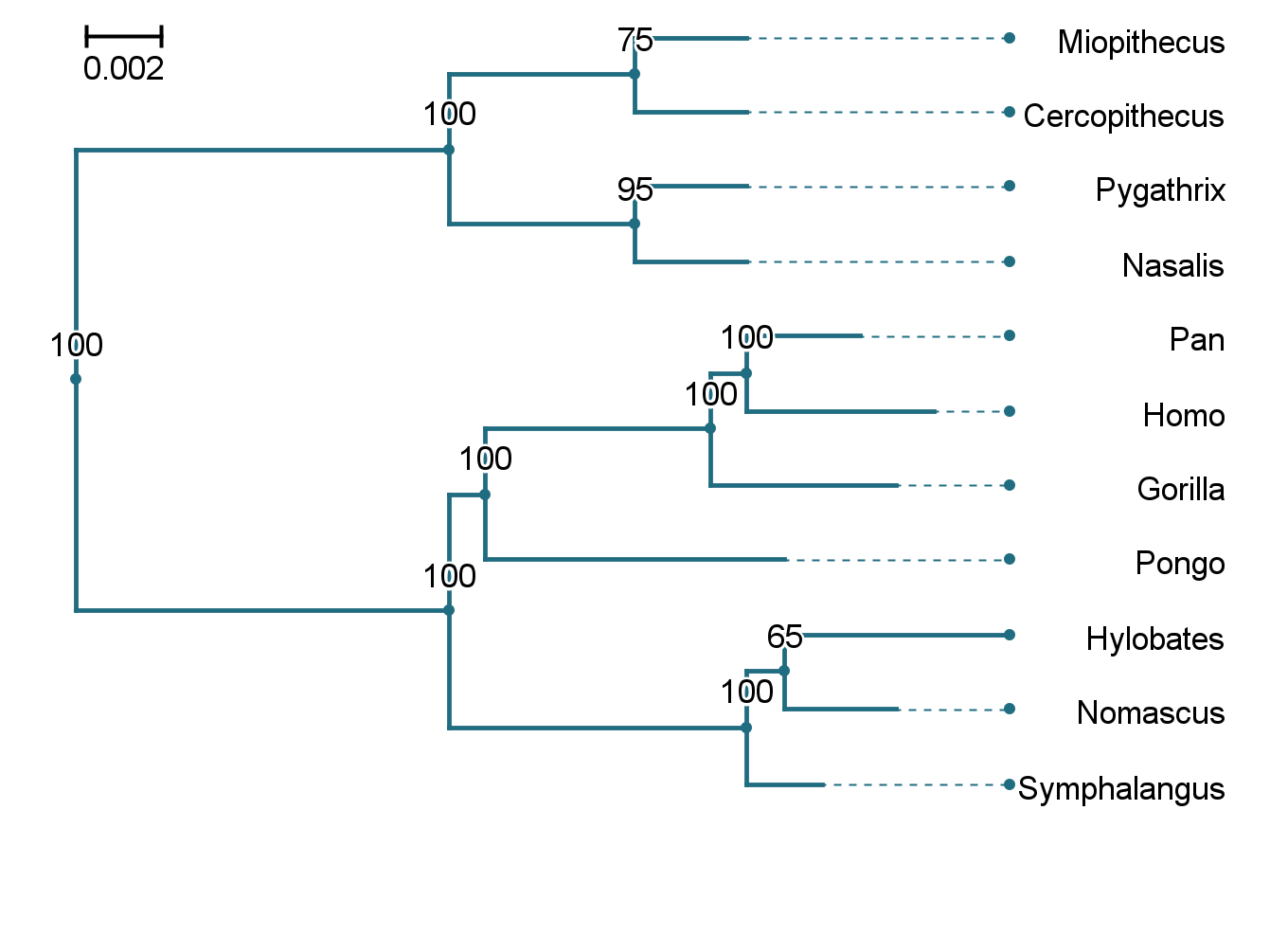 |
| --- | --- |
| **Supp. Fig. S2. Default display.** Default MTV-GUI settings render the tree in black with illustrative branch lengths and the default caption. | **Supp. Fig. S3. Restored display.** Reloading the saved JSONC configuration restores teal branches, node markers, bootstrap values, and dashed tip-alignment guides. |

### Editing saved settings in MTV-GUI

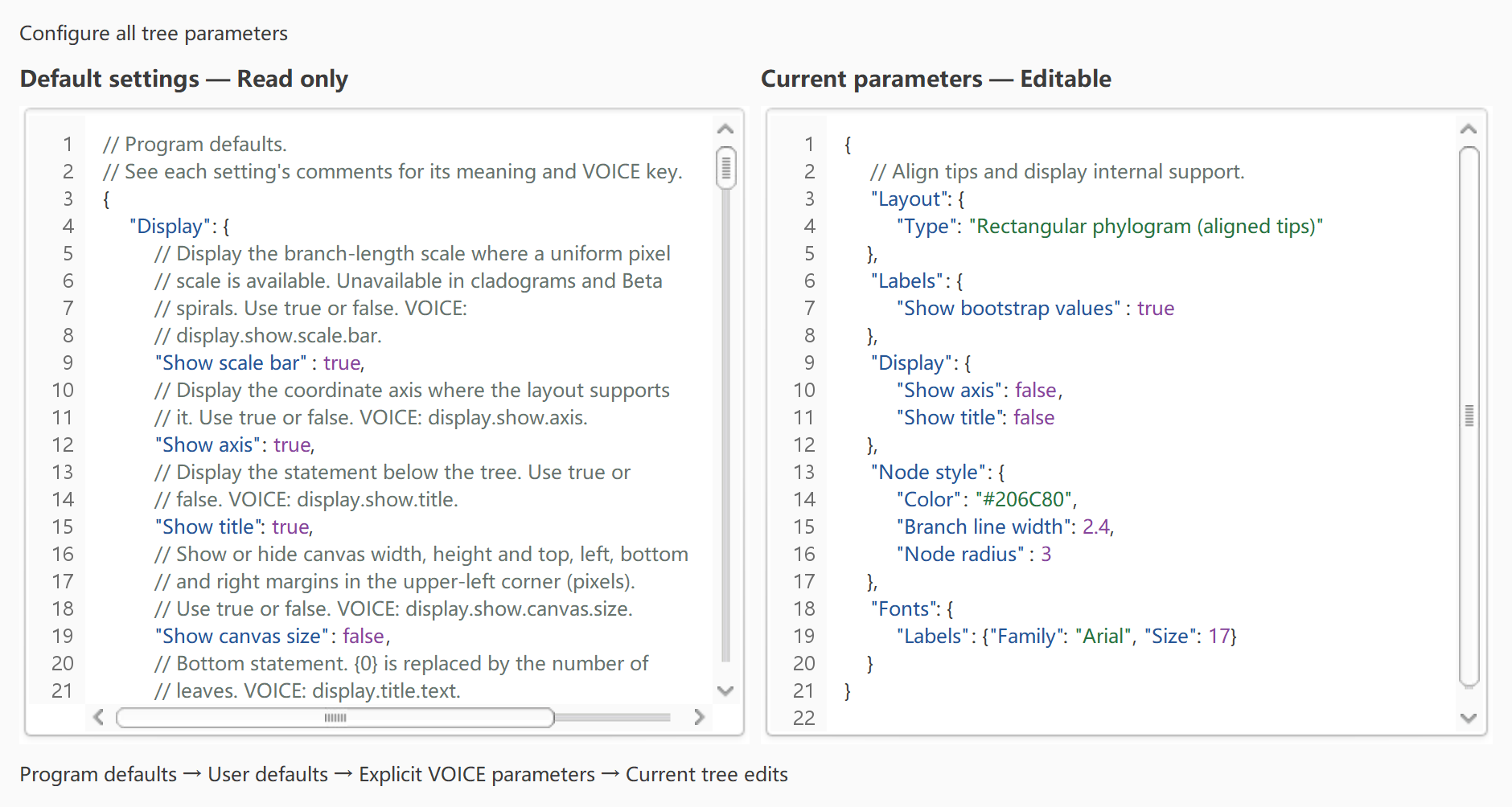

**Supp. Fig. S4. Advanced parameters in JSON with comments (JSONC).** The left pane lists defaults and canonical VOICE parameter keys; the right pane holds the overrides applied in S3. Direct application and file reload matched across all 1,343,680 pixels (1,360 × 988).

### Matching three annotation tracks to tip names

Supp. Figs. S5–S8 follow one interactive edit from the original plot to its reproduction in a fresh R session. Passeriformes occupies the bottom row throughout.

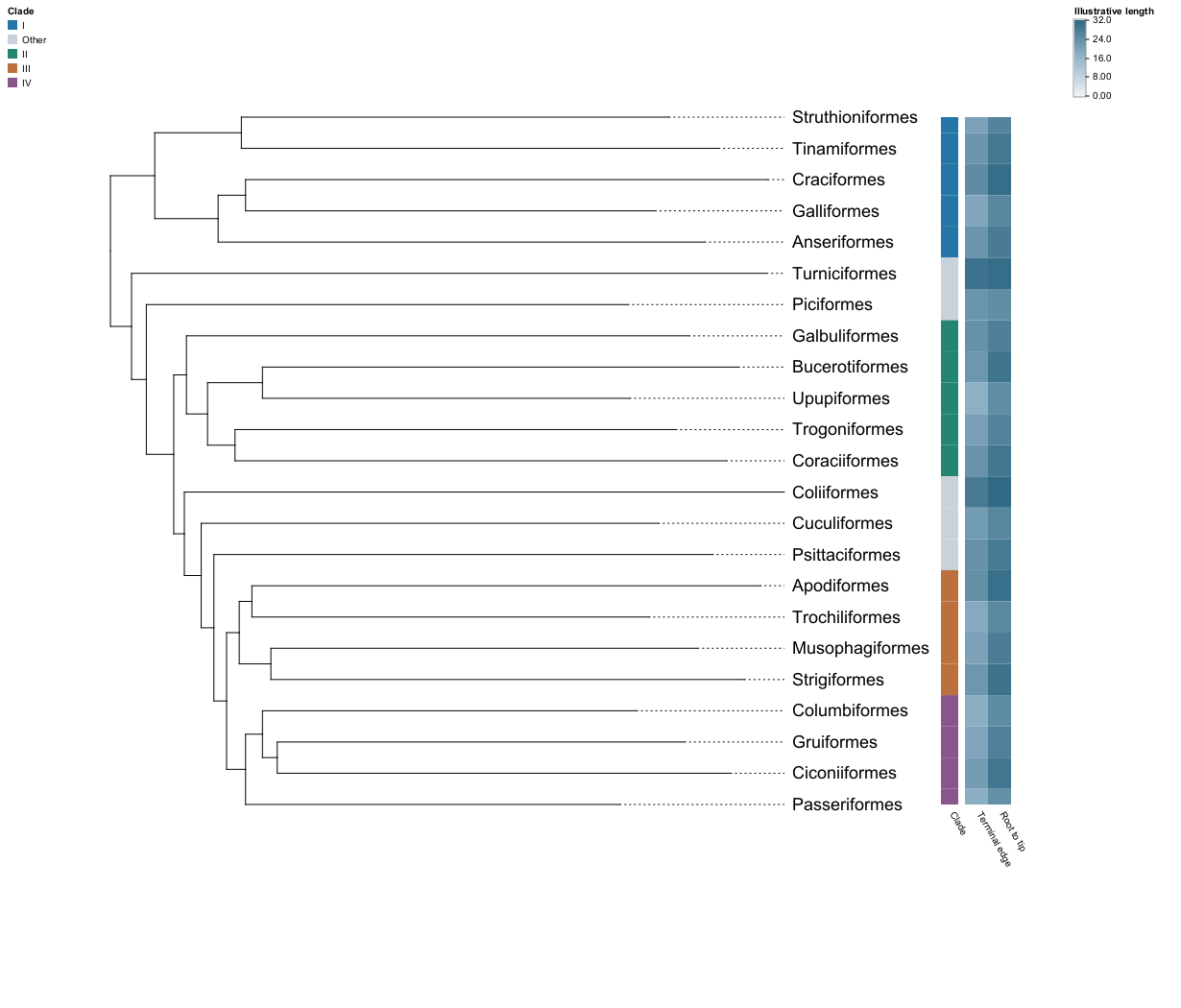

**Supp. Fig. S5. Annotated bird-order tree before editing.** The aligned rectangular view uses the 23-order demonstration tree (also shown across layouts in S22–S52). Tracks encode clade membership, terminal branch length, and root-to-tip distance on a shared blue-gray scale, matched strictly by tip name.

### Positioning an arrow in the preview

The annotation points to the aligned position of Passeriformes immediately before its label in the bottom row.

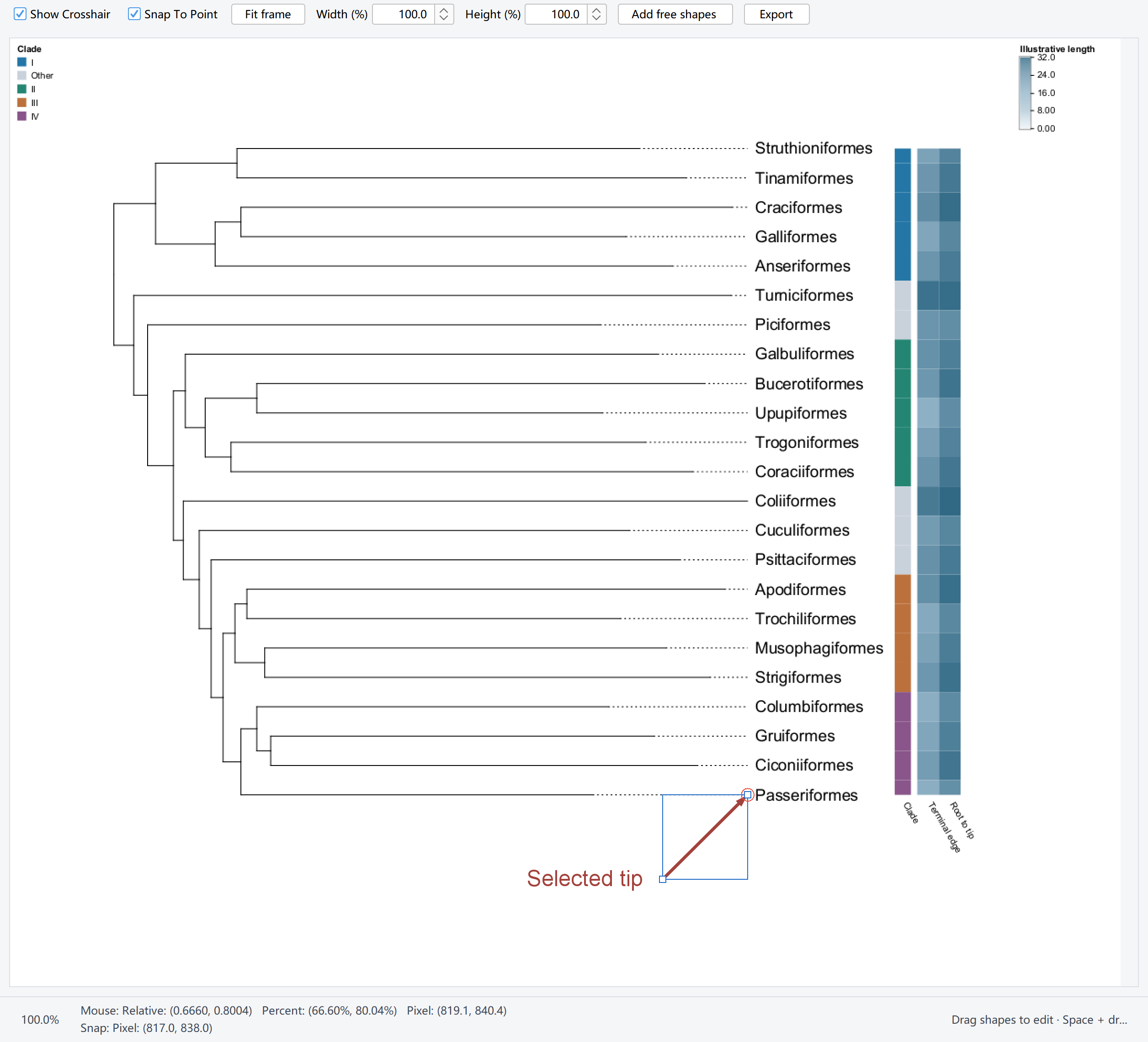

**Supp. Fig. S6. Snapping an arrow to a tip.** The preview displays the text “Selected tip” and a free arrow. Snap To Point locks the arrow endpoint onto the alignment guide (red circle); blue handles indicate active selection during offscreen Swing capture.

### Copying the graphical edits as R code

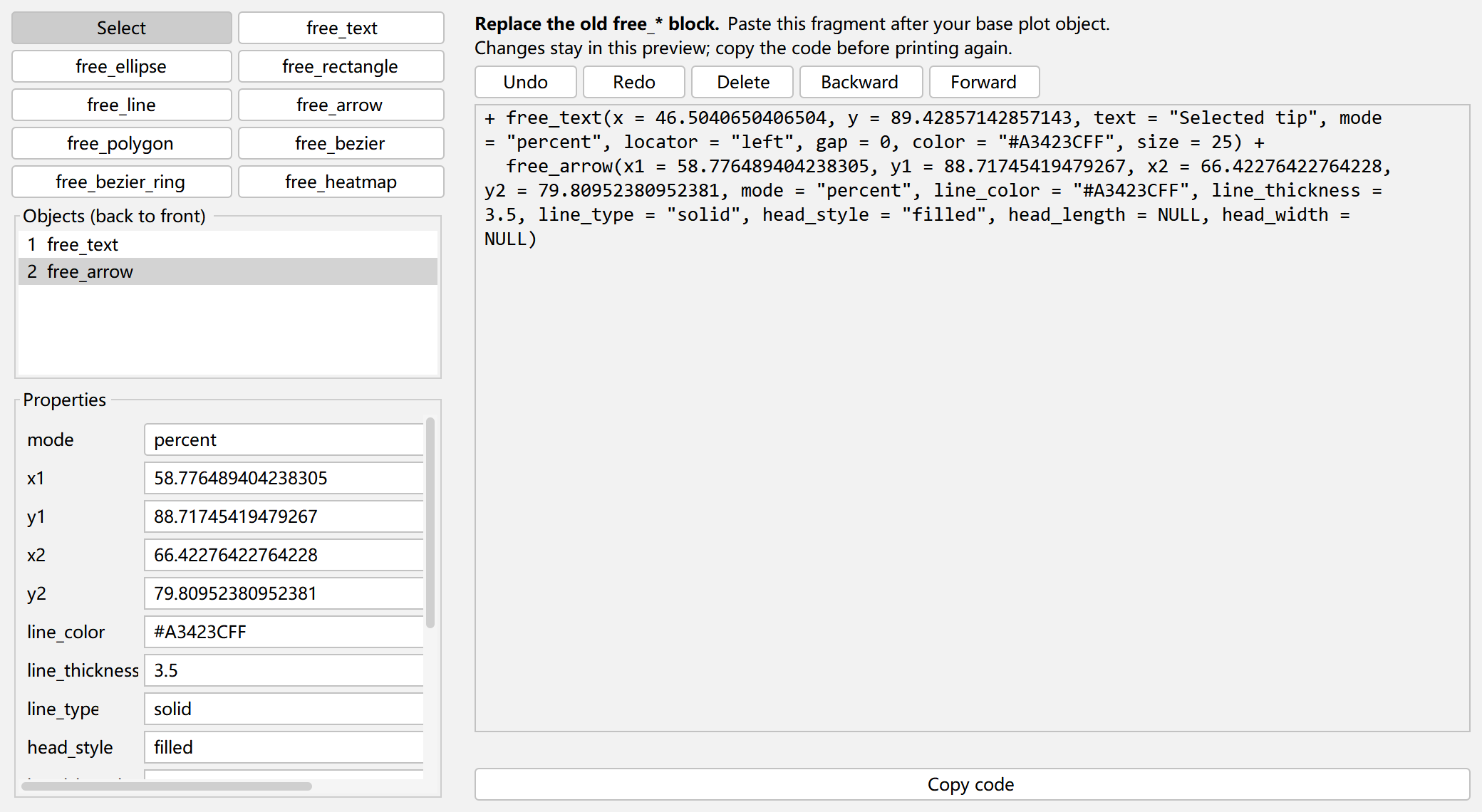

**Supp. Fig. S7. R calls generated by the editor.** The object list on the left corresponds to the free_text() and free_arrow() calls serialized on the right. Copy code transfers both calls with percentage coordinates to the clipboard for script replay.

### Reproducing the edited plot in R

A fresh R session rebuilt the three-track plot from S5 and appended the two calls copied from the editor in S7.

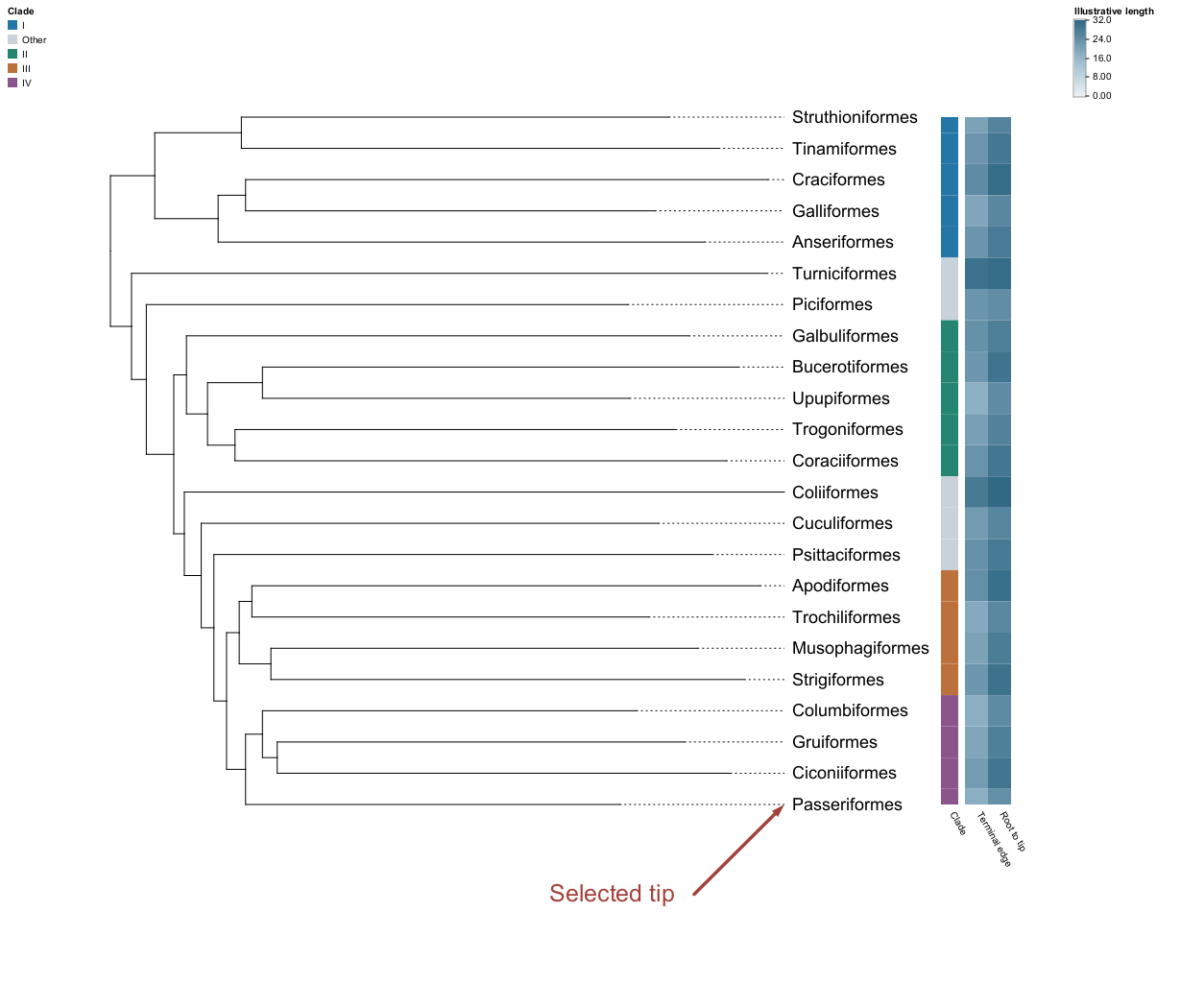

**Supp. Fig. S8. Replayed text and arrow.** The arrow points to Passeriformes and all three tracks preserve their row alignment. Pixel comparison against the edited export found 0 differences across all 1,291,500 RGB pixels (1,230 × 1,050).

### Nine free-form graphical primitives on a seven-member subtree

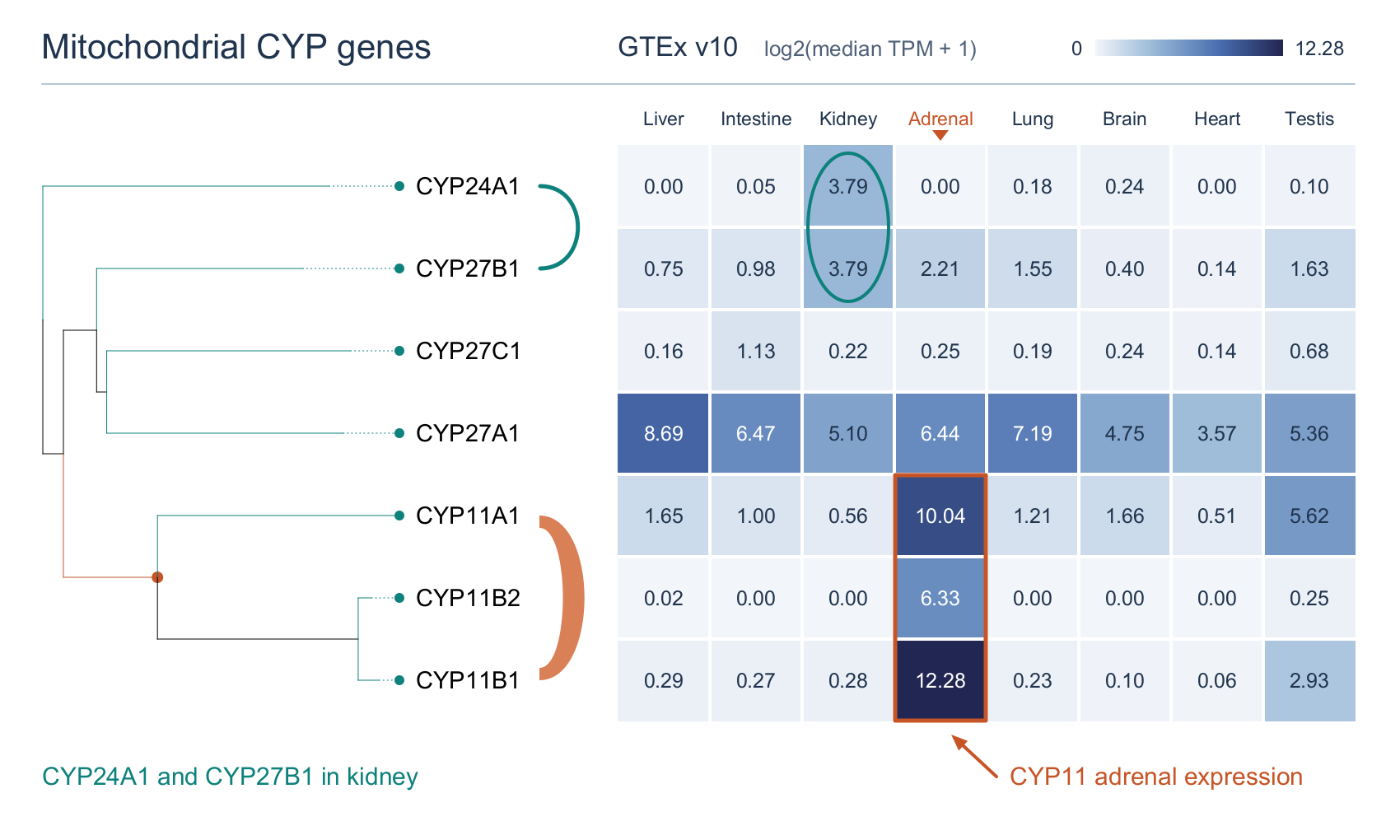

**Supp. Fig. S9. Expression in the mitochondrial CYP clade.** The 7 × 8 free_heatmap follows subtree tip order on the shared 0–12.2845 log₂(TPM + 1) scale used in Figure 6 and S53. A teal Bézier curve and ellipse link CYP24A1 and CYP27B1 to kidney values (3.79); an orange Bézier ribbon, triangle (free_polygon), frame (free_rectangle), and arrow highlight adrenal expression across the three CYP11 members.

### Inspecting adrenal expression in CYP11B1

The red crosshair marks the hovered tip. Heatmap cells show log₂(median TPM + 1), whereas the hover card lists raw median TPM.

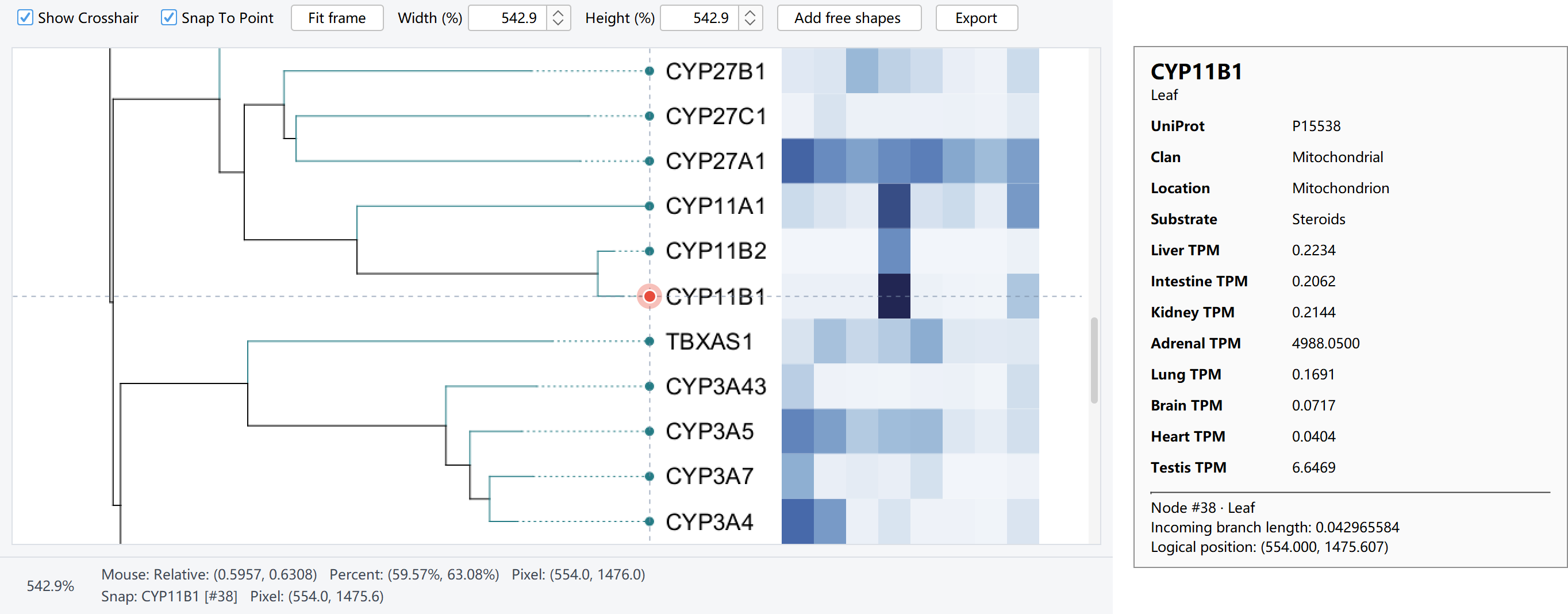

**Supp. Fig. S10. CYP11B1 in the mitochondrial clade.** The interact(df) card identifies CYP11B1 (UniProt P15538), mitochondrial localization, steroid substrate class, and an adrenal median of 4,988.05 TPM (card four-decimal display: 4,988.0500 TPM, matching log₂ = 12.28 in S9). The native card is shown beside the viewport so the heatmap remains unobstructed.

### Inspecting brain expression in CYP46A1

Moving the pointer across tips updates the interact(df) metadata card without redrawing the cached tree.

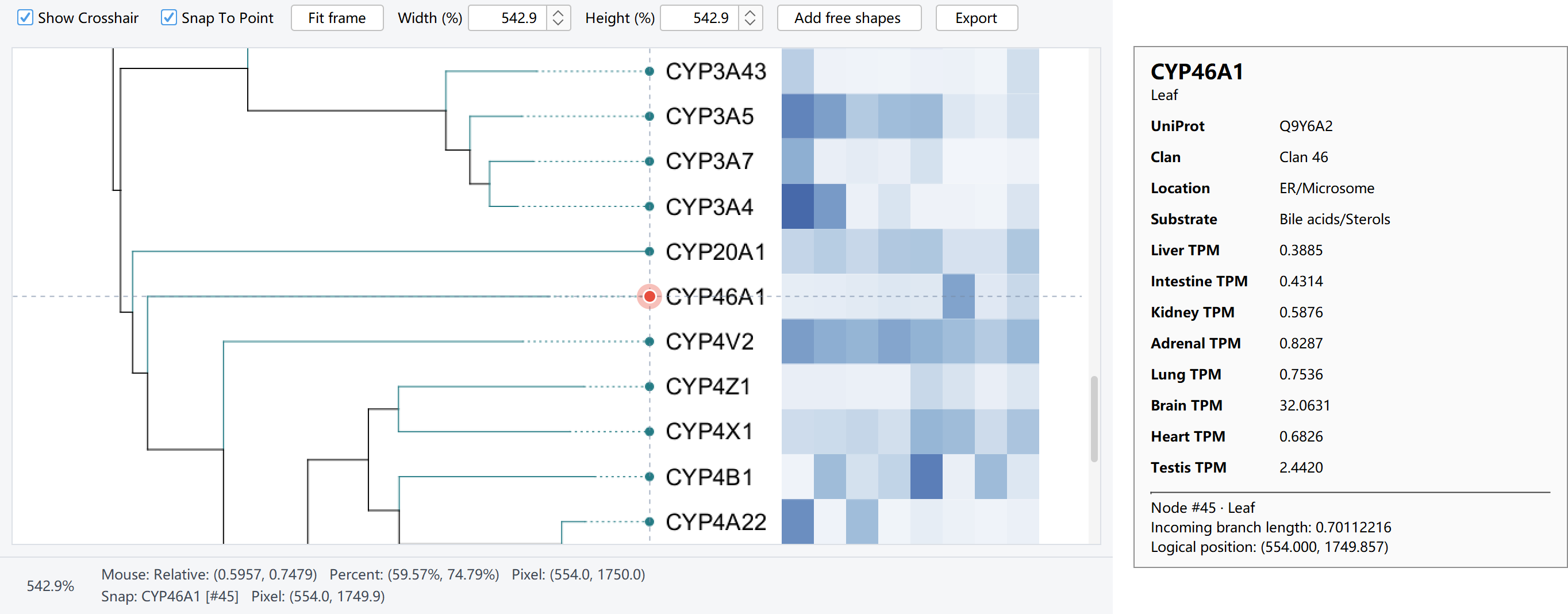

**Supp. Fig. S11. CYP46A1 in the brain cortex.** Complementing the leaf (CYP11B1) and internal MRCA (Mammals) Snap To Point views in Figure 3c, the crosshair marks CYP46A1 (UniProt Q9Y6A2); its brain cortex median of 32.06 TPM (card four-decimal display: 32.0631 TPM, sixth column) is the highest among all eight tissues. The status bar records relative, percent, and pixel canvas coordinates.

### Editing a tree in Creative mode

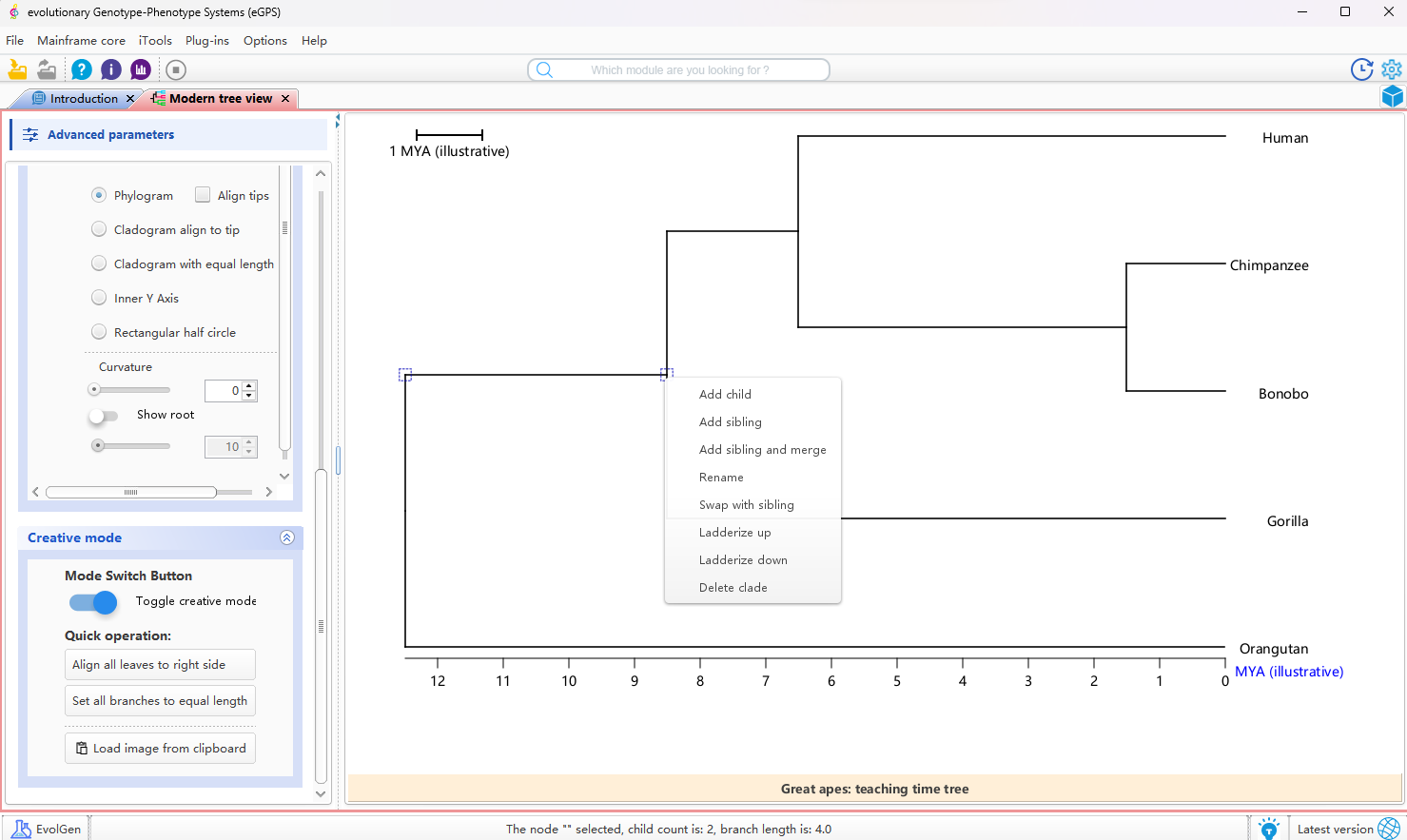

**Supp. Fig. S12. Operations on a selected node.** The blue switch activates Creative mode on the great-ape teaching tree from S1. Right-clicking an internal node exposes commands to add children or siblings, merge parent branches, rename, reorder clades, or delete a clade.

### Tracing the length of one branch

A four-tip test tree (dark lines) overlays a pale reference outline before (top) and after (bottom) one horizontal drag.

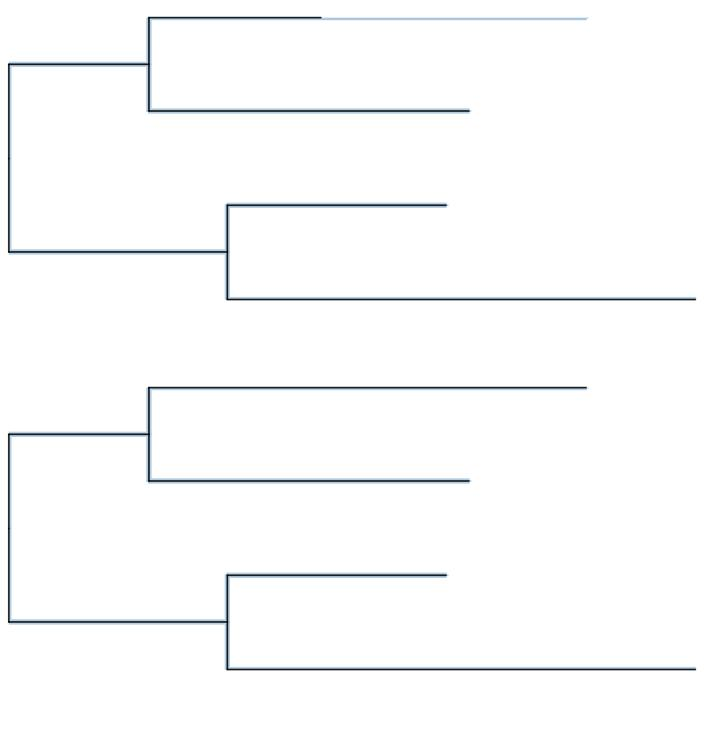

**Supp. Fig. S13. Adjustment of a terminal branch.** A single horizontal drag through the production Swing listener updated the first branch length from 1.10 to 2.7979 (target 2.80), finishing 0.36 canvas px from the reference while preserving topology and all five remaining branches in exported Newick.

### Restoring a tip and transferring the tree to R

Ciconiiformes was pruned, restored as sister to Gruiformes in MTV-GUI, exported as Newick, and annotated downstream in MTV-yytree.

| 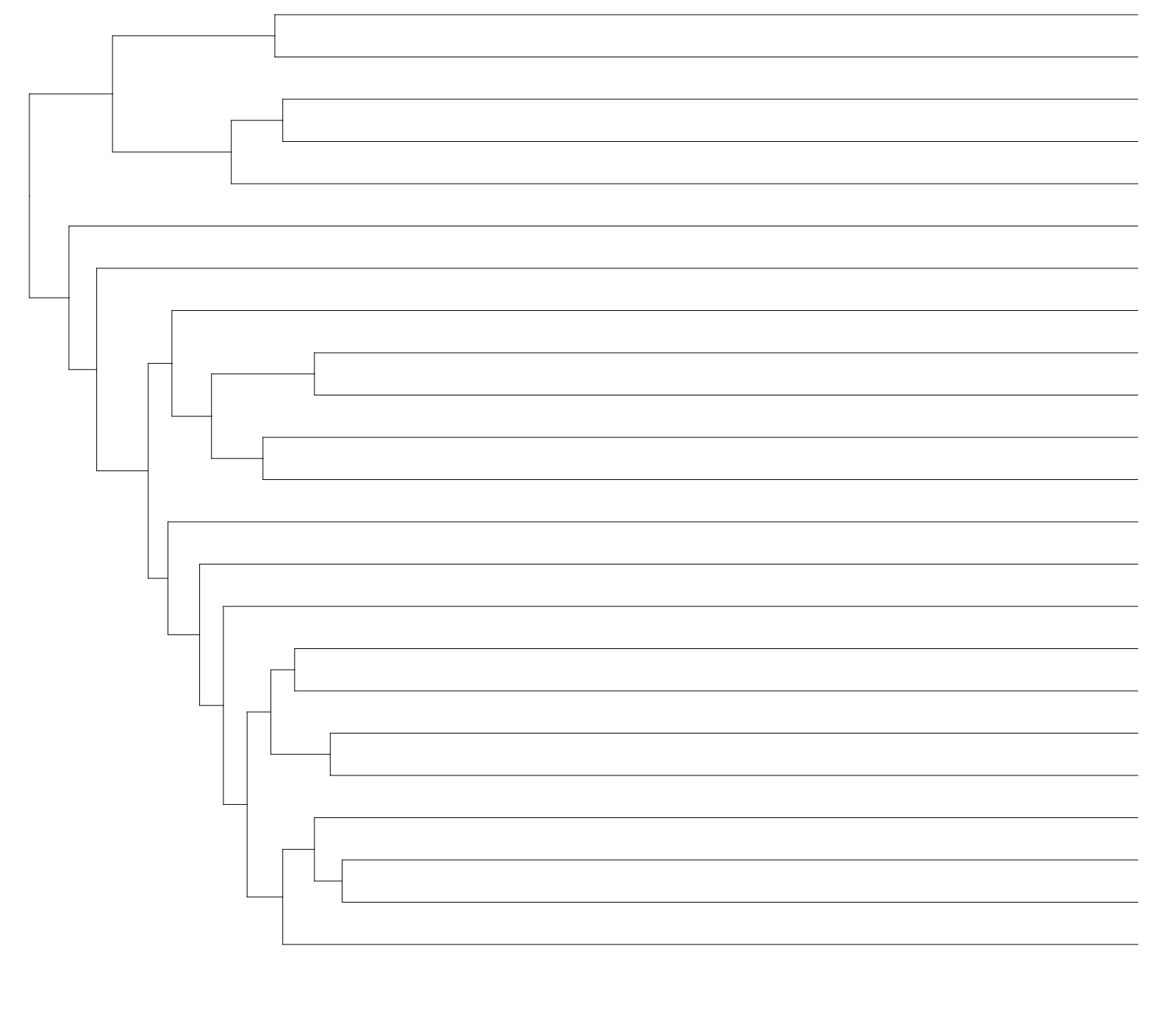 | 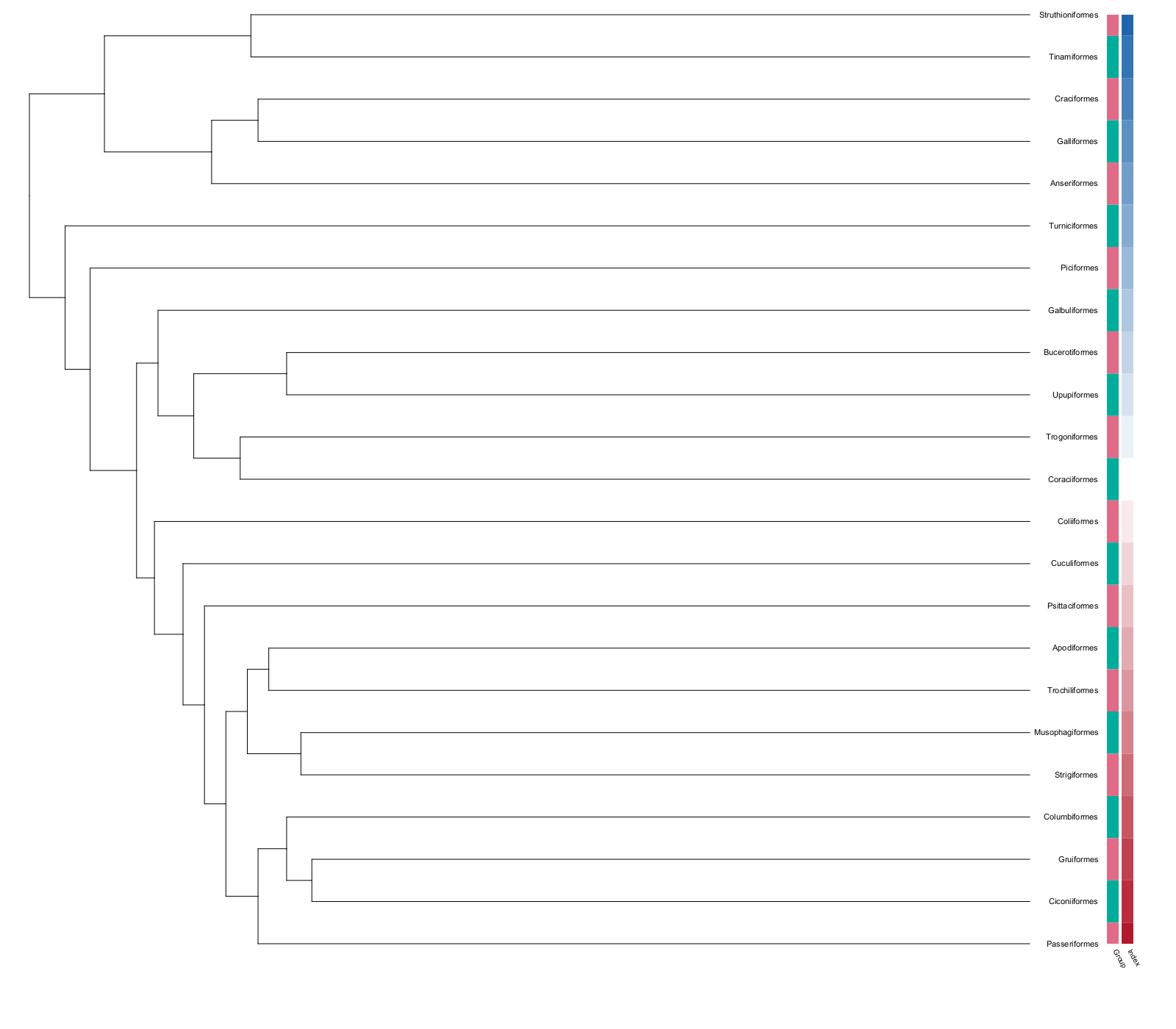 |
| --- | --- |
| **Supp. Fig. S14. Reference bird-order tree.** The 23-order tree retains original branch lengths from the classic ape::bird.orders benchmark dataset (Sibley and Ahlquist 1990). The second and third tips from the bottom form the test sister pair. | **Supp. Fig. S15. Downstream annotation after Newick export.** All 23/23 tip names matched MTV-yytree tracks (Group and Index strips), with a maximum branch-length error of 0.006329 (rounded to 0.0063 in Figure 4a; tolerance 0.017722). |

### Tree operations and layout controls

The five top buttons under Tree layout select rectangular, circular, spiral, slanted, and unrooted families from left to right.

| 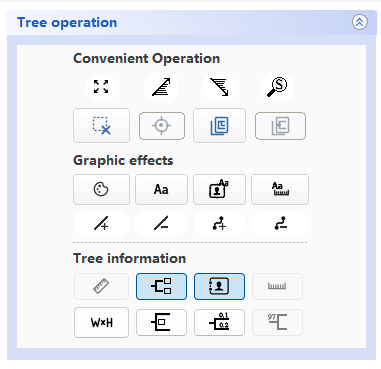 | 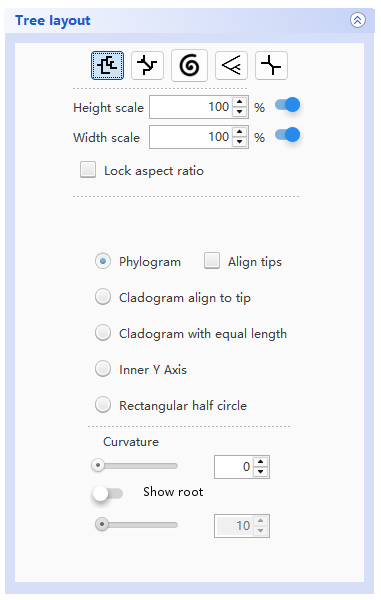 | 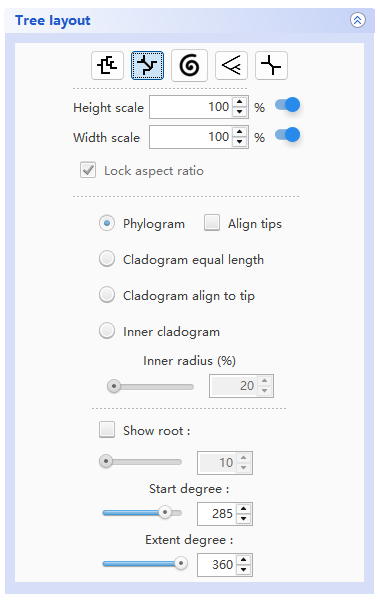 |
| --- | --- | --- |
| **Supp. Fig. S16. Tree operations.** Groups selection, ordering, graphical styling, and display controls. | **Supp. Fig. S17. Rectangular layout controls.** Provides phylogram, aligned phylogram, two cladograms, internal Y-axis, half-circle arch, and branch-curvature controls. | **Supp. Fig. S18. Circular layout controls.** Sets inner radius, starting angle, and angular extent (360° shown). |

### Spiral, slanted, and unrooted tree controls

Scale and aspect-ratio controls remain persistent across layout switches while family-specific controls update below.

| 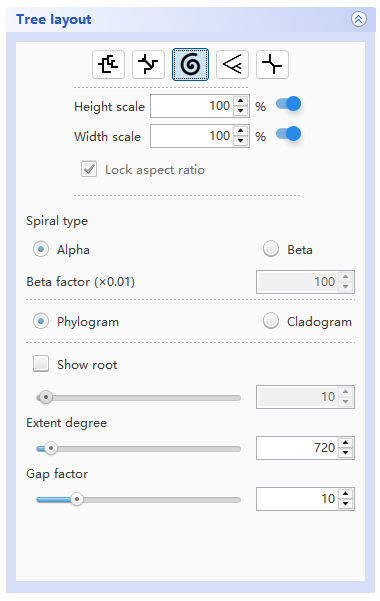 | 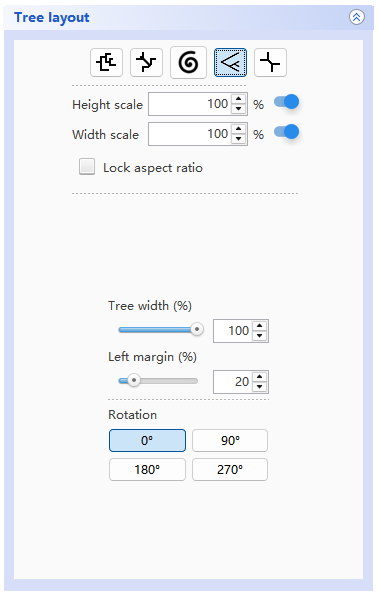 | 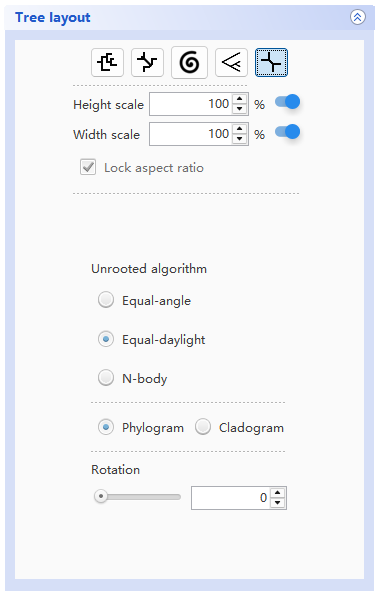 |
| --- | --- | --- |
| **Supp. Fig. S19. Spiral controls.** Alpha and Beta Archimedean spirals each support phylogram and cladogram modes (two-turn 720° Alpha phylogram selected). | **Supp. Fig. S20. Slanted tree controls.** Adjusts tree width, left margin, and 90° orientation controls. | **Supp. Fig. S21. Unrooted tree controls.** Selects equal-angle, equal-daylight, or N-body layout in phylogram or cladogram mode. |

### MTV-GUI | Rectangular phylograms

S22–S26, S28–S33, and S36–S52 use the 23-order bird tree from S35 with fixed terminal multipliers (0.82–1.16) solely to highlight tip alignment; topology and internal branch lengths remain unchanged.

| 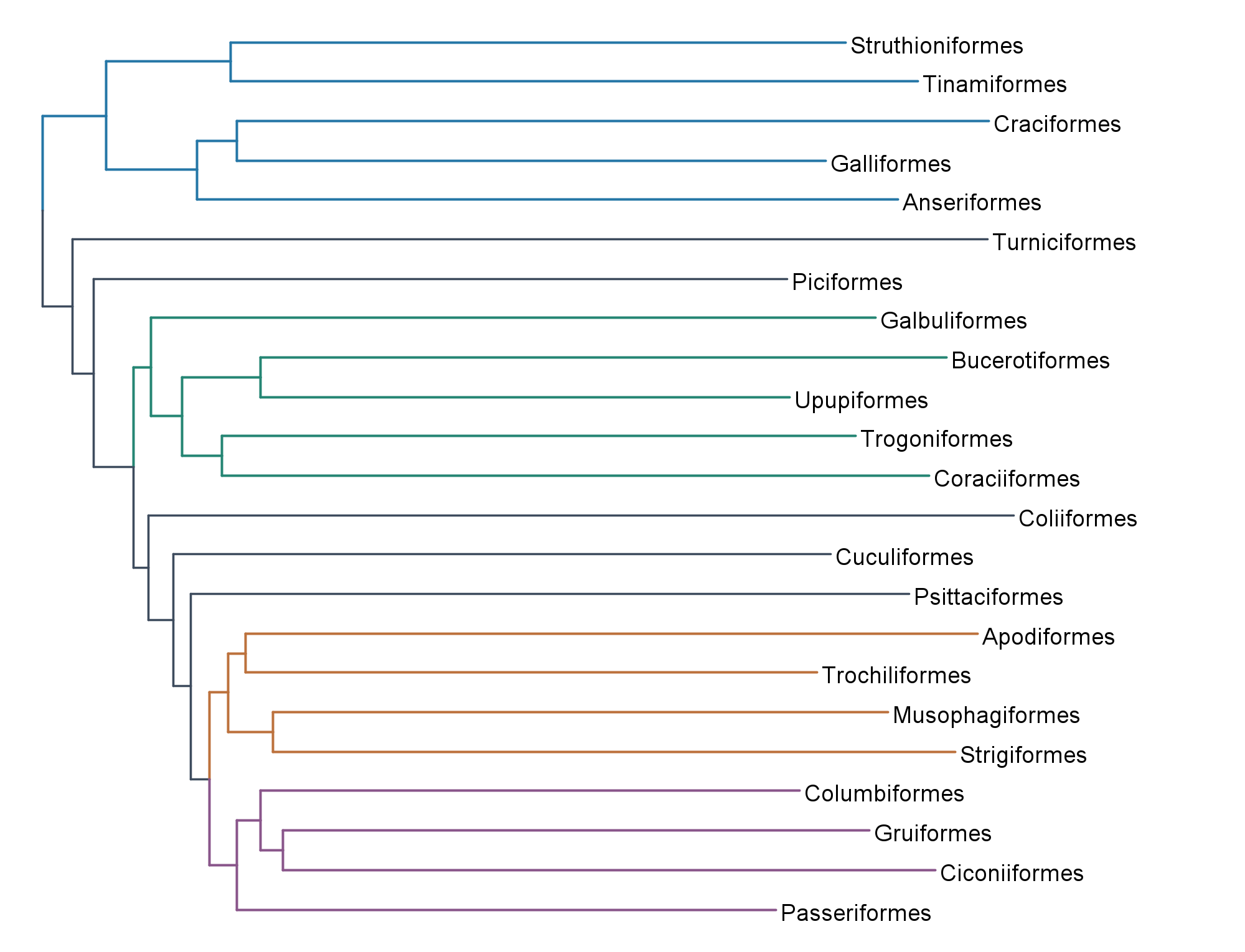 | 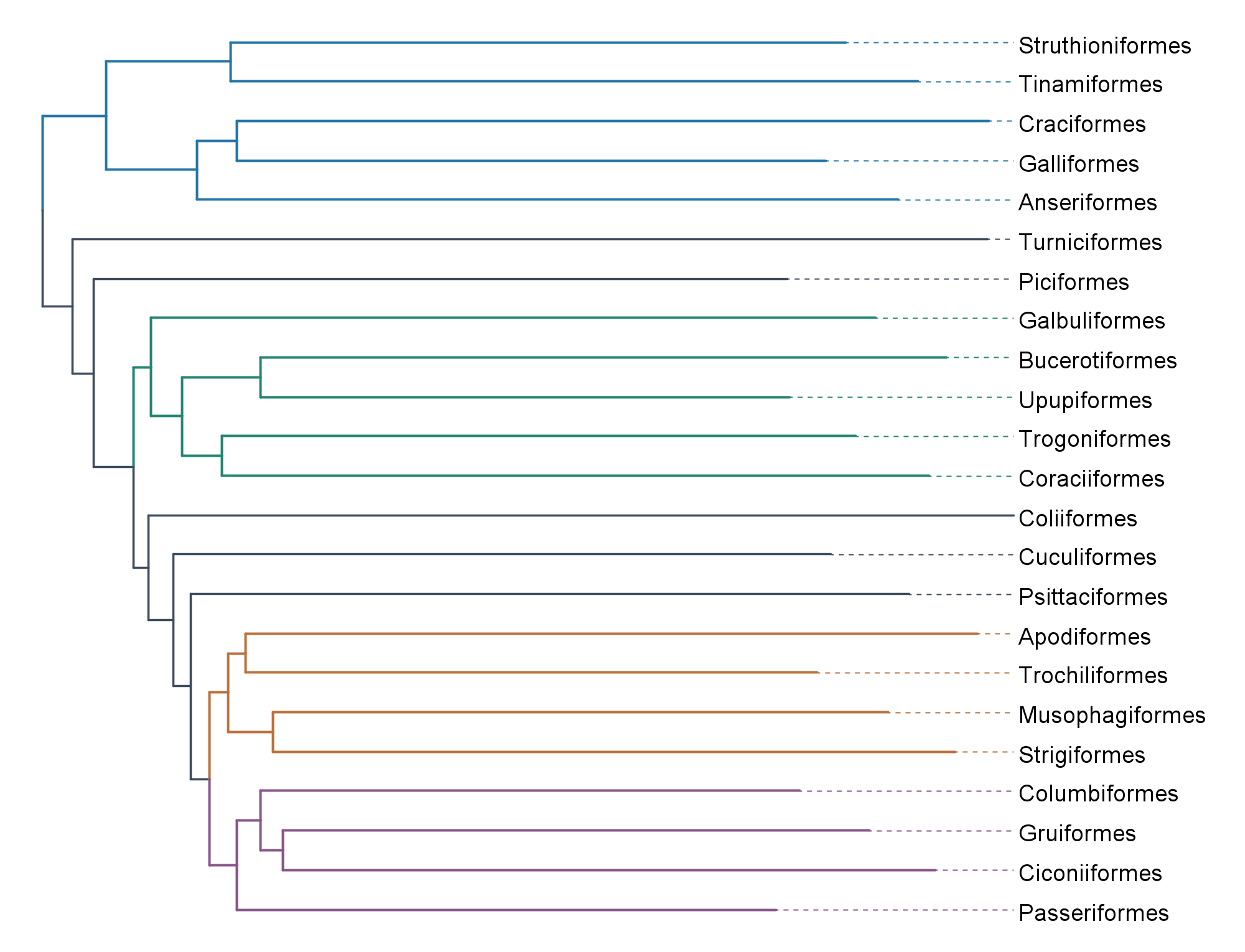 |
| --- | --- |
| **Supp. Fig. S22. Rectangular phylogram (rect_phylo_left).** Terminal branches end at their demonstration lengths; four clade colors stay consistent across all layout panels. | **Supp. Fig. S23. Aligned rectangular phylogram (rect_phylo_align2tip).** Dotted guides extend shorter branches to a common label column while solid segments preserve branch lengths. |

### MTV-GUI | Rectangular cladograms and internal axis

Three topological rectangular views highlighting branching order.

| 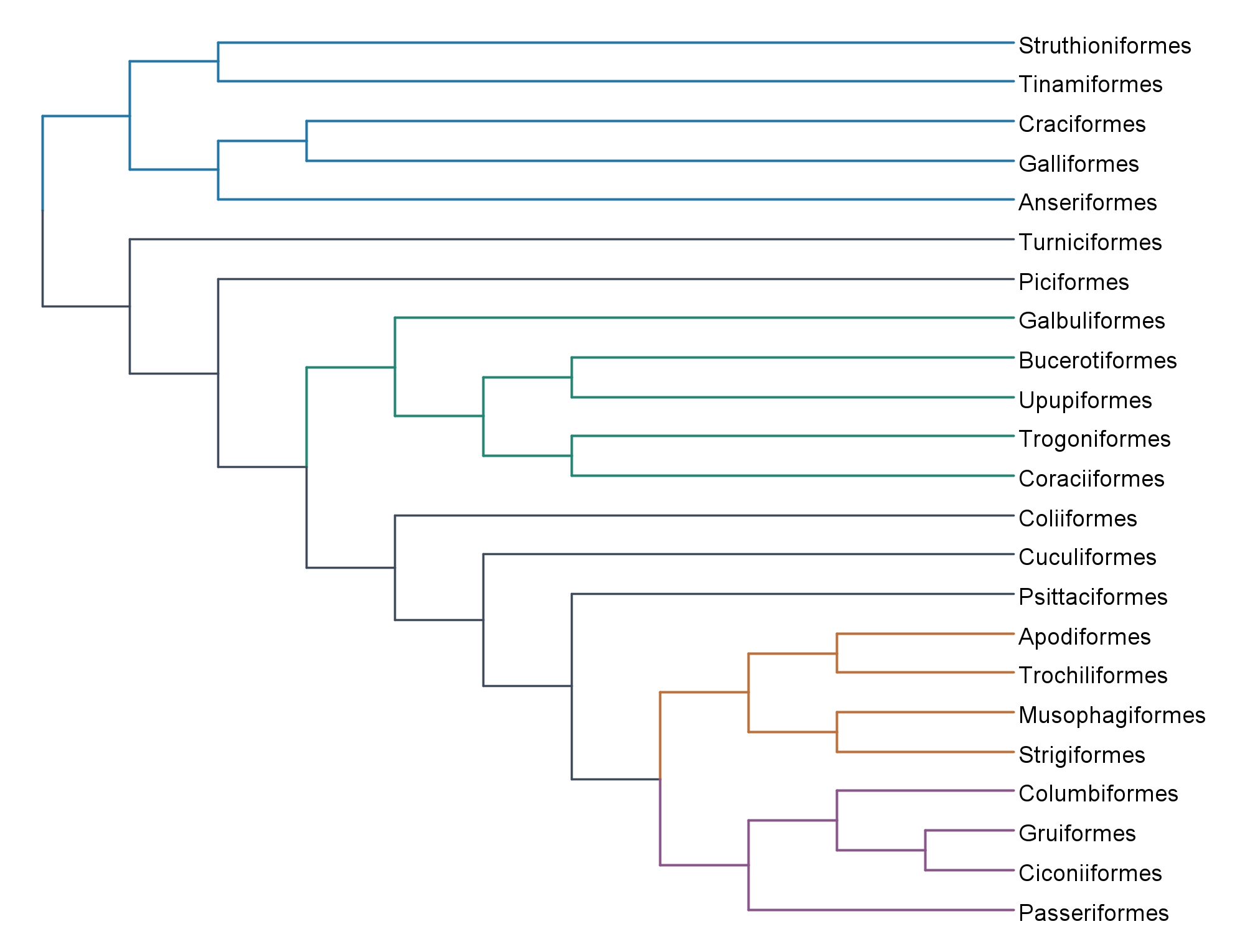 | 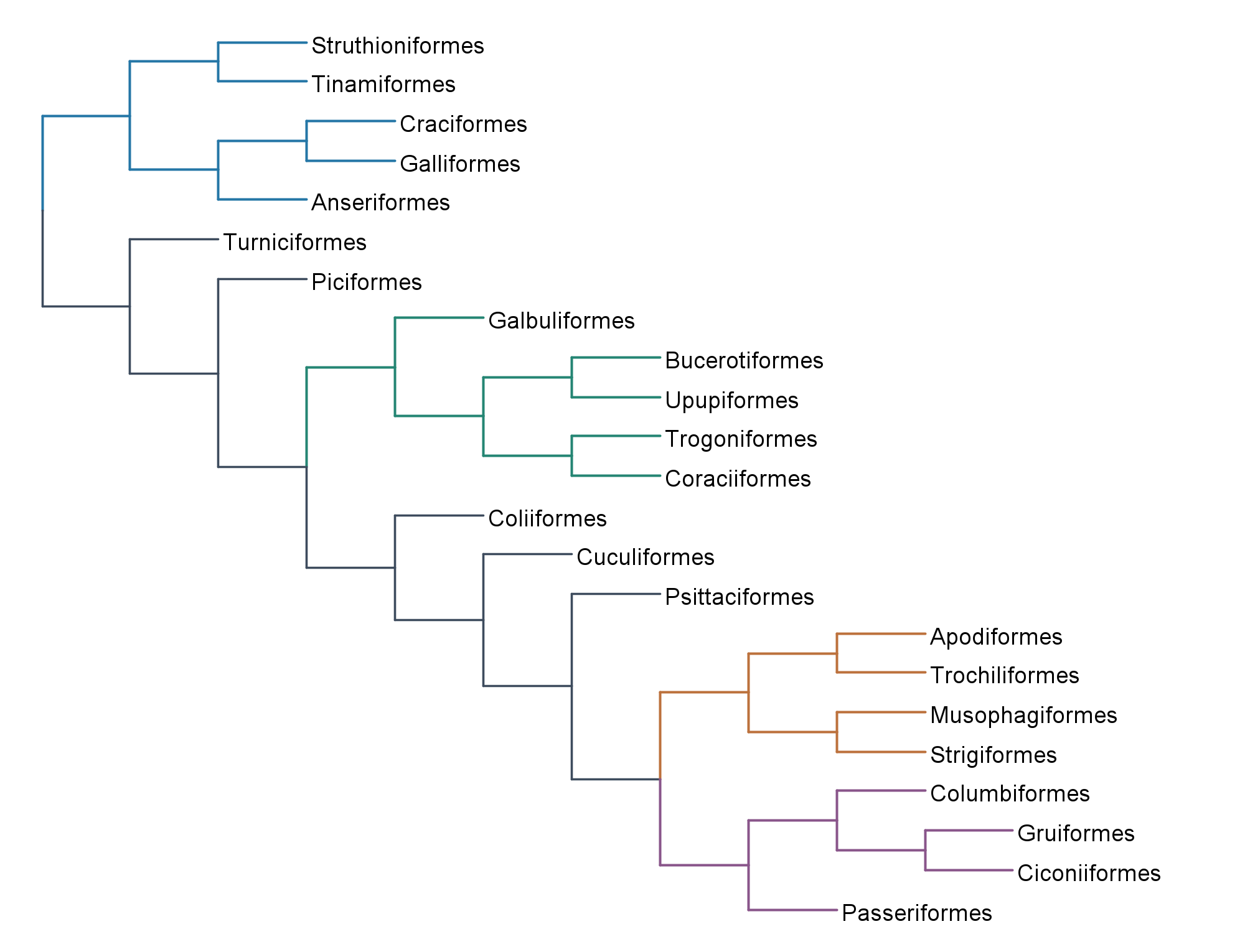 | 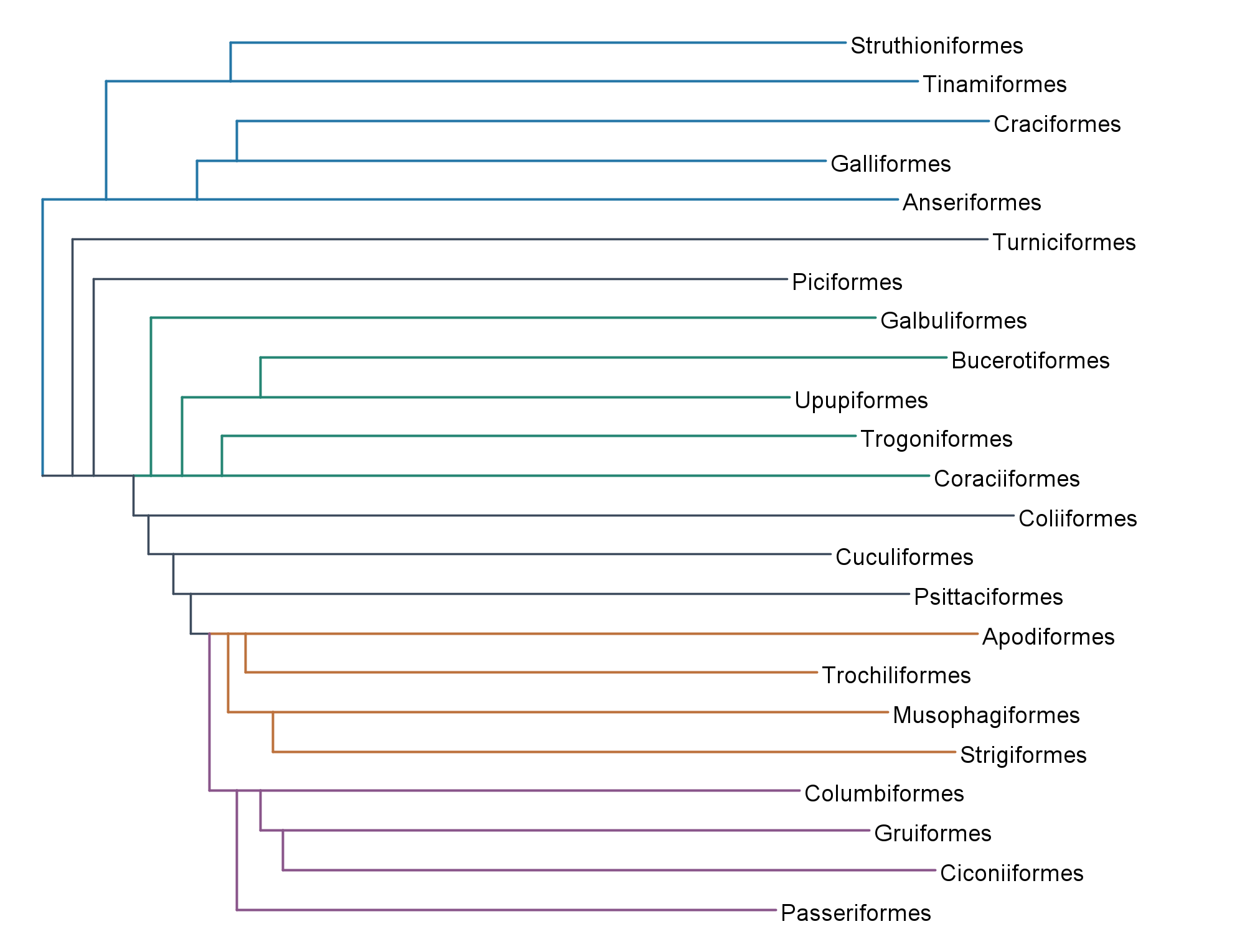 |
| --- | --- | --- |
| **Supp. Fig. S24. Aligned cladogram (rect_clado_aligned_left).** All terminal branches extend to a single vertical alignment line. | **Supp. Fig. S25. Equal-branch-length cladogram (rect_clado_equal_left).** Successive branching depths occupy uniform horizontal intervals. | **Supp. Fig. S26. Internal-nodes-on-Y-axis (rect_inner_yaxis).** Places internal nodes along a shared vertical axis for compact branching-order inspection. |

### Tip labels on a 64-tip circular tree

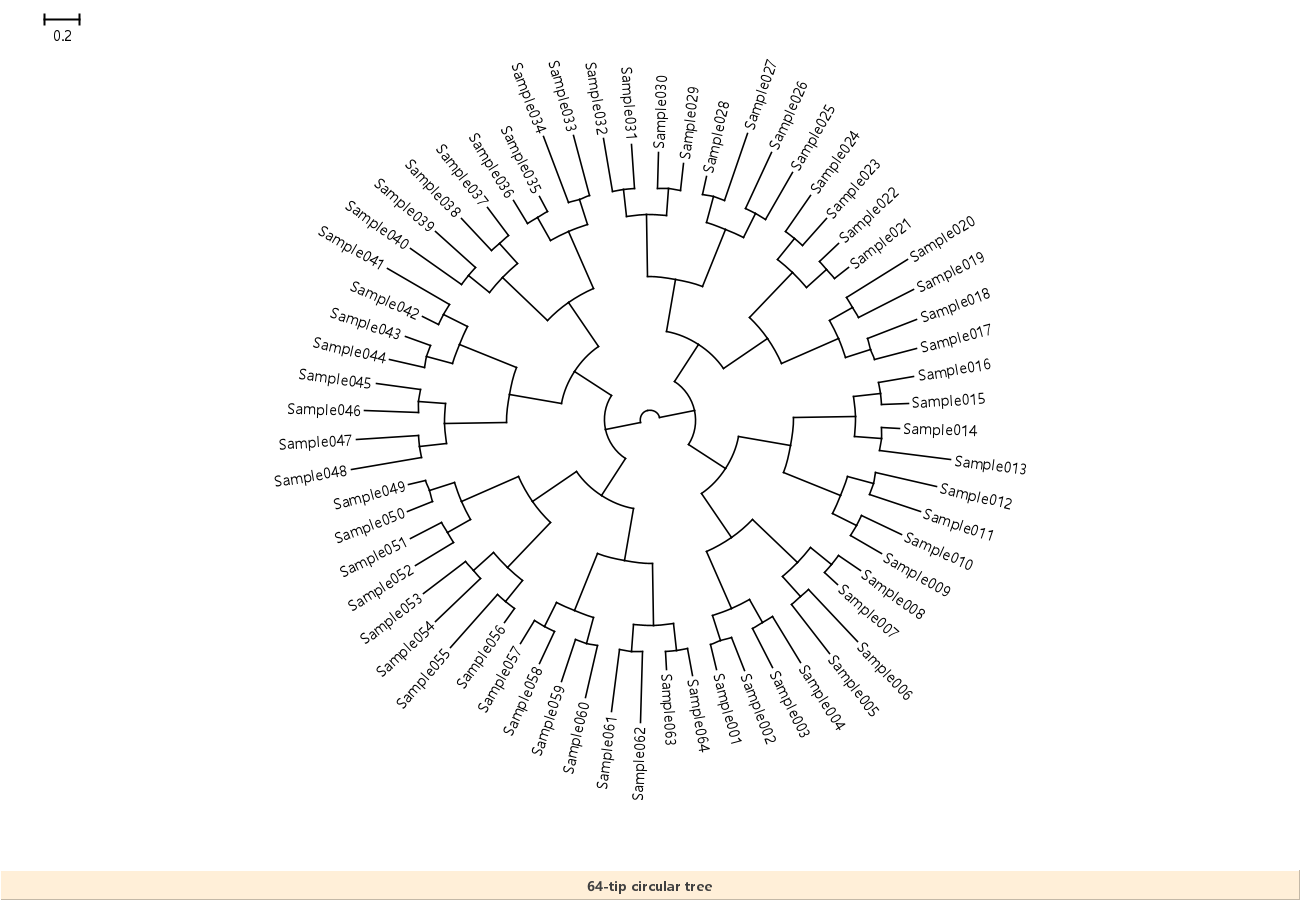

**Supp. Fig. S27. Circular phylogram of 64 synthetic samples.** Radial tip labels follow the full circumference; the scale bar represents 0.2 units of illustrative branch length.

### MTV-GUI | Circular phylograms

Radial distance encodes branch length with or without exterior tip alignment.

| 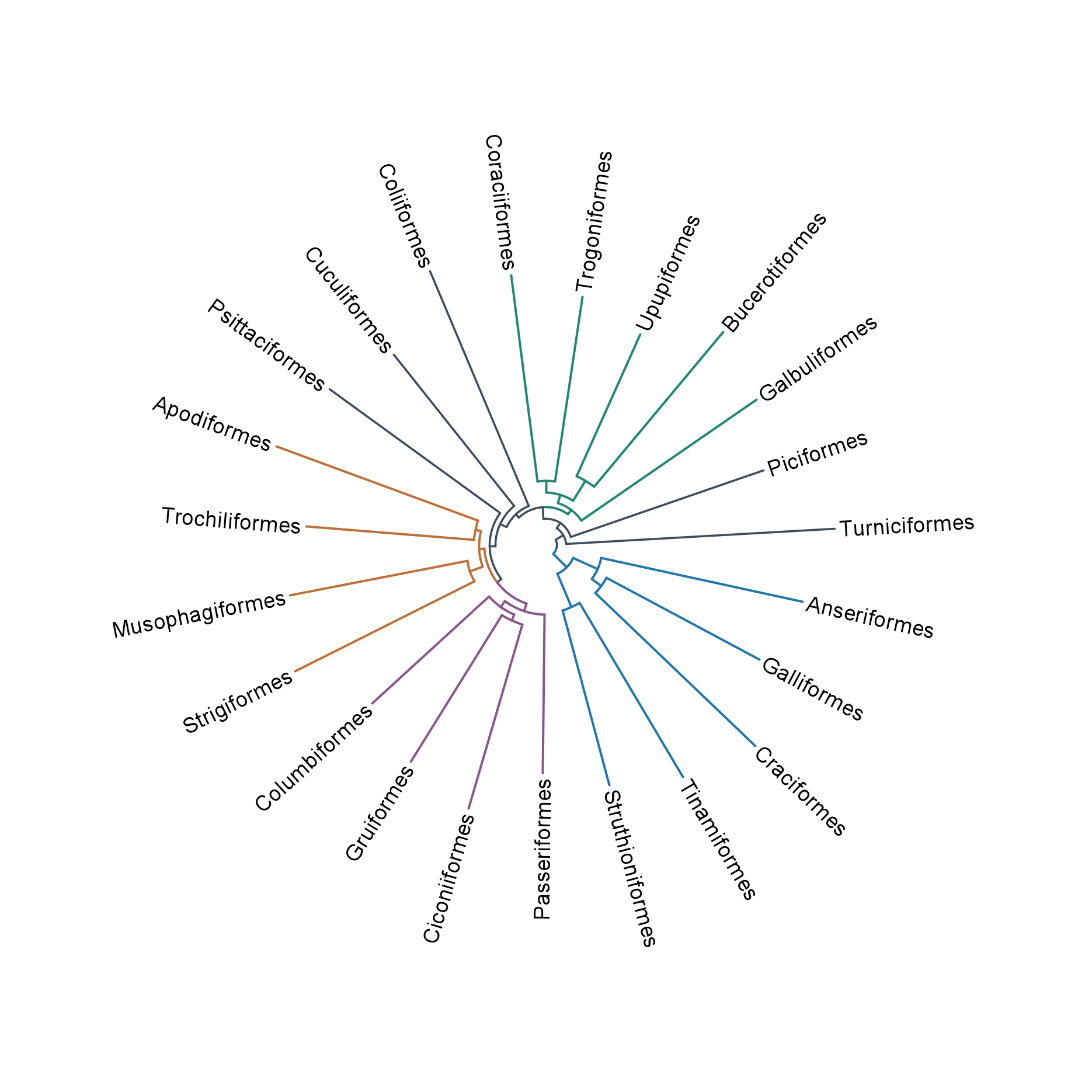 | 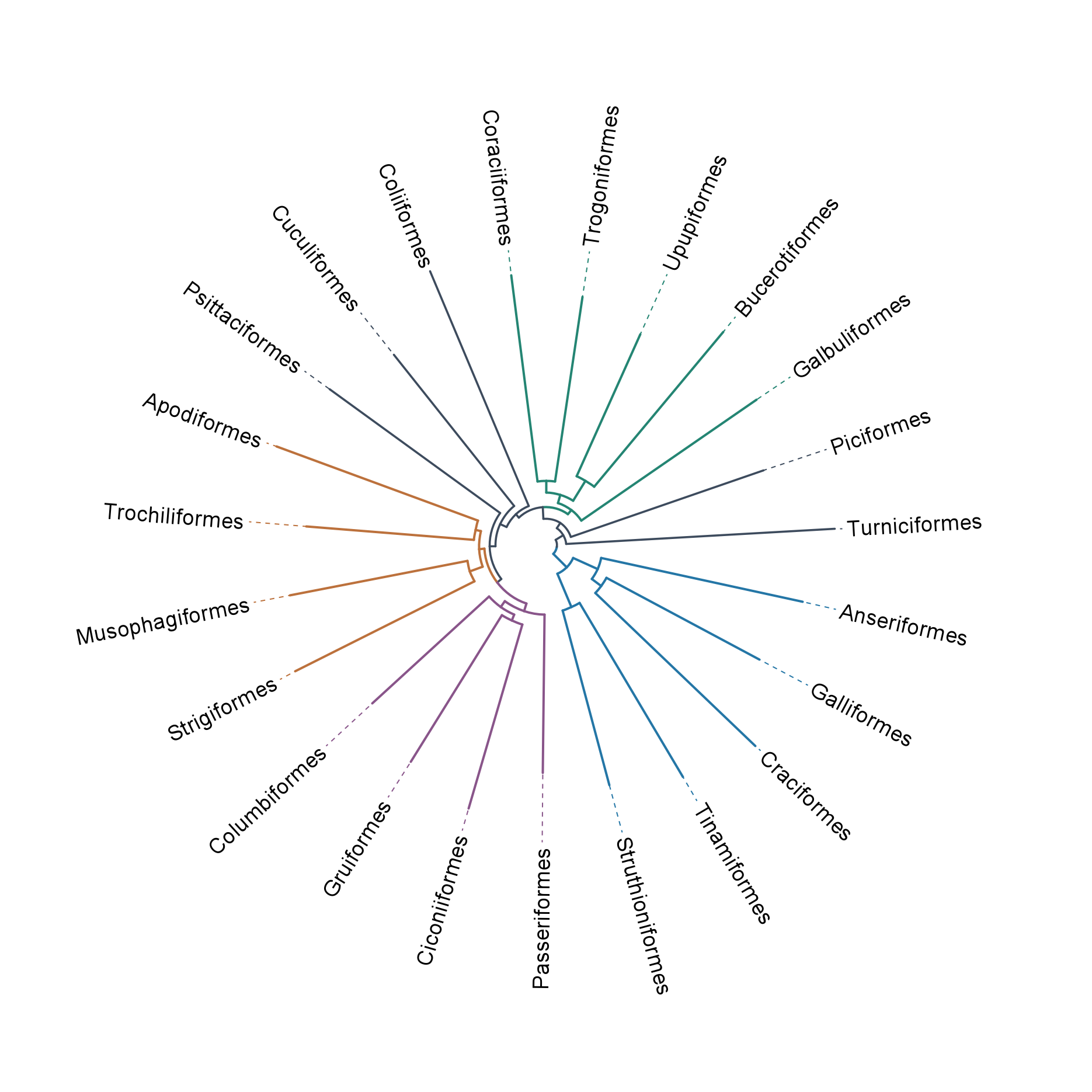 |
| --- | --- |
| **Supp. Fig. S28. Outward circular phylogram.** Tips terminate at radii proportional to root-to-tip distance. | **Supp. Fig. S29. Aligned outward circular phylogram.** Radial dashed guides extend shorter branches to a common outer circle. |

### MTV-GUI | Circular cladograms

Two outward circular cladogram spacing rules.

| 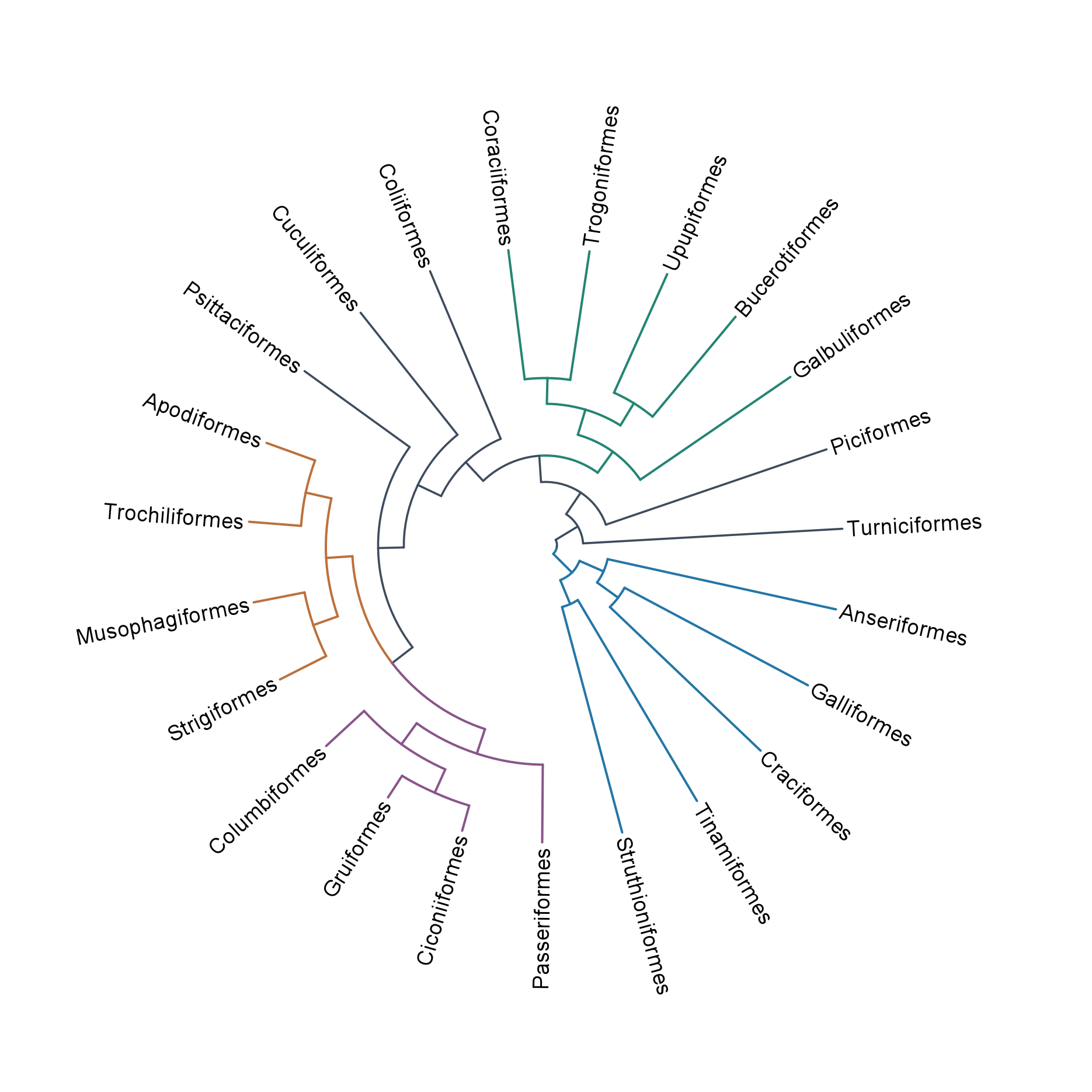 | 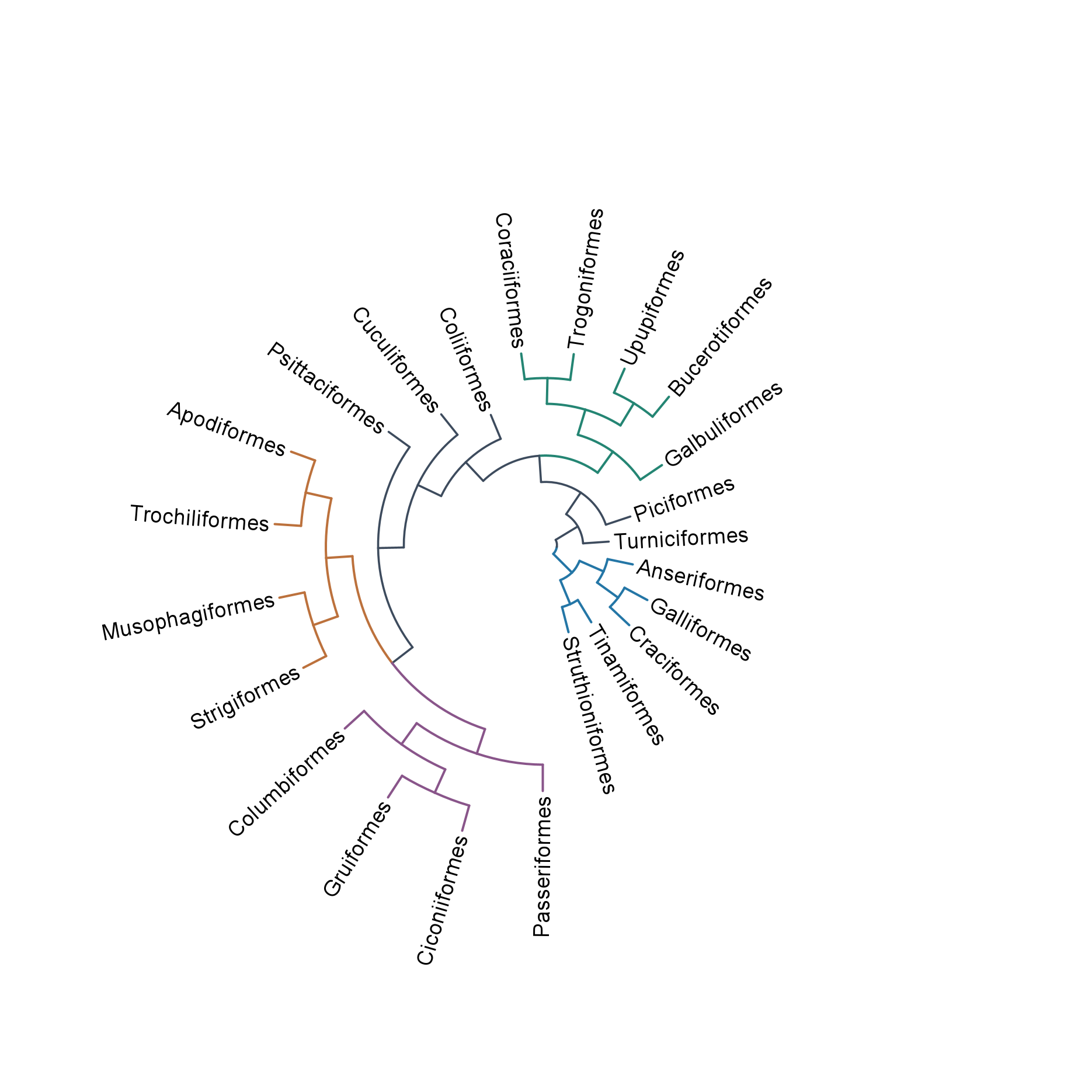 |
| --- | --- |
| **Supp. Fig. S30. Aligned circular cladogram.** All terminal branches reach the outer circumference regardless of node depth. | **Supp. Fig. S31. Equal-branch-length circular cladogram.** Each branching level steps outward by a uniform radial increment. |

### MTV-GUI | Inward circular and arch layouts

Contrasting interior label placement (inward circle) with exterior flank-and-crown placement (arch).

| 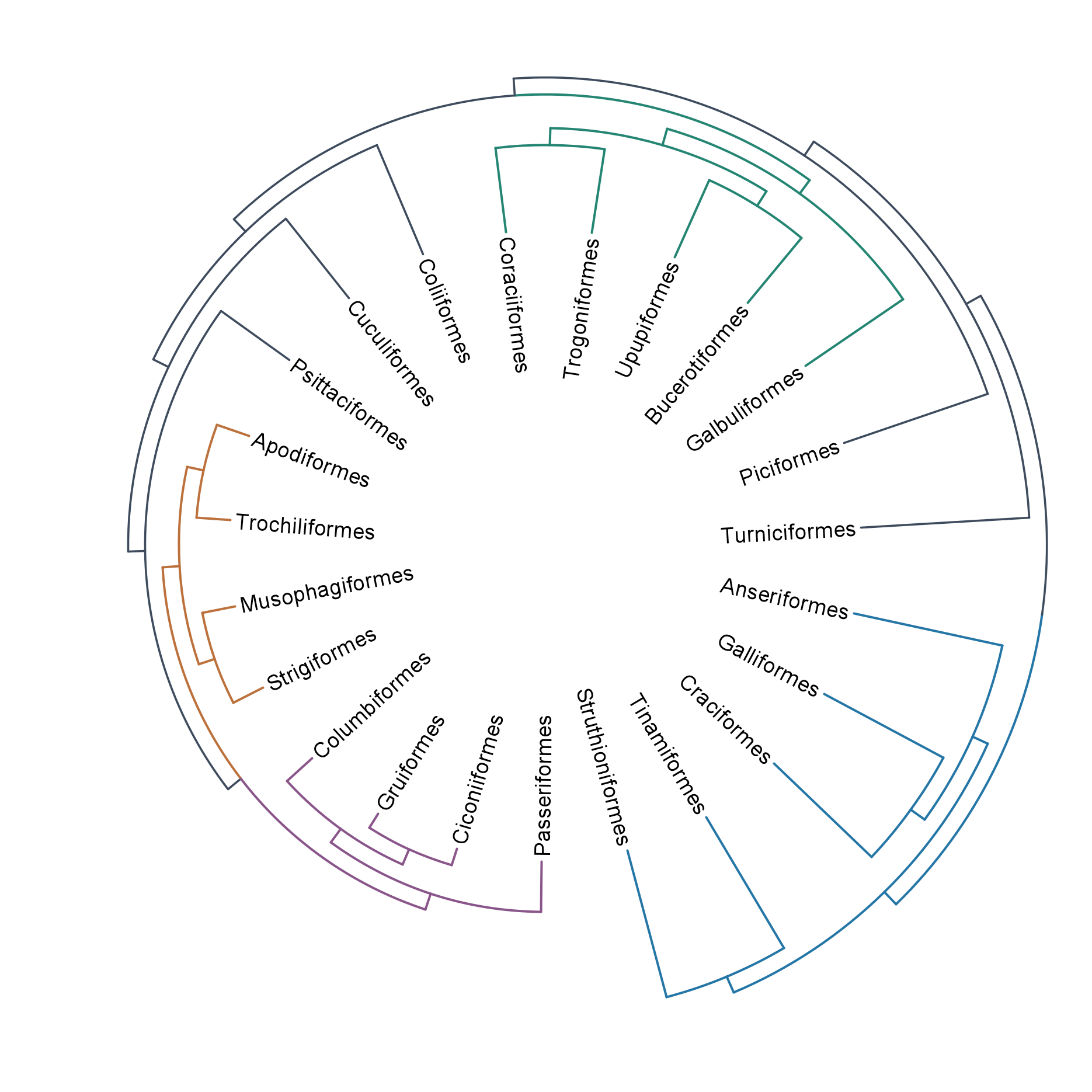 | 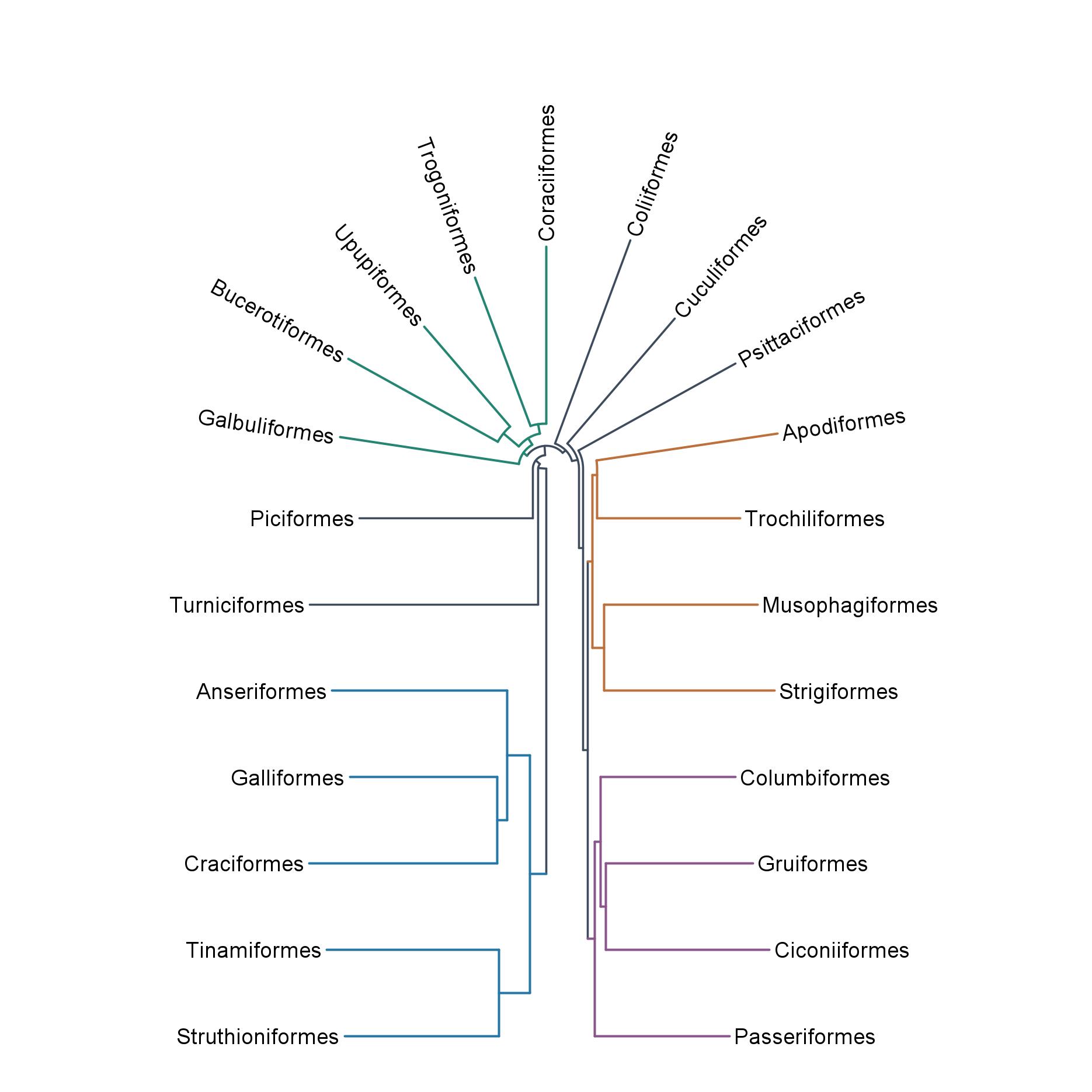 |
| --- | --- |
| **Supp. Fig. S32. Inward circular cladogram (inner_cir_clado).** Tips face inward with an inner radius set to 63% of outer radius to accommodate all 23 order names. | **Supp. Fig. S33. Desktop half-stadium arch (rect_half_circle).** Joins two parallel vertical flanks to a semicircular crown. |

### Three turns of paired 256-tip Alpha and Beta spirals

Four balanced synthetic clades (64 tips each) wind through 1,080° in Alpha (left) and Beta (right) spiral modes; hiding labels emphasizes inter-turn spacing.

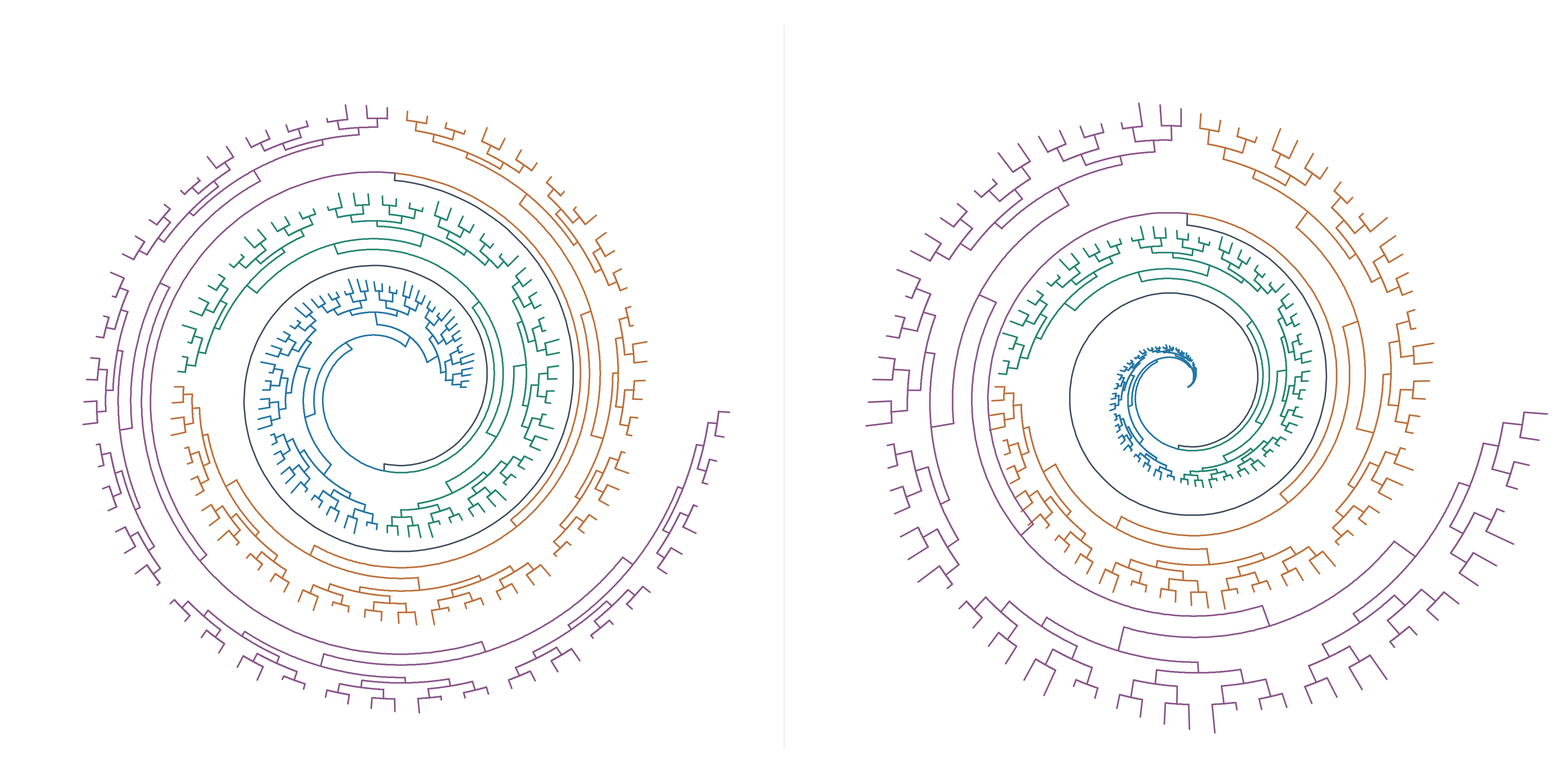

**Supp. Fig. S34. Paired Alpha and Beta spiral phylograms (256 tips).** Dark gray backbone branches connect the four colored clades across three spiral turns with identical illustrative branch lengths in Alpha (left) and Beta (right) modes, matching Figure 4b.

### Four spiral layouts on one tree

Columns compare Alpha (left) and Beta (right); rows compare phylograms (top) and cladograms (bottom) over 720°.

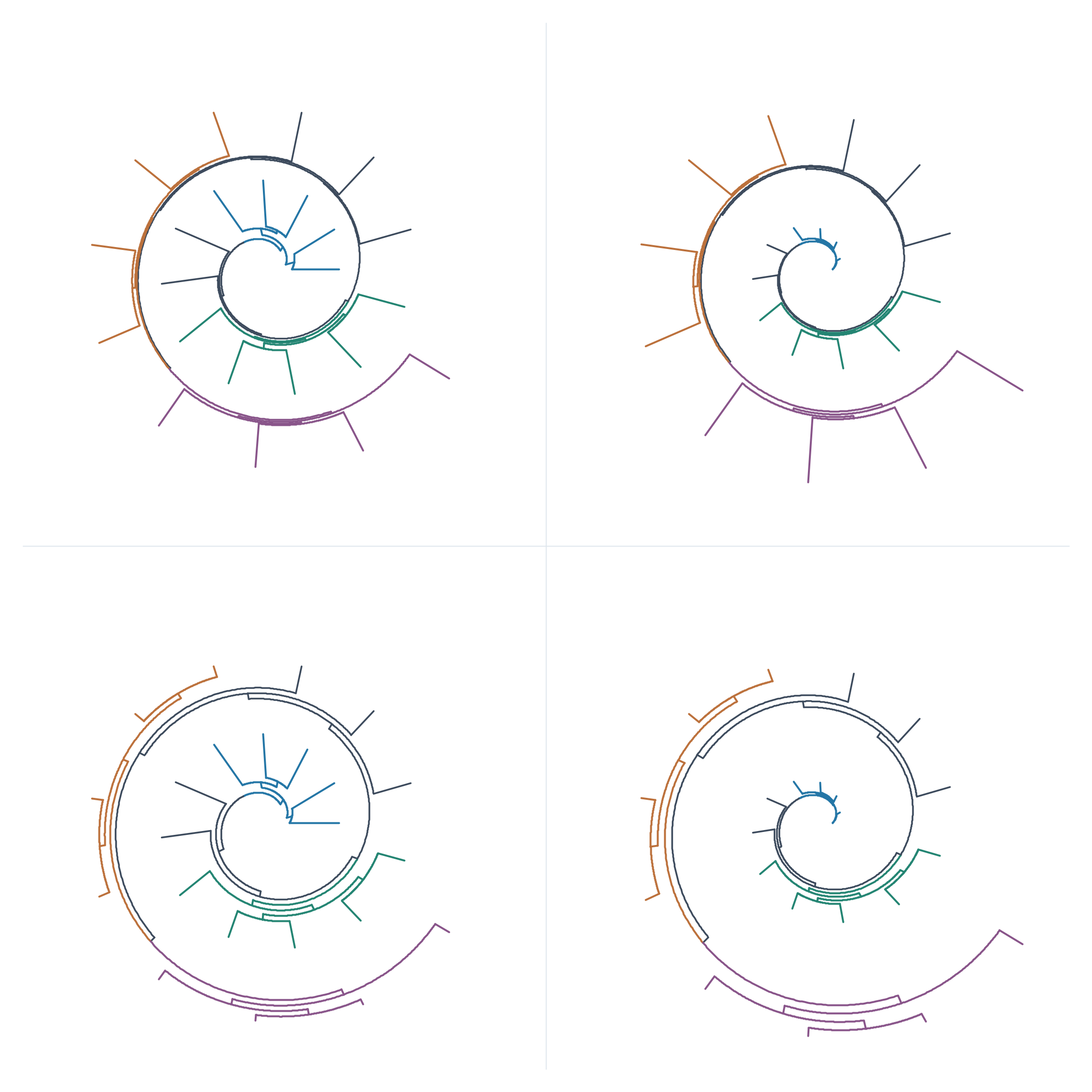

**Supp. Fig. S35. Spiral views of 23 bird orders.** Original DNA-hybridization branch lengths from ape::bird.orders (Sibley and Ahlquist 1990). Beta screen distances vary with angle and do not form a uniform Euclidean scale.

### MTV-GUI | Slanted cladogram

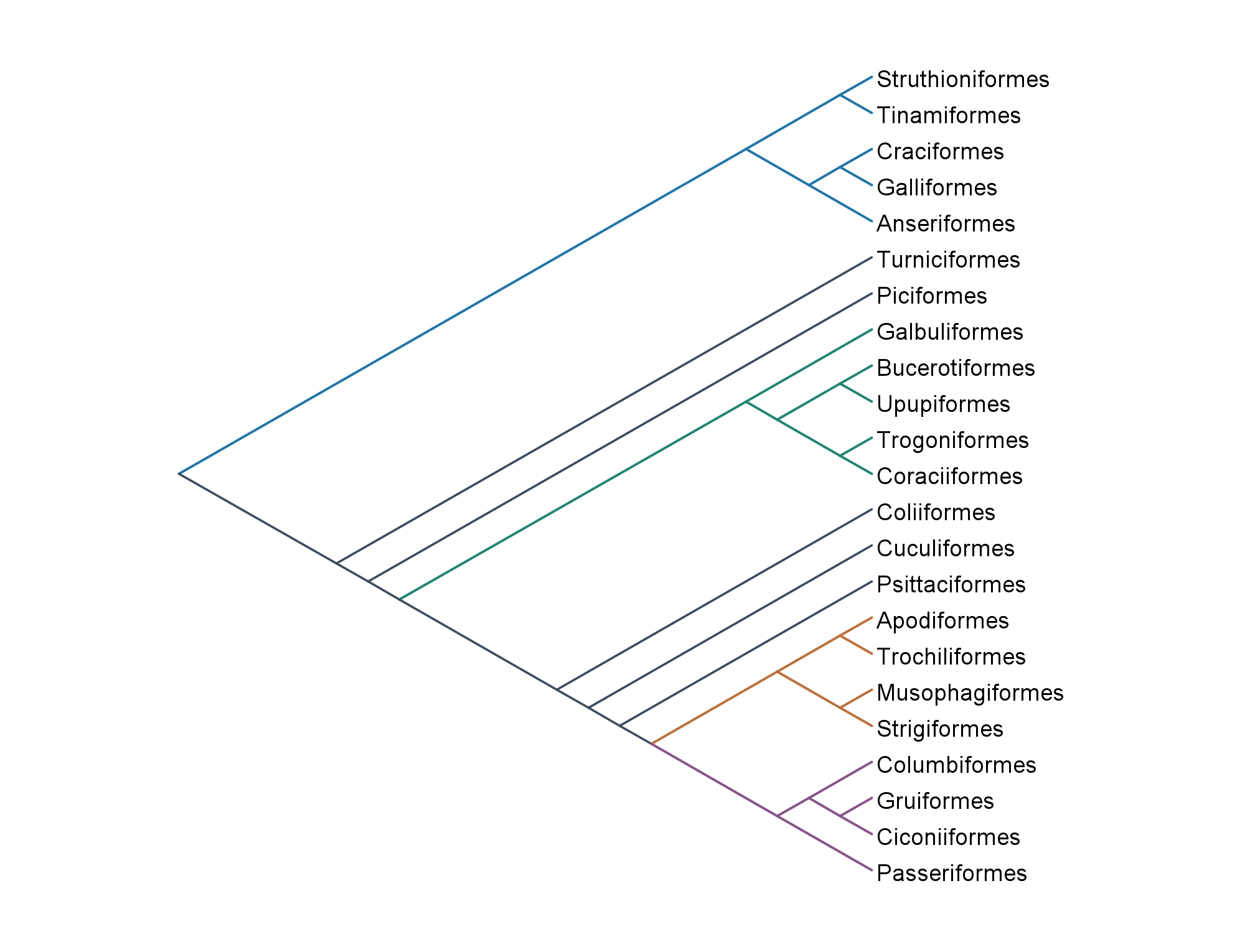

**Supp. Fig. S36. Diagonal slant cladogram.** Oblique branches connect internal nodes to a shared vertical tip baseline, emphasizing sister-group hierarchy.

### MTV-GUI | Unrooted equal-angle layouts

In S37–S42, phylograms encode demonstration branch lengths while cladograms show topology alone.

| 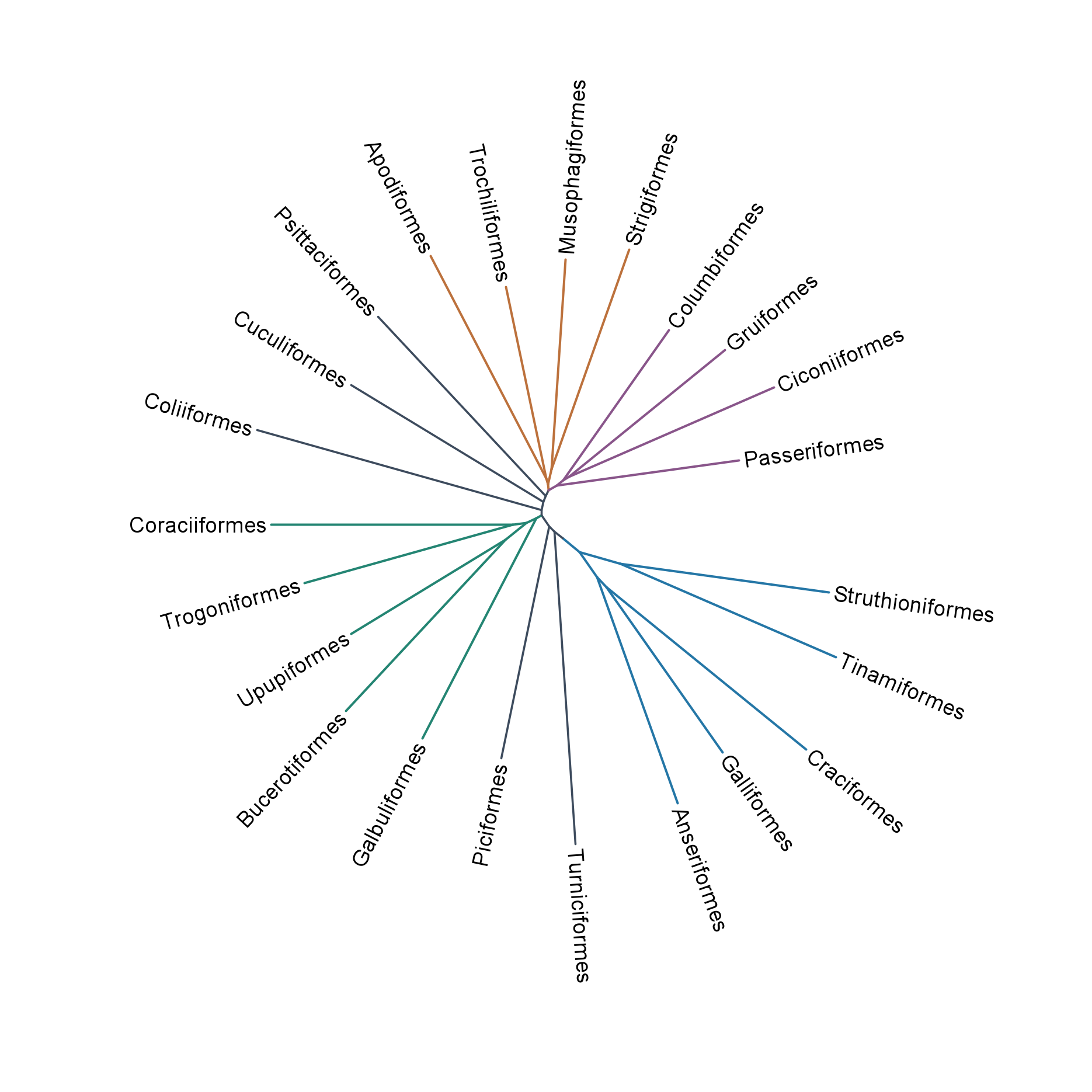 | 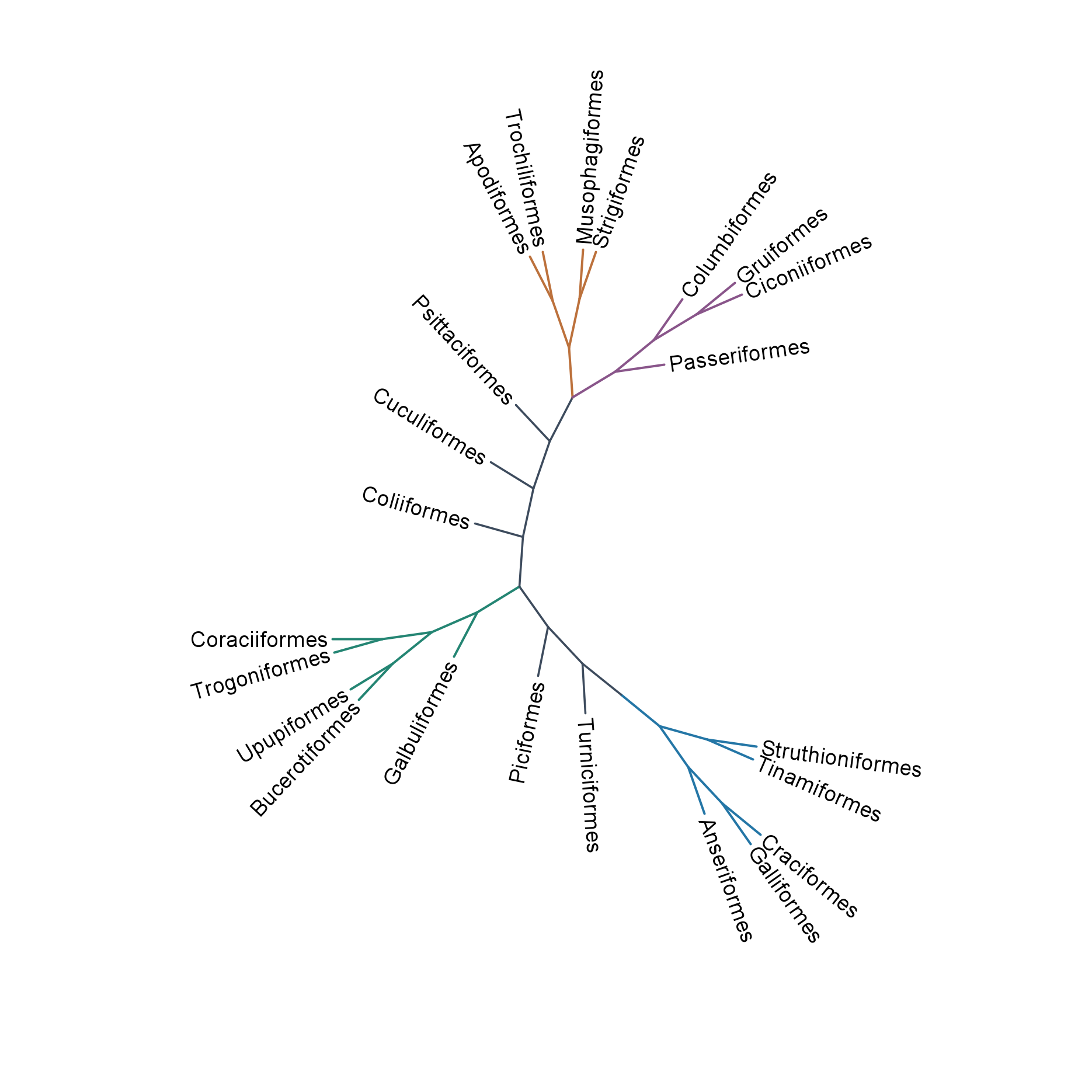 |
| --- | --- |
| **Supp. Fig. S37. Equal-angle phylogram.** Distributes angular wedges proportionally to clade size while preserving branch lengths. | **Supp. Fig. S38. Equal-angle cladogram.** Shows the same angular layout without branch-length scaling. |

### MTV-GUI | Unrooted equal-daylight layouts

Equal-daylight optimization redistributes open angular sectors between adjacent subtrees.

| 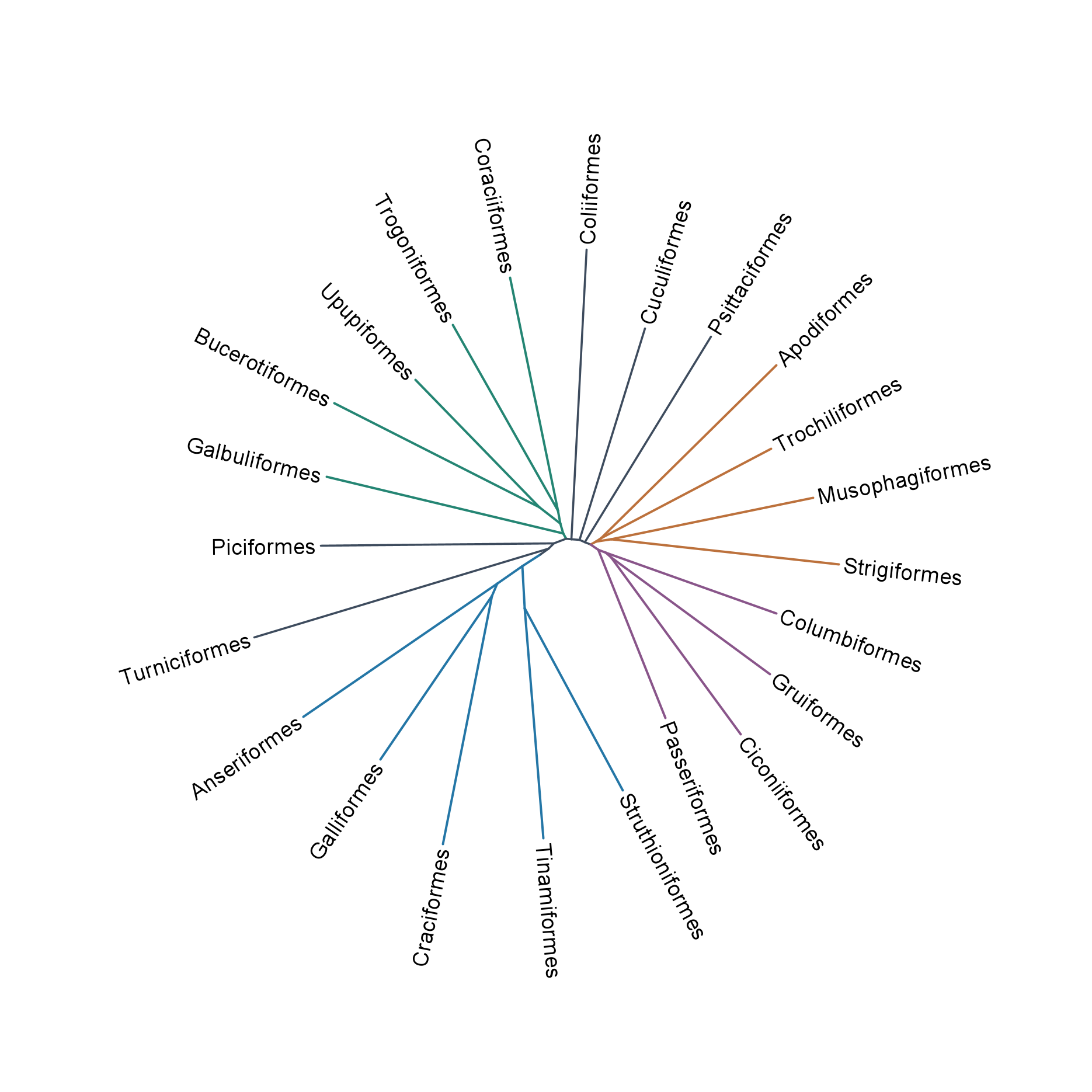 | 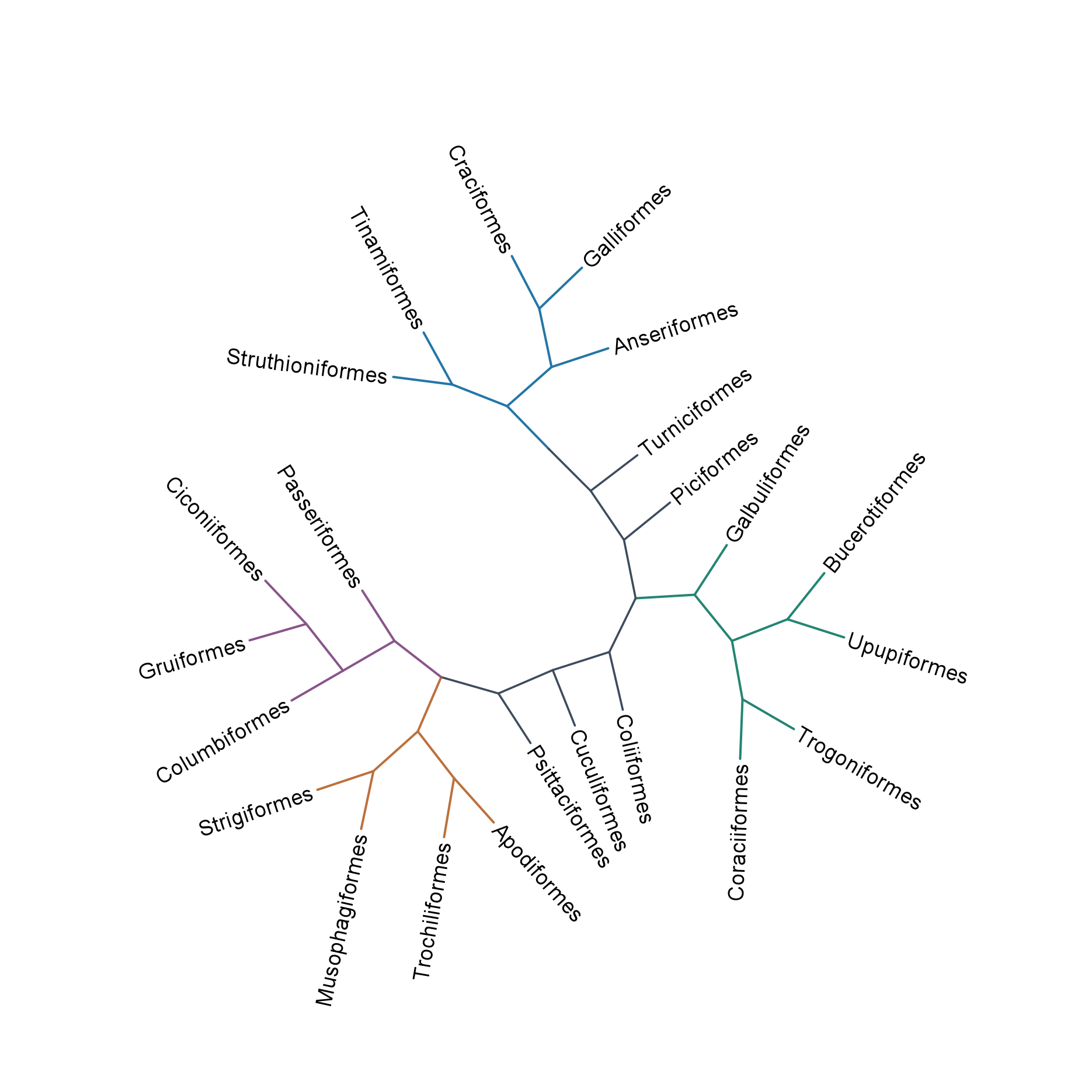 |
| --- | --- |
| **Supp. Fig. S39. Equal-daylight phylogram.** Relative branch lengths stay clear within each colored clade. | **Supp. Fig. S40. Equal-daylight cladogram.** Topological version highlighting balanced sector separation. |

### MTV-GUI | Unrooted N-body layouts

Force-directed N-body refinement untangles dense internal subtrees in the plane.

| 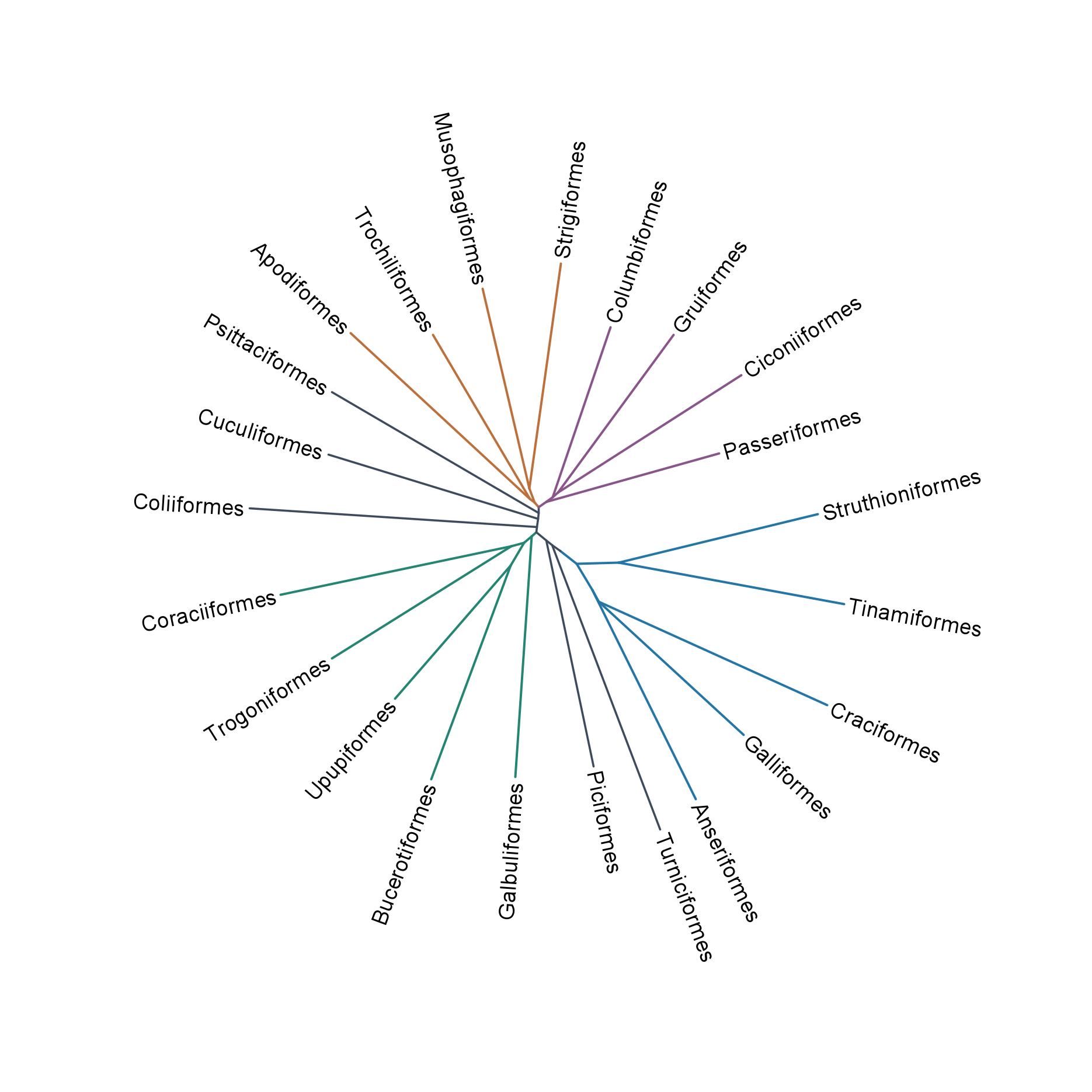 | 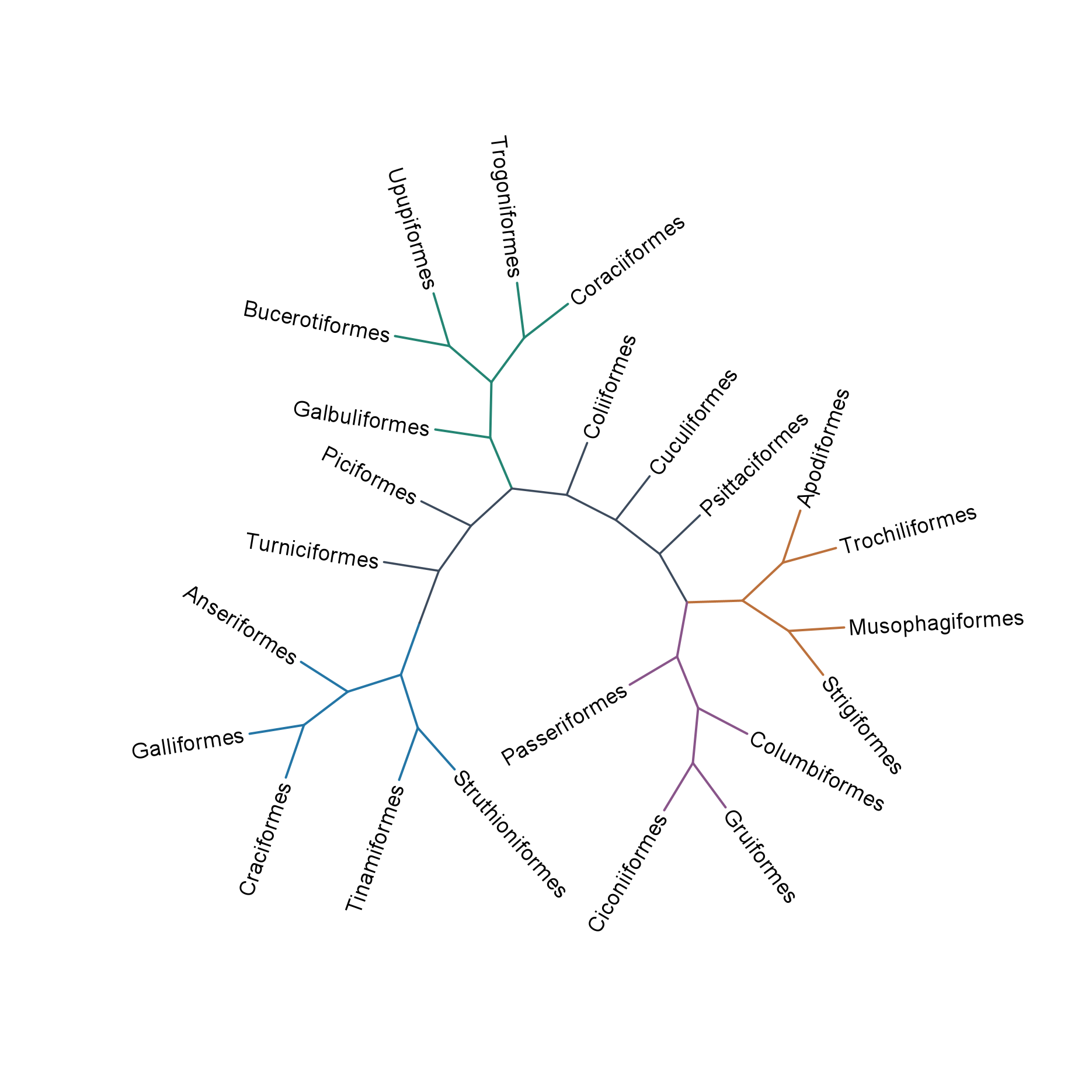 |
| --- | --- |
| **Supp. Fig. S41. N-body phylogram.** Preserves branch lengths from the 23-order demonstration tree. | **Supp. Fig. S42. N-body cladogram.** Topological N-body arrangement without branch-length encoding. |

### MTV-yytree | Rectangular multitrack layouts

In S43–S52, the inner strip marks clade identity and the outer blue-gray strip encodes terminal branch length on a shared scale.

| 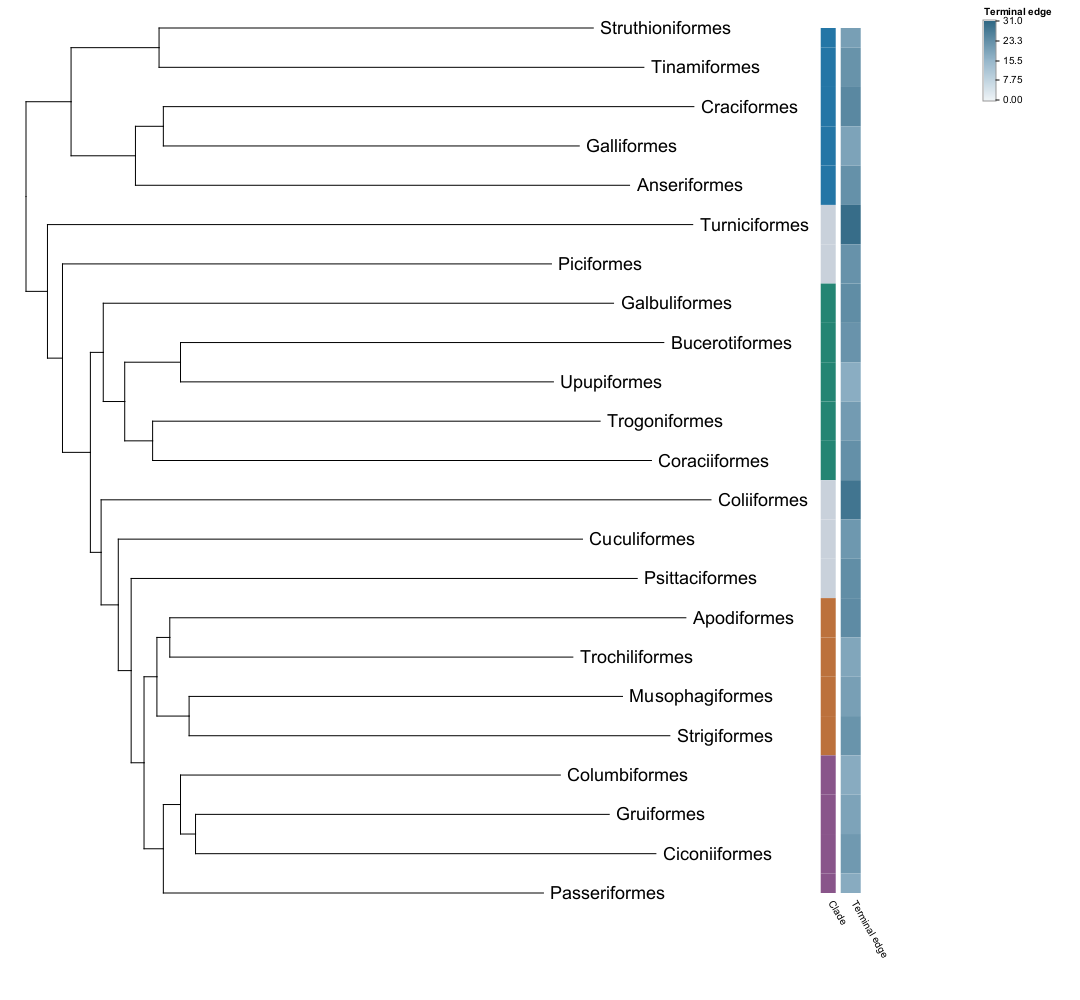 | 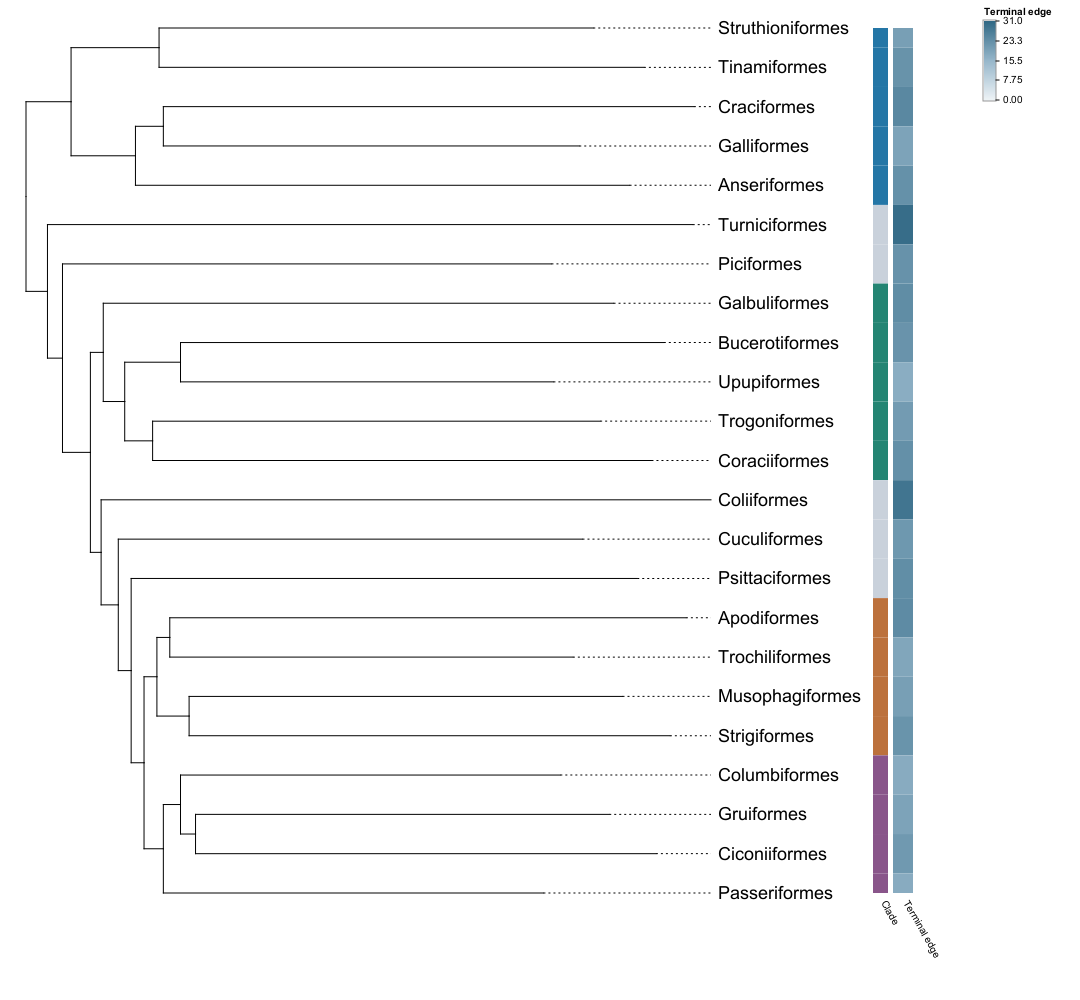 |
| --- | --- |
| **Supp. Fig. S43. Rectangular layout (rect).** Tip-matched categorical and quantitative strips align with the 23 bird orders. | **Supp. Fig. S44. Aligned rectangular layout (rect_align).** Dashed guides join branch endpoints to an aligned label column without altering row order. |

### MTV-yytree | Circular multitrack layouts

Each radial sector links a bird order to concentric categorical and quantitative tracks.

| 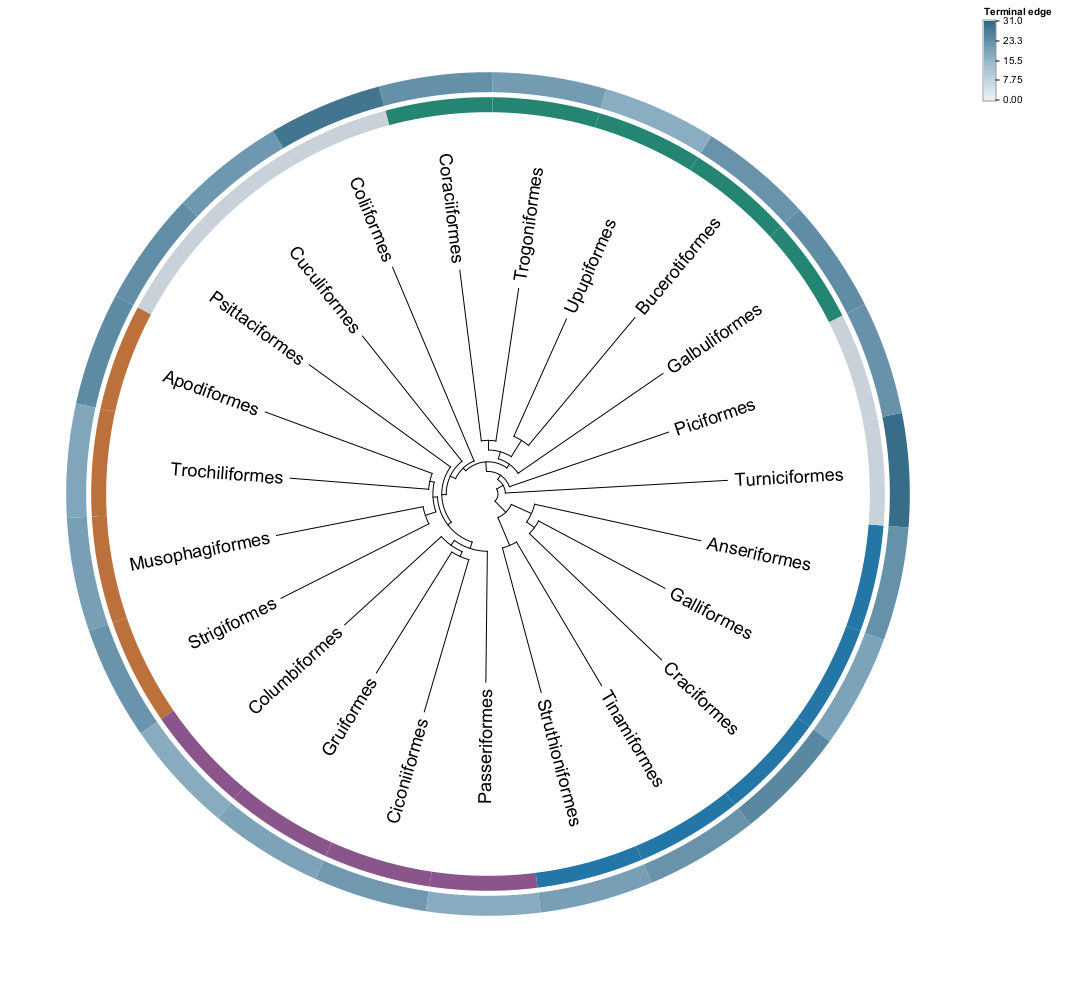 | 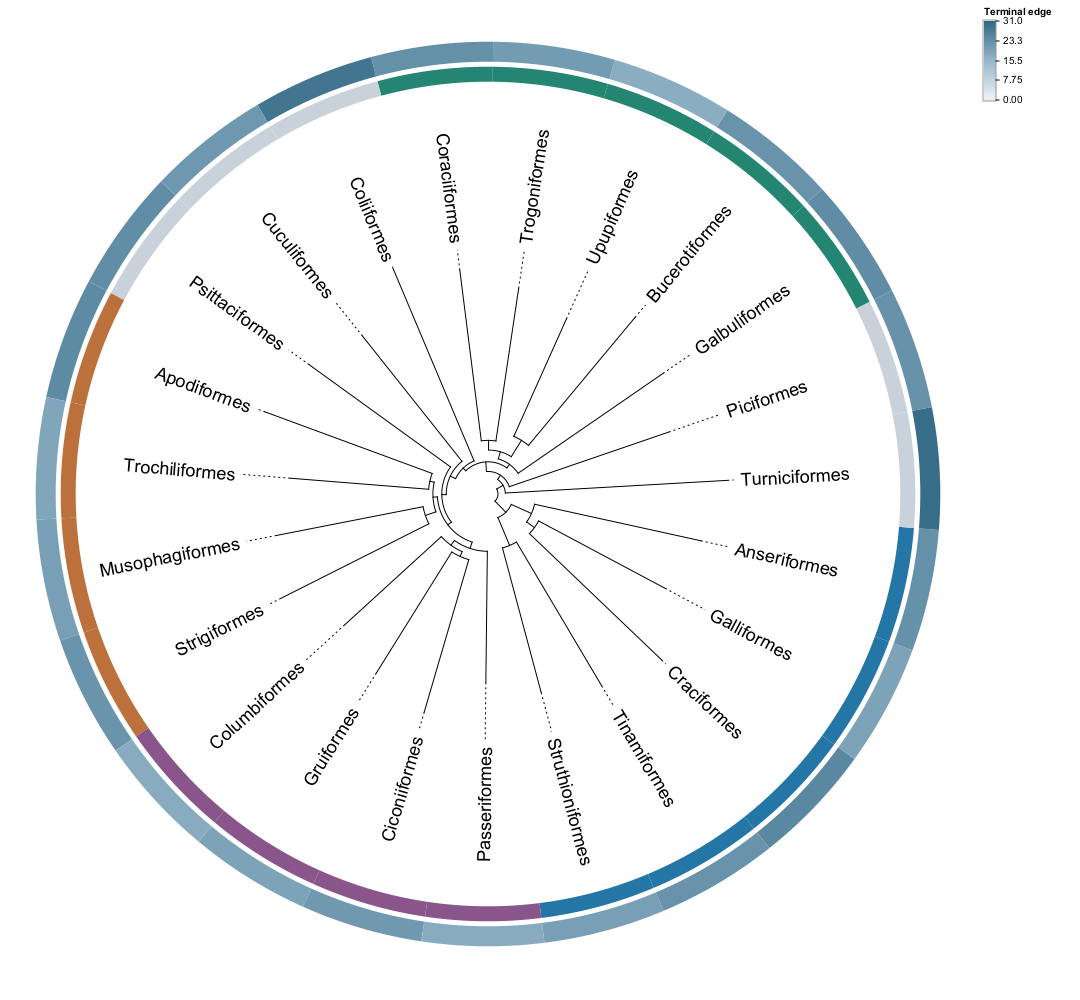 |
| --- | --- |
| **Supp. Fig. S45. Circular layout (circ).** Clade and quantitative strips form two outer concentric rings. | **Supp. Fig. S46. Aligned circular layout (circ_align).** Dashed extensions align all branch tips to the shared inner track radius. |

### MTV-yytree | Arch multitrack layouts

Annotation tracks wrap continuously along both vertical flanks and the curved crown.

| 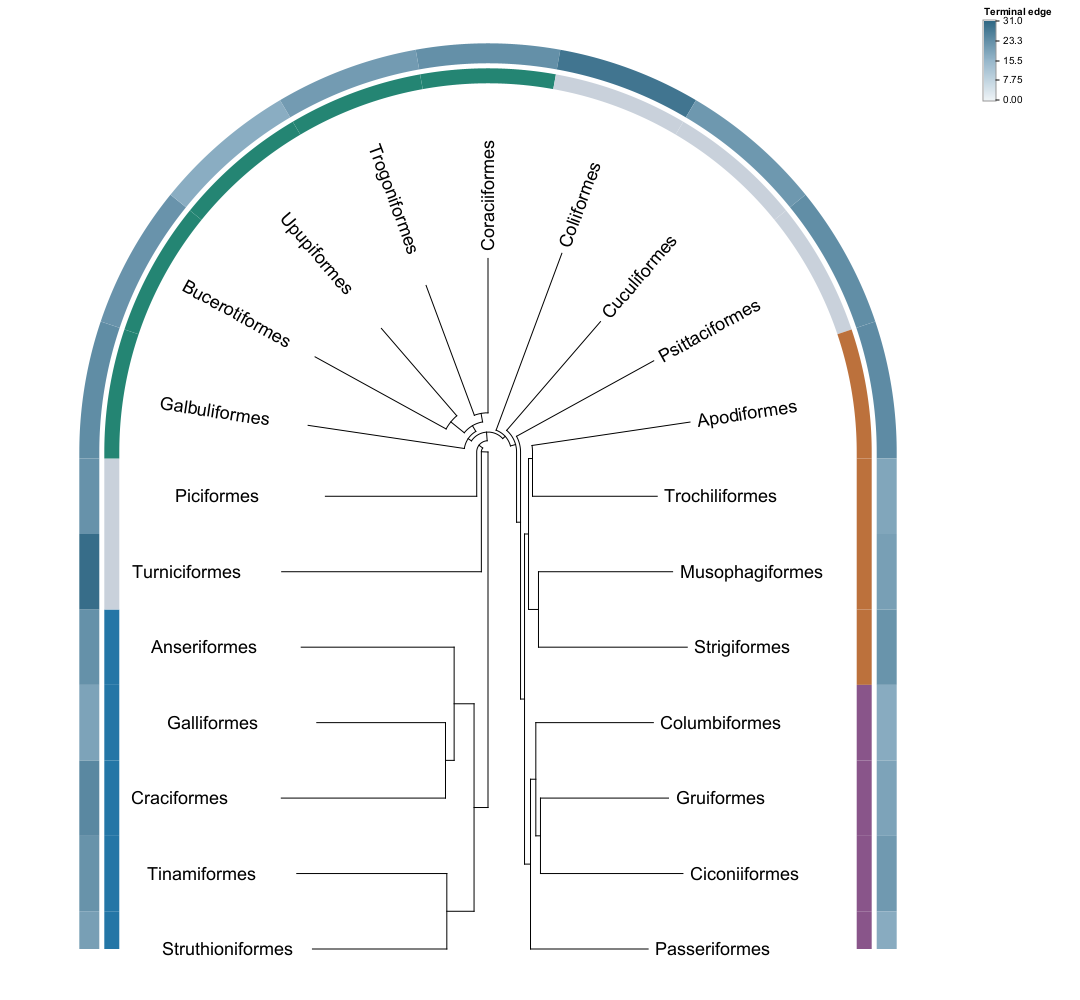 | 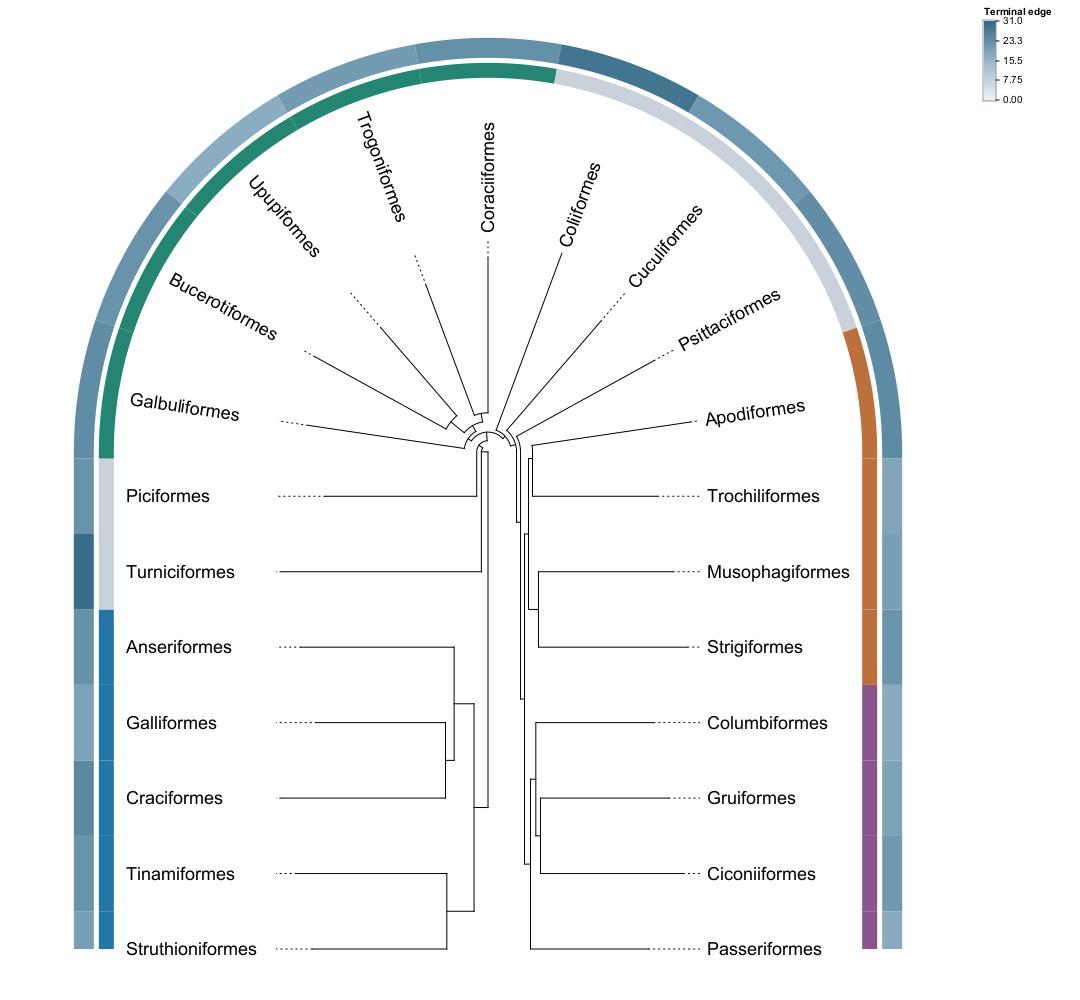 |
| --- | --- |
| **Supp. Fig. S47. Arch layout (arch).** Branch tips retain their true radial offsets inside the half-stadium contour. | **Supp. Fig. S48. Aligned arch layout (arch_align).** Dashed guides align tips along both straight flanks and the semicircular crown. |

### MTV-yytree | Rightward and downward slant layouts

The slant layout rotates branches, labels, tracks, and headers in 90° increments while keeping text upright.

| 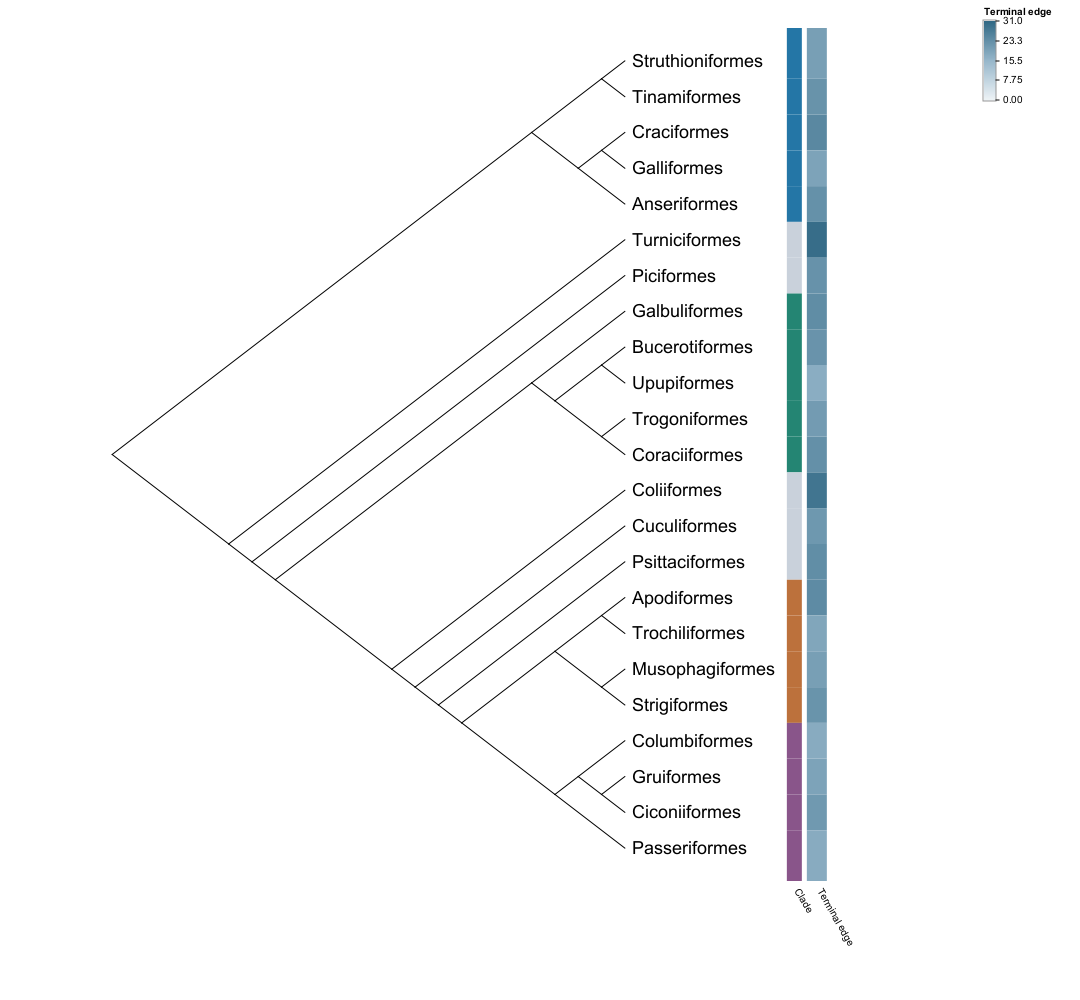 | 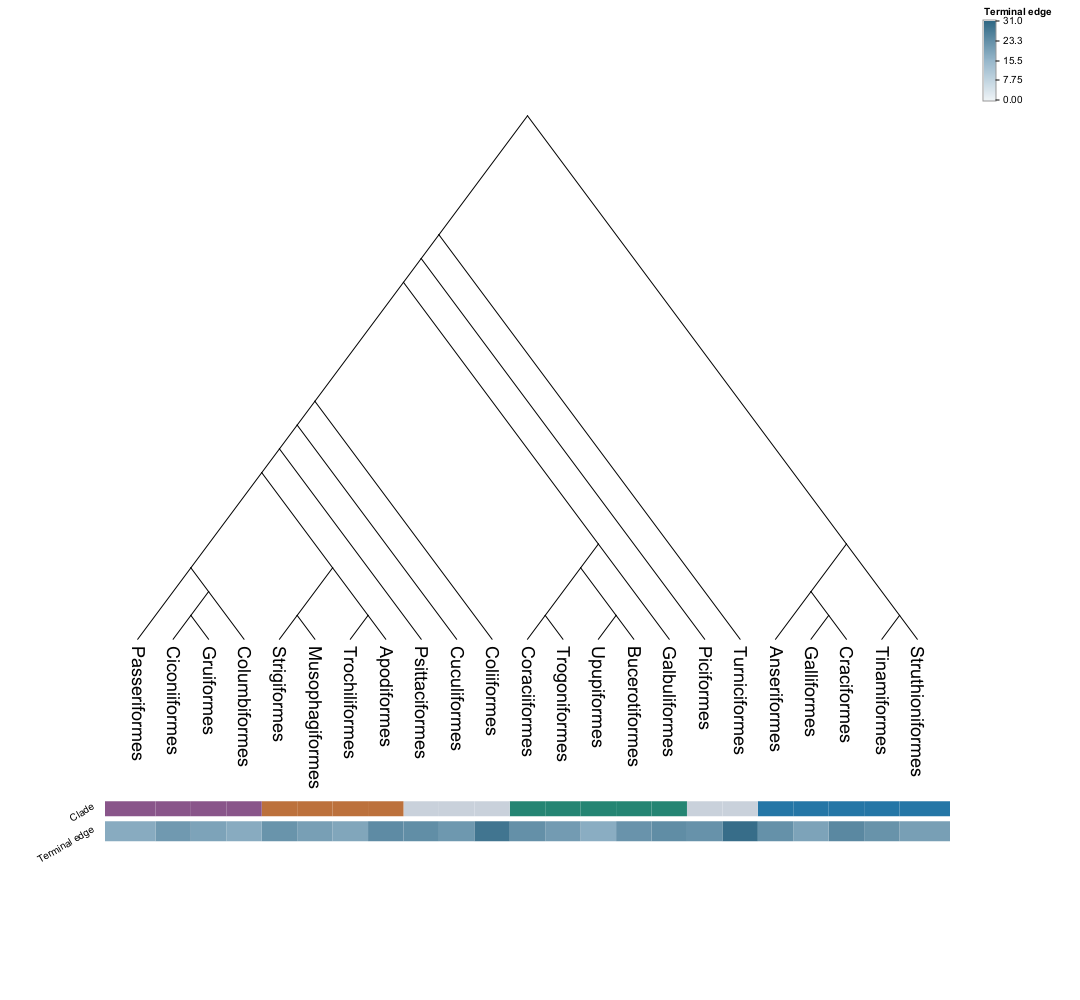 |
| --- | --- |
| **Supp. Fig. S49. Rightward slant (default).** Default orientation placing both tracks to the right of tip labels. | **Supp. Fig. S50. Downward slant (90°).** Tracks run horizontally beneath vertically oriented readable labels. |

### MTV-yytree | Leftward and upward slant layouts

Completing all four orientations of the rotatable slant layout.

| 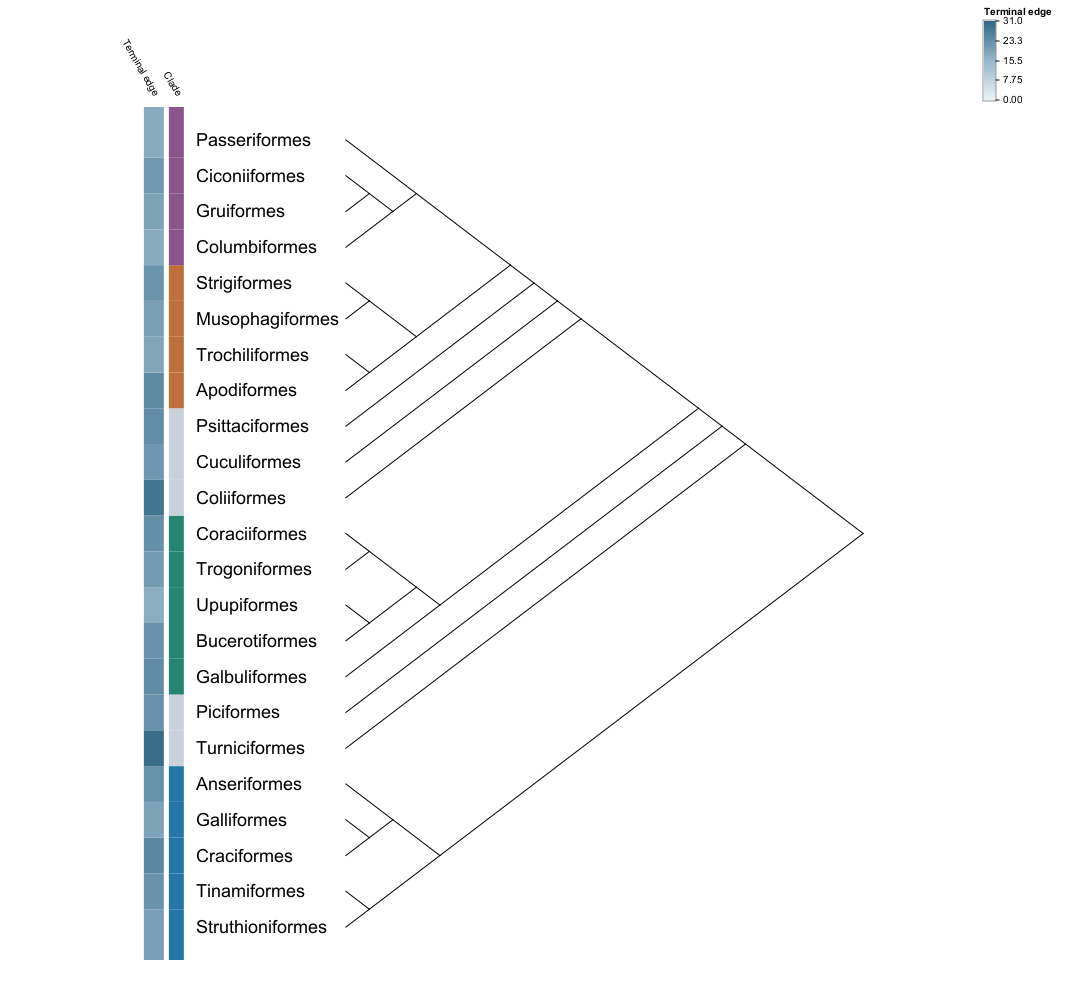 | 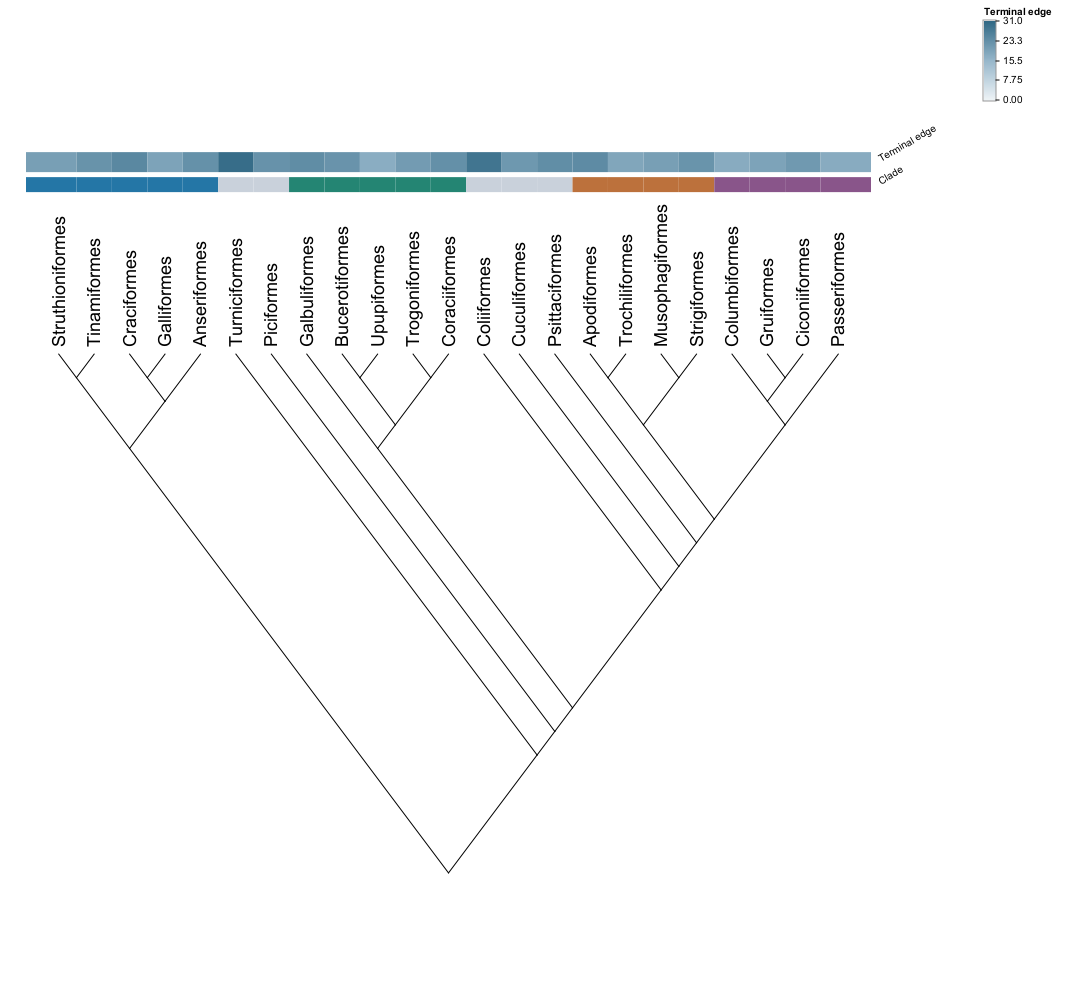 |
| --- | --- |
| **Supp. Fig. S51. Leftward slant (180°).** Branches grow leftward with tracks positioned on the left. | **Supp. Fig. S52. Upward slant (270°).** Branches grow upward with horizontal tracks stacked above upright labels. |

### Human cytochrome P450 proteins in an aligned arch

CYP51A1-rooted BioNJ display tree of 57 human CYP proteins with three categorical tracks (clan, subcellular localization, substrate) and eight GTEx v10 expression tracks (as in Figure 6).

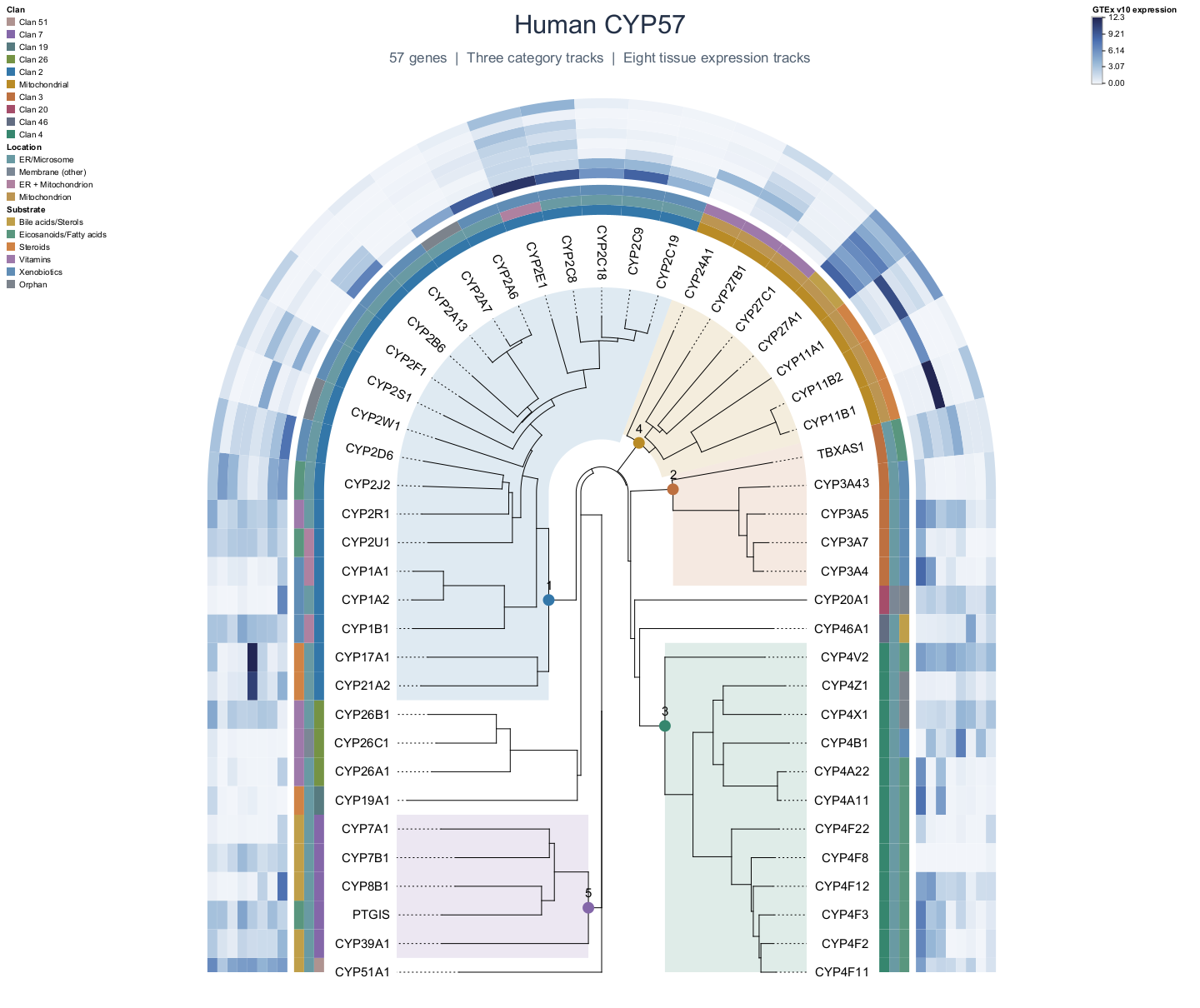

**Supp. Fig. S53. Eleven tracks on the aligned CYP57 arch.** Numbered dots 1–5 mark MRCAs of the five largest monophyletic clades (≥5 members): Clan 2 (21 tips), Clan 3 (5), Clan 4 (12), the mitochondrial clade (7), and Clan 7 (5). Outer tracks display log₂(median TPM + 1) across liver, small intestine, kidney cortex, adrenal gland, lung, brain cortex, heart left ventricle, and testis on a shared 0–12.2845 scale.

### Tip alignment at the arch shoulder

Enlarged views where the right vertical flank of the CYP57 tree transitions into the semicircular crown.

| 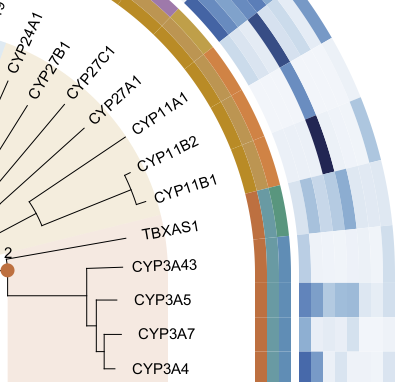 | 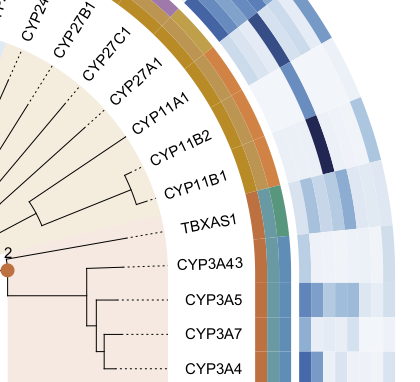 |
| --- | --- |
| **Supp. Fig. S54. Unaligned endpoints (arch).** Gaps between solid branch ends and tip labels vary across the bend. | **Supp. Fig. S55. Aligned endpoints (arch_align).** Dashed guides connect each branch end to a continuous exterior contour along both straight and curved segments. |

### Human cytochrome P450 proteins in aligned rectangular rows

Full-page view of the 57 proteins and 11 tracks from Figure 6 and S53 rendered with a blue–white–red diverging expression palette.

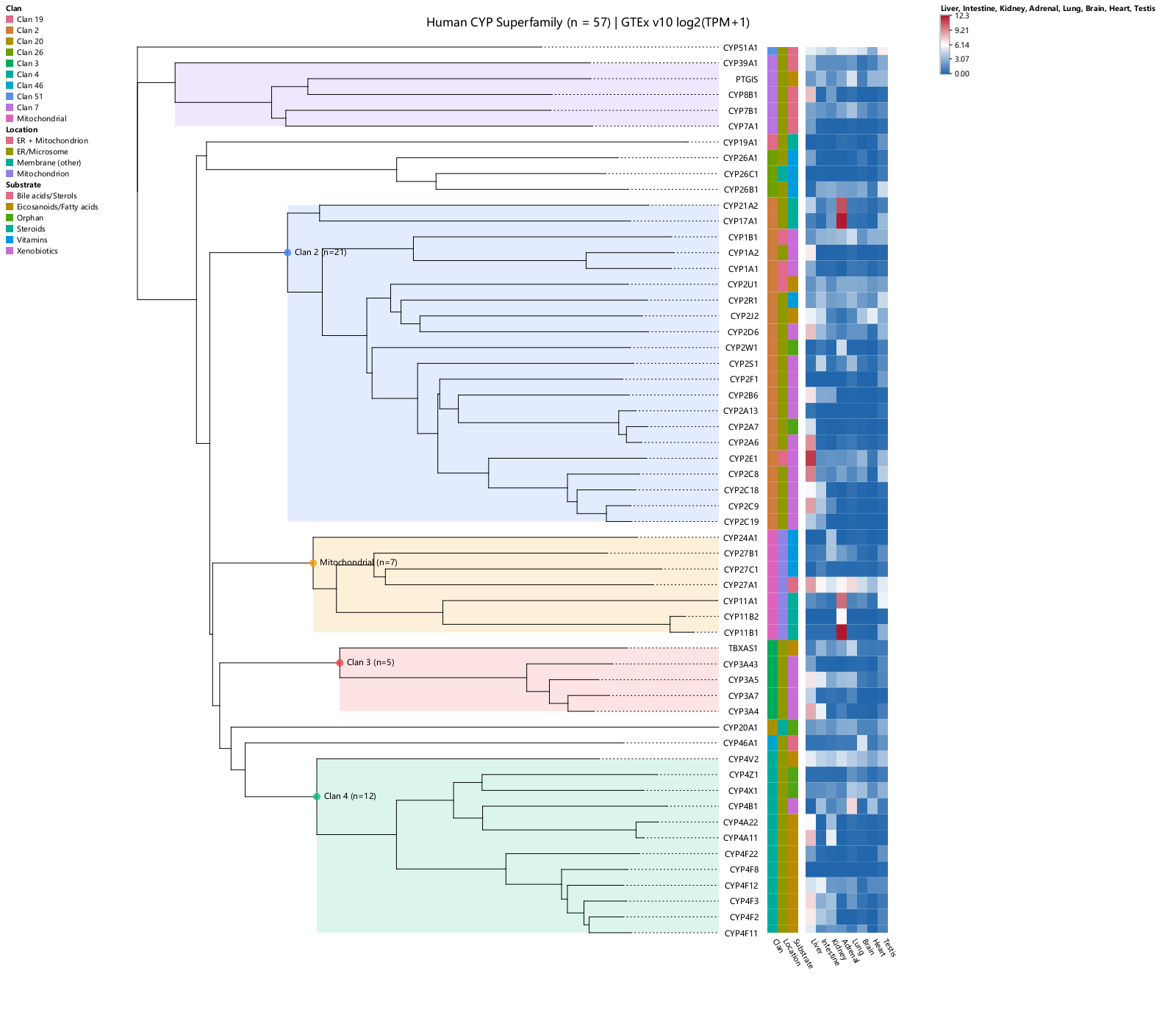

**Supp. Fig. S56. Aligned rectangular CYP57 tree.** Five shaded monophyletic clades and 11 aligned tracks follow the exact protein and tissue order of Figure 6 and S53.

### Human cytochrome P450 proteins in aligned circular rings

Concentric circular rendering of the same 57 proteins and 11 tracks using the diverging palette from S56.

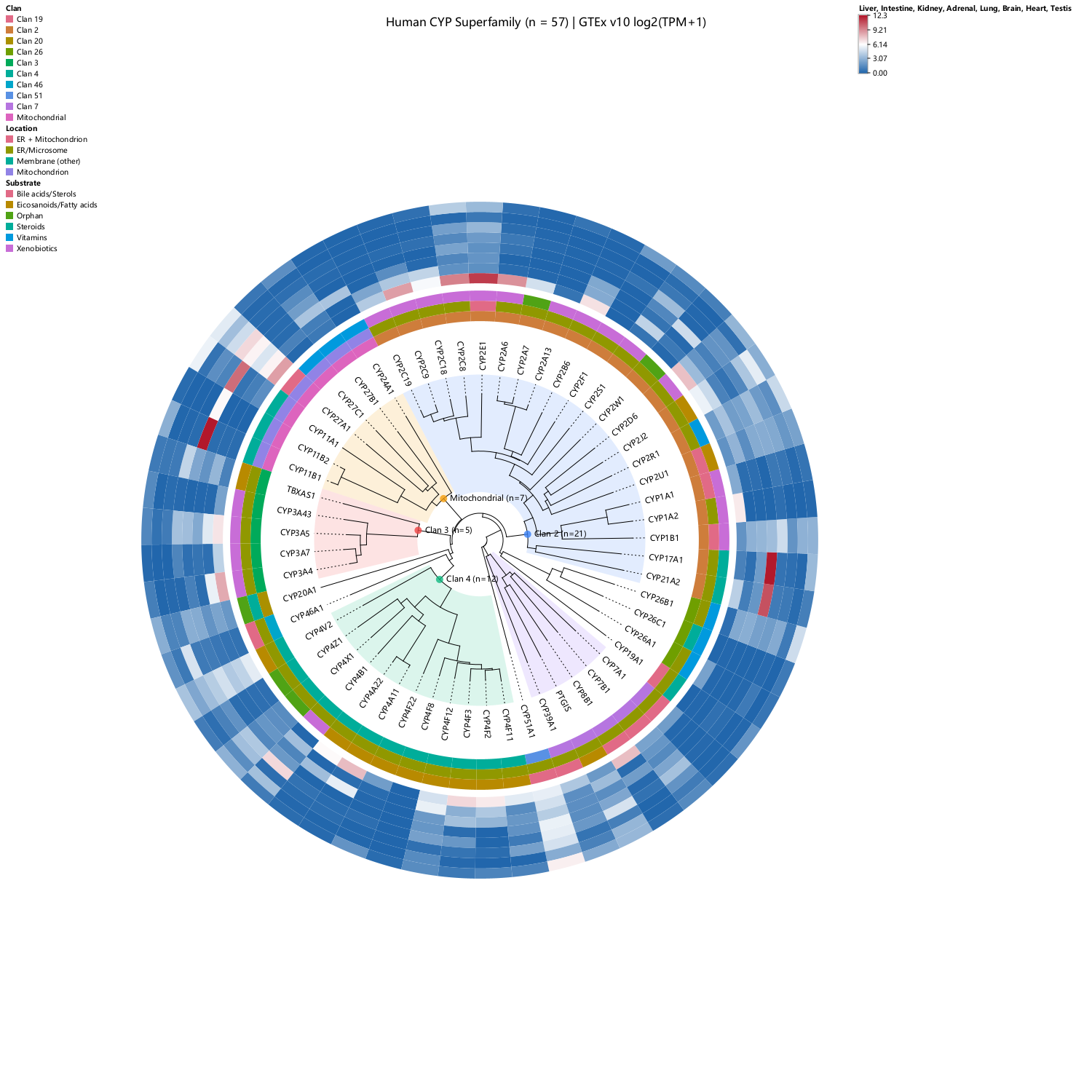

**Supp. Fig. S57. Aligned circular CYP57 tree.** Five shaded clade sectors align radially through clan, subcellular localization, and substrate rings to the eight GTEx tissue rings.

**Supplementary Table S1. Fixed tasks across nine workflows**

On 21 December 2026 we reran the nine workflows or retried access where blocked. MTV was a development build revised after the first test. We also sought better public routes for the other tools. Each row and task pair identifies an evidence record, for example R2T3.

| **ID** | **Workflow and version** | **T1** | **T2** | **T3** | **T4** |
| --- | --- | --- | --- | --- | --- |
| **R1** | MTV-yytree / GUI 0.1.0 dev (21 Dec) | 11/11 | 3/3 | 3·3·3 | 4/4 |
| **R2** | ggtree stack* 4.0.1 + Extra 1.20.1 | 11/11 | 3/3 | 3·3·3 | 4/4 |
| **R3** | FigTree 1.4.4 | P | P | P | 3/4 |
| **R4** | TreeViewer† 2.2.0 / CLI 1.3.1 | 11/11 | P | P | 4/4 |
| **R5** | iTOL web / guest | 11/11 | P | P | 3/4 |
| **R6** | Heat-tree 0.3.1 | P | P | P | NE |
| **R7** | Evolview v3 web / guest | B | B | B | B |
| **R8** | tvBOT† 2.6.1 / web | 11/11 | P | P | NE |
| **R9** | ETE 4 / TreeProfiler 4.4.0 / 2.0.4 | 11/11 | P | P | 4/4 |

**Reading the matrix**

T1 counts complete tracks. All 57 leaves must match within each track. T2 counts fresh sessions restoring the baseline and all three marks. T3 lists retained marks after a data update, a circular layout and a portrait canvas, in that order. T4 counts four checks on the same exported tree. Both 3/4 results failed the target-length check.

P denotes a verified subtask with an incomplete baseline. NE indicates that the available output could not establish the endpoint. B indicates that access prevented testing. No unavailable result was scored as zero. No product-wide absence was inferred. These technical repeats do not estimate user effort or success rates.

**Scope and audit trail**

* R2 combines ggtree 4.0.1, ggtreeExtra 1.20.1, ggplot2 4.0.1, ggforce 0.6.0 for the curve and ape 5.8-1 for tree editing. † R4 and R8 use text columns for T1. The main table reports workflows with named dependencies. Custom C# modules and externally pre-edited inputs are separate controls. See Table S4 for alternatives and the evidence index for the 36 test records.

**Supplementary Table S2. Annotation and replay checks**

T1 used 171 categorical and 456 expression values. We matched colours to each scale (iTOL tolerance of three 8-bit levels per channel) or read aligned text values by leaf and column. MTV, ggtree, iTOL and ETE also displayed two clade highlights, two MRCA labels and legends. These decorations were assessed separately from the track count.

| **ID** | **Observed output and limitations** |
| --- | --- |
| **R1** | The editor received a text object and simulated arrow and Bézier gestures. Generated R commands reproduced the original 1,600 × 1,400 raster in all three sessions. |
| **R2** | The RDS object combined a centred plot tag, a segment with an arrowhead and a ggforce curve. Three fresh processes reproduced the reference raster exactly. |
| **R3–R4** | FigTree reproduced the colour and label view three times. TreeViewer matched 627 values using native Labels and separately restored a text element three times. |
| **R5** | The iTOL SVG matched all 627 cells. The update changed three. A guest export contained review text and two paths. We did not verify a saved three-mark project. |
| **R6–R8** | Heat-tree reproduced tip colours. Evolview guest access showed abnormal recovery messages. tvBOT recovered all 627 text values from JSON in three fresh contexts. |
| **R9** | Three ETE 4 script runs reproduced the annotated SVG exactly, without free marks. TreeProfiler separately annotated 113 nodes including all 57 leaves. |

**Position error in logical pixels**

| **Workflow** | **Change** | **Text** | **Arrow** | **Curve** | **Retained** |
| --- | --- | --- | --- | --- | --- |
| **MTV** | Circular | <0.01 | <0.01 | <0.01 | 3/3 |
| **MTV** | Portrait | <0.01 | <0.01 | <0.01 | 3/3 |
| **MTV fixed** | Circular | <0.01 | 566.40 | 517.71 | 1/3 |
| **MTV fixed** | Portrait | <0.01 | 78.08 | 4.85 | 1/3 |
| **ggtree stack** | Circular | 0 | <0.01 | <0.01 | 3/3 |
| **ggtree stack** | Portrait | 0 | <0.01 | <0.01 | 3/3 |

MTV fixed denotes the prior build with canvas coordinates alone. All three marks survived the data update. The new MTV SVGs had a maximum error below 0.0001 px. The changed cells were Liver for CYP1A1 and CYP2E1 and Brain for CYP46A1. The remaining 453 cells were unchanged. The one-pixel criterion used relative canvas text, an arrow at CYP46A1 and the curve at the Clan 2 MRCA. For R2 we checked the first tag glyph and the two endpoints in SVG, including the circular view.

**Supplementary Table S3. Tree editing and extensions**

The reference excluded Ciconiiformes from 23 tips. An independent Biopython parser checked the rooted descendant sets and non-target branch lengths, the Tinamiformes length, Newick readability and a one-to-one join to group labels. Consecutive edges with identical descendant sets were summed to handle unary nodes. All routes used the same numerical tolerance of 10⁻⁸. The prior drag met the original one-pixel criterion (0.017722 units) but failed this numerical criterion.

| **Route** | **Tips** | **Length** | **Absolute error** | **Joined** | **Passed** |
| --- | --- | --- | --- | --- | --- |
| **MTV numeric** | 22 | 20.8 | 0 | 22 | 4/4 |
| **MTV drag control** | 22 | 20.807595 | 0.007595 | 22 | 3/4 |
| **FigTree selection** | 22 | 21.8 | 1.0 | 22 | 3/4 |
| **TreeViewer CLI** | 22 | 20.8 | 0 | 22 | 4/4 |
| **iTOL PRUNE** | 22 | 21.8 | 1.0 | 22 | 3/4 |
| **ETE 4 prune** | 22 | 20.8 | 0 | 22 | 4/4 |
| **ape with ggtree¹** | 22 | 20.8 | 0 | 22 | 4/4 |

The MTV driver supplied 20.8 to the creative menu action in three trials. A separate Swing test exercised the real dialog. FigTree exported selected taxa after the Length annotation. The full tree still had 23 tips. iTOL exported a pruned tree with an unchanged terminal length. Neither observation establishes a general editing limit. Heat-tree and tvBOT rendered 23 tips but provided no qualifying edited Newick in these tests. Both also displayed all 22 expected names from an externally edited control. Heat-tree correctly mapped the two groups to distinct colours. The Evolview guest workspace blocked all four tasks.

**Workflows with additional code**

¹ ape 5.8-1 pruned and wrote the tree for R2T4. ggtree rendered the result. We could not establish the same operation with ggtree alone. The branch-length criterion applied equally to GUI edits and script assignments.

**Restoring a missing tip**

A separate 22-tip input kept Tinamiformes at 21.8. A simulated MTV edit restored the 23-tip topology and all 23 joins with a maximum length error of 0.006329. A calibrated TreeViewer script recovered the same topology and joins exactly. Neither procedure measured unaided visual tracing. No comparable restoration was verified for the other routes.

**Supplementary Table S4. Alternative routes and partial tests**

These analyses followed the initial comparison. The same targets and one-pixel threshold applied throughout. The matrix describes the tested workflows. It cannot establish an intrinsic ranking of the tools.

| **R implementation** | **T2** | **T3** | **T4** |
| --- | --- | --- | --- |
| **ggplot2 annotate** | 3/3 | 3·1·2 | NE |
| **Plot tag at 12% of width** | 0/3¹ | 3·1·3 | NE |
| **Plot tag at 50% of width** | 3/3 | 3·2·3 | NE |
| **Centred tag, ggforce and ape** | 3/3 | 3·3·3 | 4/4 |

¹ All three off-centre tag replays differed from the reference in 311 of 2,240,000 pixels. This is a strict raster result. The circular ggplot2 curve gave a warning and missed its target by 41.35 pixels with the centred tag. The ggforce curve used four control points and missed by less than 0.01 pixel. Without ape, the standalone T4 endpoint remains unresolved.

**What the partial tests established**

| **Workflow** | **Verified result and remaining gap** |
| --- | --- |
| **FigTree and Heat-tree** | Each reproduced 627 values across 11 single-field views by vertical leaf order. Concurrent tracks were unverified. Heat-tree used LF line endings after a final-column mismatch with CRLF. |
| **TreeViewer** | Native Labels mapped all 627 text cells. A separate C# module produced colour tracks and restored the marked SVG in three trials after ID normalization. |
| **iTOL** | Three new guest contexts lacked the unsaved Review layer. Account-based saving and calibrated endpoint retention remain untested. |
| **tvBOT** | Three JSON restores, the three-cell update and a portrait rendering preserved the expected values. Free marks remained unverified. |
| **ETE and Heat-tree** | Three ETE SVGs matched byte for byte. Heat-tree reproduced all 57 tip names and colours three times. These checks did not include the free marks. |

The evidence archive contains route-sensitivity.tsv, single-fields.tsv, limited-replays.tsv and the underlying outputs. Technical repetition does not estimate usability or between-user variation.
