## Supplemental File 2 for "Modern Tree View: a script–GUI hybrid workflow with many alternative layouts for interactive phylogenetic and clustering tree visualization"

Supplementary File 2 — Self-transcriptome analysis with MTV-yytree

*Modern Tree View: a script–GUI hybrid workflow with many alternative layouts for interactive phylogenetic and clustering tree visualization*

This standalone supplementary file accompanies the main manuscript and reports the self-transcriptome (0 h vs 6 h) application of MTV-yytree. It continues the figure numbering of Supplementary File 1 (Supp. Figs. S1–S57) and contains Supp. Figs. S58–S67 and Supplementary Table S5. All scripts, intermediate tables, PNG/PDF figure exports, and logs are provided in the self_transcriptome_analysis directory.

**Overview**	Analysis overview and Supplementary Table S5

**S58**	Rectangular layout (rect)

**S59**	Aligned rectangular layout (rect_align)

**S60**	Circular layout (circ)

**S61**	Aligned circular layout (circ_align)

**S62**	Arch layout (arch)

**S63**	Aligned arch layout (arch_align)

**S64**	Slant layout, right orientation

**S65**	Slant layout, down orientation

**S66**	Slant layout, left orientation

**S67**	Slant layout, up orientation

### Analysis overview

#### Data and preprocessing

Analyses used a single input matrix of 57,514 genes × 6 samples (gene_expression_matrix_t2t_0h_6h.txt) comprising three 0 h samples (0h_1A, 0h_2A, 0h_3A) and three 6 h samples (6h_1A, 6h_2A, 6h_3A). Read counts were normalized to counts per million (CPM; count/library size × 10⁶). Genes with mean CPM ≥ 1 were retained (15,285 of 57,514 genes), and the coefficient of variation (CV = SD/mean, n − 1) was computed for each gene from log2(CPM + 1) across the six samples. The top 2,000 genes by CV (range 0.1974–0.8551; median mean CPM 2.186) were selected for clustering.

#### Clustering and heatmap rendering

Pairwise Spearman correlations (ρ) were computed between genes using CPM-normalized counts across the six samples. Distance was defined as d = 1 − ρ and hierarchical clustering used average linkage (hclust, method = “average”; merge heights 0–1.202168). Heatmap cells show row-wise z-scores of log2(CPM + 1) (range −2.0203 to 2.0189) on a shared blue–white–red scale (#2166AC–white–#B2182B; limits ±2.0203). Columns follow the fixed sample order 0h_1A, 0h_2A, 0h_3A, 6h_1A, 6h_2A, 6h_3A. Leaf labels were hidden (leaf_labels(show = FALSE)) because 2,000 leaves are too dense to label. All 10 layout exports—rect, rect_align, circ, circ_align, arch, arch_align, and slant right/down/left/up—retained all 2,000 leaves and were exported as PNG and PDF from the same yytree specification (yytree 0.1.0; R 4.5.2; Java 25).

#### Results and reproducibility

All 10 exports rendered successfully with 2,000 leaves. Because hclust produces an ultrametric tree, aligned and unaligned pairs (rect/rect_align, circ/circ_align, arch/arch_align) yielded identical PNG pixels, while PNG and PDF were both exported separately for every layout. Pairwise Spearman correlations were discrete across the six samples (113 distinct off-diagonal values; median ρ = 0.4286, mean 0.2535, range −1 to 1), so gene clusters should be interpreted with this limited sample-level resolution. Scripts, intermediate tables, figures, logs, and an MD5 manifest are provided in self_transcriptome_analysis/.

**Supplementary Table S5. Summary of the T2T self-transcriptome analysis and layout exports.**

| **Stage** | **Result** |
| --- | --- |
| **Input matrix** | 57,514 genes × 6 samples (three 0 h and three 6 h libraries) |
| **Library sizes** | 19,464,382–36,992,584 reads per sample |
| **CPM filter** | mean CPM ≥ 1; 15,285 genes retained |
| **CV ranking** | top 2,000 genes by CV of log2(CPM + 1); CV 0.1974–0.8551 |
| **Spearman correlation** | median ρ = 0.4286 (mean 0.2535; range −1 to 1; 113 distinct off-diagonal values) |
| **Hierarchical clustering** | d = 1 − ρ; average linkage; merge heights 0–1.202168 |
| **Heatmap scale** | row z-score of log2(CPM + 1); range −2.0203 to 2.0189; shared ±2.0203 blue–white–red scale |
| **Layout exports** | 10 layouts (rect, rect_align, circ, circ_align, arch, arch_align, slant right/down/left/up) × PNG + PDF; 2,000 leaves in every layout |

### S58. Rectangular clustering heatmap (rect)

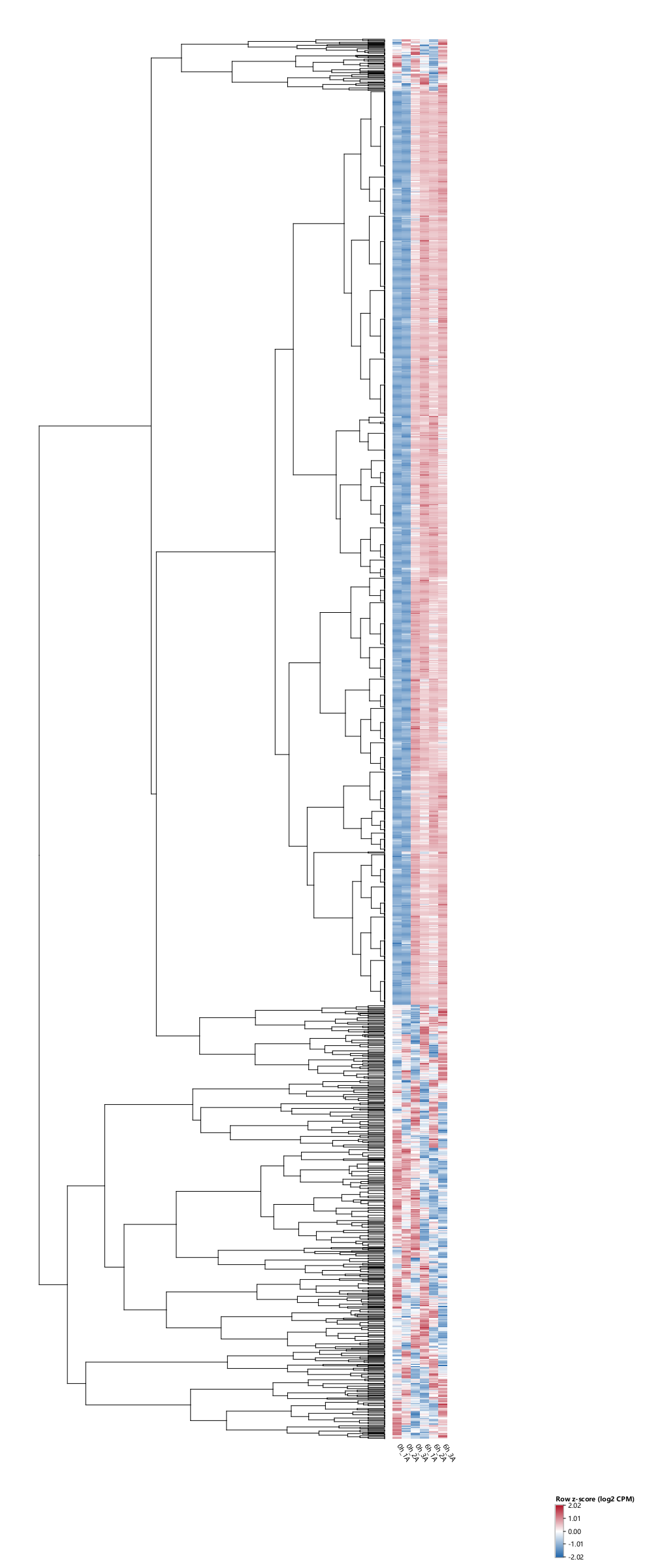

**Supp. Fig. S58. Rectangular clustering heatmap (rect).** Two-thousand-gene clustering heatmap across the six samples (columns: 0h_1A, 0h_2A, 0h_3A, 6h_1A, 6h_2A, 6h_3A) showing row-wise z-scores of log2(CPM + 1) on a shared blue–white–red scale (limits ±2.0203). Canvas: 1,000 × 2,400 logical pixels; 2,000 leaves retained, leaf labels hidden. Average-linkage hclust leaf order across the rows; columns are 0h_1A, 0h_2A, 0h_3A, 6h_1A, 6h_2A, 6h_3A. Cells show row-wise z-scores of log2(CPM + 1) on a shared blue–white–red scale (limits ±2.0203); all 2,000 leaves are retained with leaf labels hidden. Exported as PNG and PDF.

### S59. Aligned rectangular clustering heatmap (rect_align)

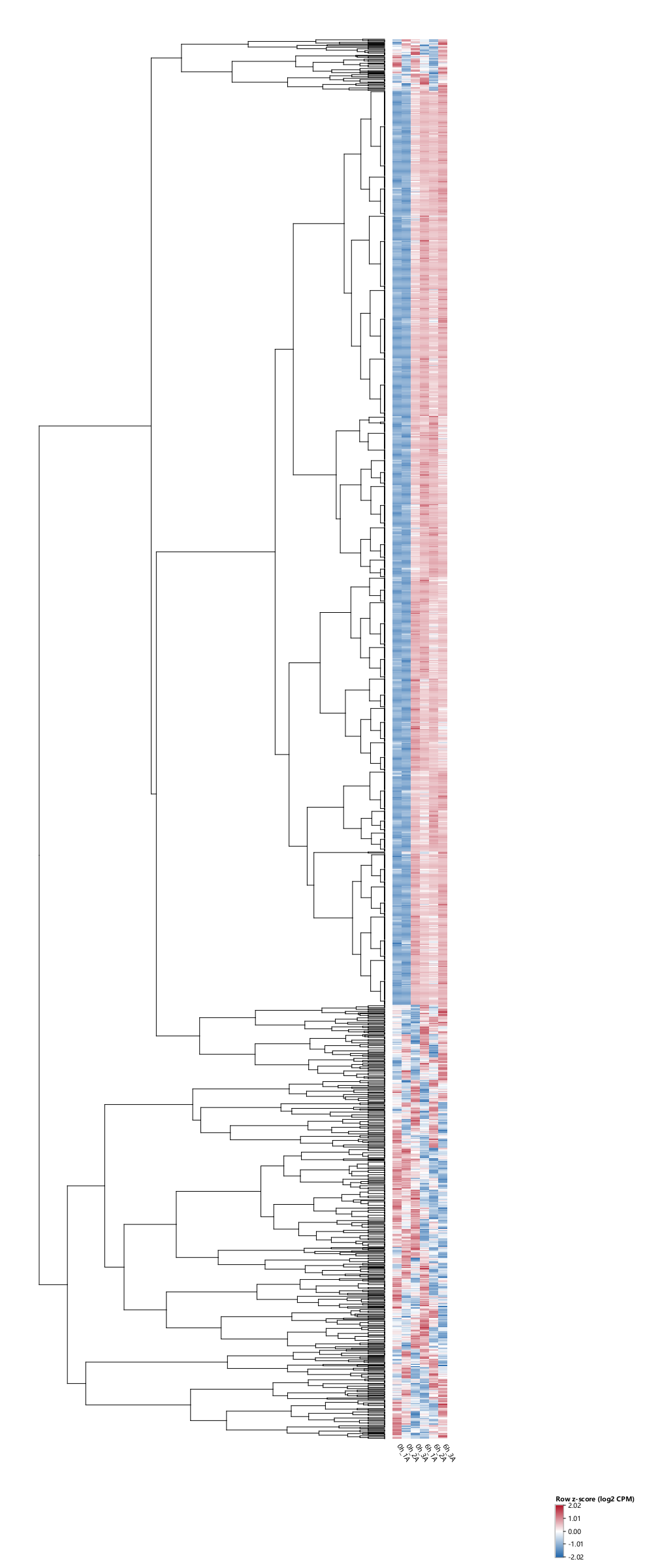

**Supp. Fig. S59. Aligned rectangular clustering heatmap (rect_align).** Two-thousand-gene clustering heatmap across the six samples (columns: 0h_1A, 0h_2A, 0h_3A, 6h_1A, 6h_2A, 6h_3A) showing row-wise z-scores of log2(CPM + 1) on a shared blue–white–red scale (limits ±2.0203). Canvas: 1,000 × 2,400 logical pixels; 2,000 leaves retained, leaf labels hidden. Aligned rectangular export of the same 2,000-gene hclust heatmap and shared ±2.0203 row z-score scale. Because average-linkage hclust yields an ultrametric tree, leaf placement and the PNG raster are identical to S58; the layout is still exported separately as PNG and PDF. Exported as PNG and PDF.

### S60. Circular clustering heatmap (circ)

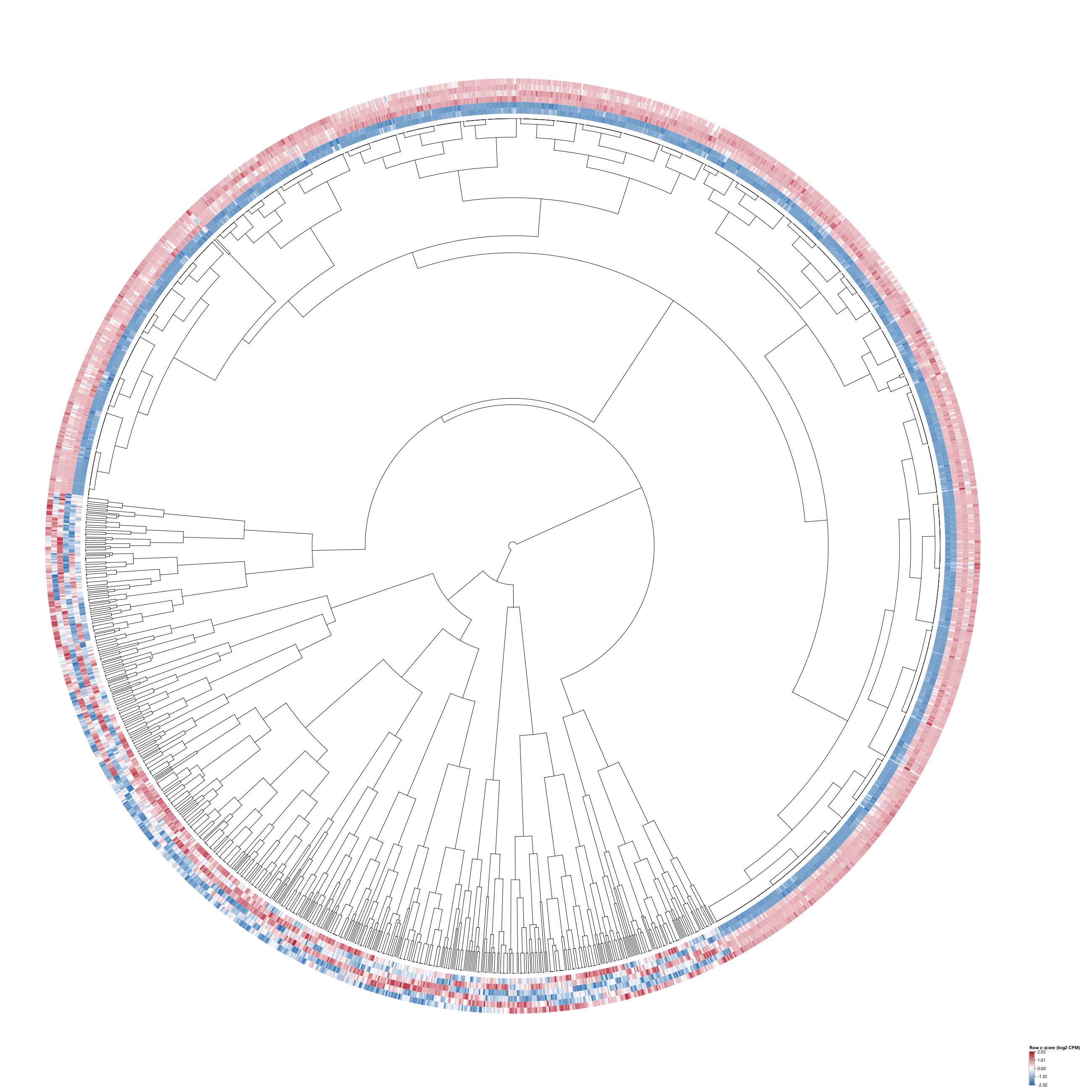

**Supp. Fig. S60. Circular clustering heatmap (circ).** Two-thousand-gene clustering heatmap across the six samples (columns: 0h_1A, 0h_2A, 0h_3A, 6h_1A, 6h_2A, 6h_3A) showing row-wise z-scores of log2(CPM + 1) on a shared blue–white–red scale (limits ±2.0203). Canvas: 2,600 × 2,600 logical pixels; 2,000 leaves retained, leaf labels hidden. Circular export of the same 2,000-gene hclust heatmap with six sample columns and the shared blue–white–red row z-score scale (limits ±2.0203). Leaf labels are hidden; all 2,000 leaves are retained. Exported as PNG and PDF.

### S61. Aligned circular clustering heatmap (circ_align)

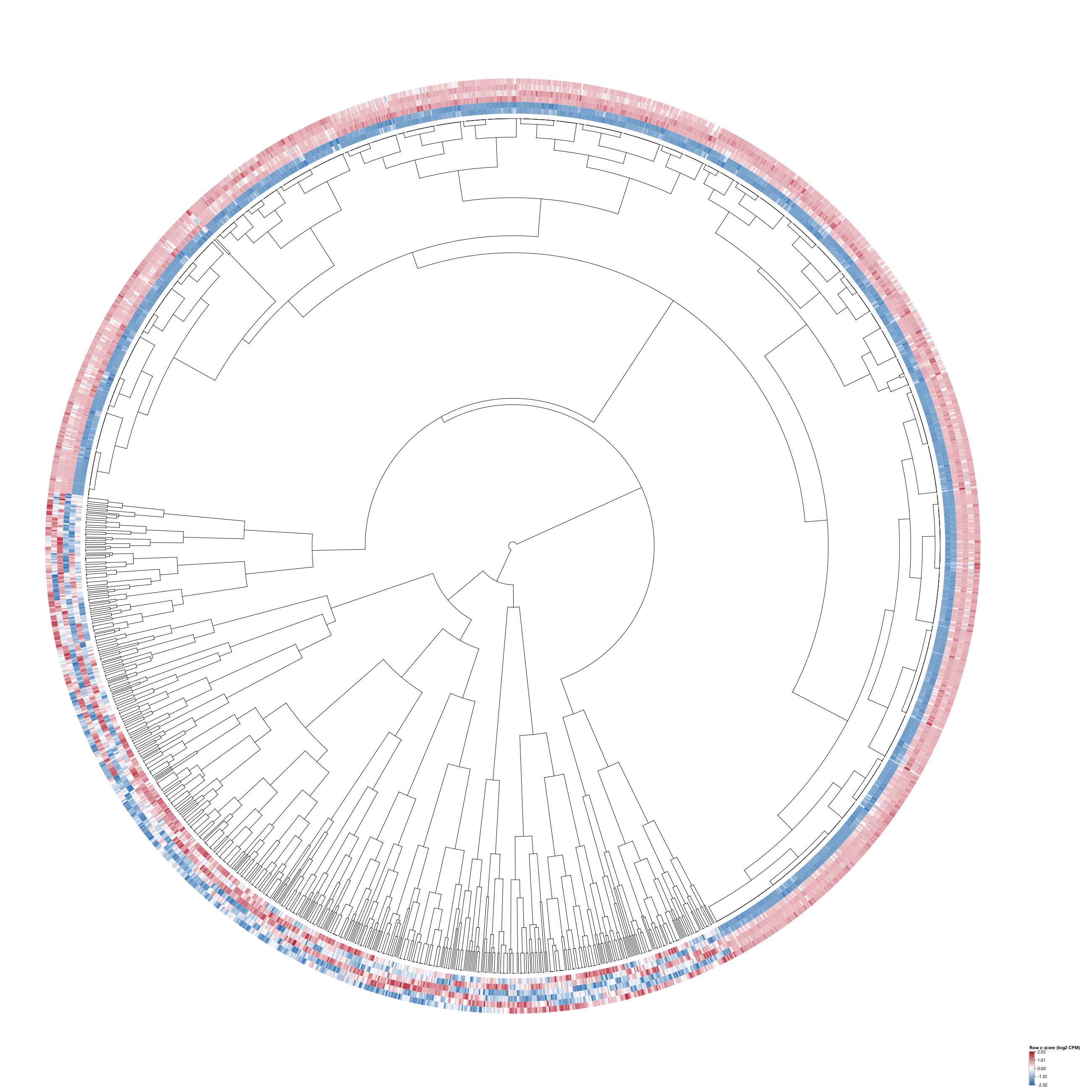

**Supp. Fig. S61. Aligned circular clustering heatmap (circ_align).** Two-thousand-gene clustering heatmap across the six samples (columns: 0h_1A, 0h_2A, 0h_3A, 6h_1A, 6h_2A, 6h_3A) showing row-wise z-scores of log2(CPM + 1) on a shared blue–white–red scale (limits ±2.0203). Canvas: 2,600 × 2,600 logical pixels; 2,000 leaves retained, leaf labels hidden. Aligned circular export of the same ultrametric hclust tree. Leaf positions and the PNG raster are identical to S60; PNG and PDF were exported separately. Exported as PNG and PDF.

### S62. Half-stadium arch clustering heatmap (arch)

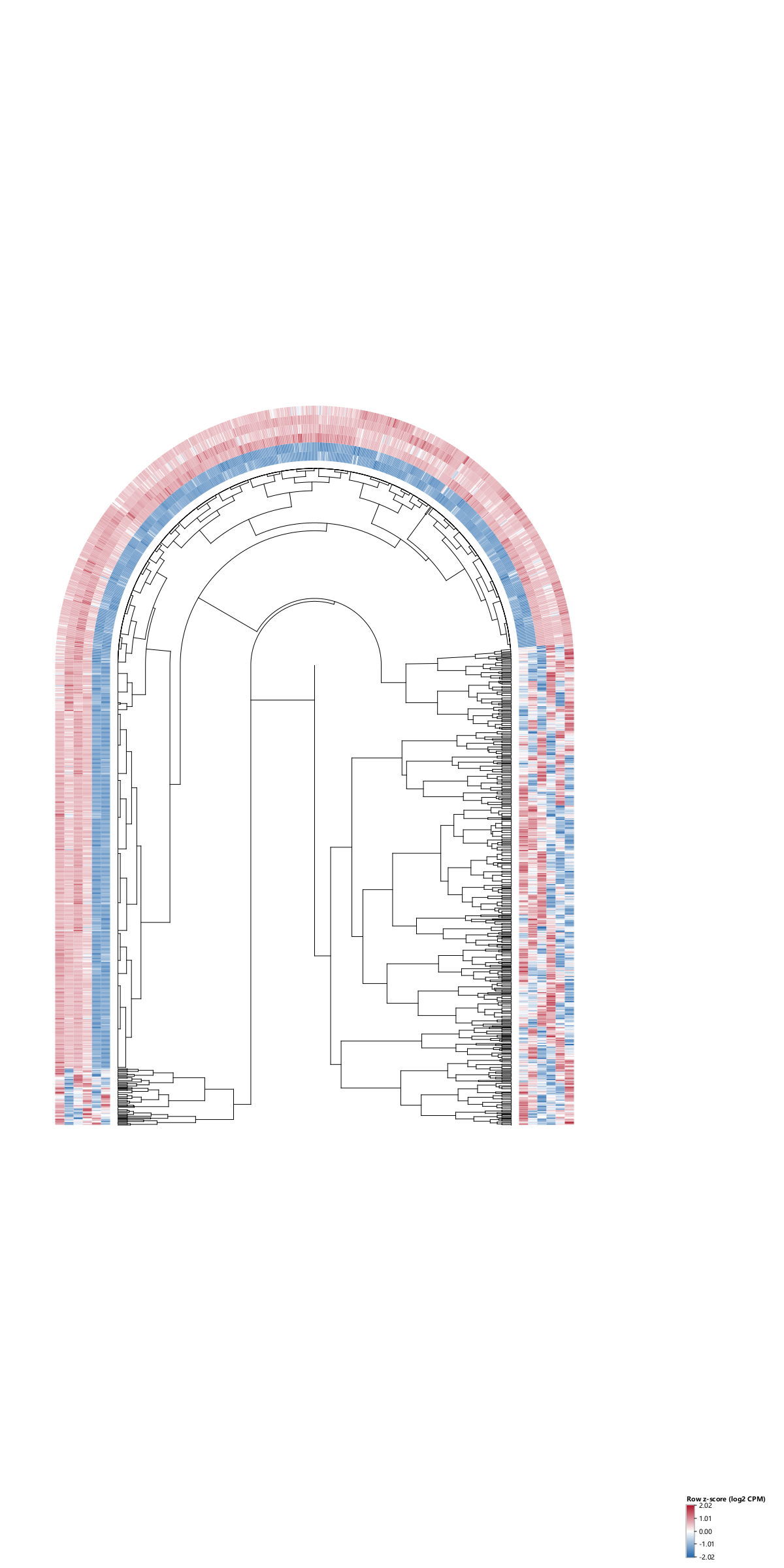

**Supp. Fig. S62. Half-stadium arch clustering heatmap (arch).** Two-thousand-gene clustering heatmap across the six samples (columns: 0h_1A, 0h_2A, 0h_3A, 6h_1A, 6h_2A, 6h_3A) showing row-wise z-scores of log2(CPM + 1) on a shared blue–white–red scale (limits ±2.0203). Canvas: 1,200 × 2,400 logical pixels; 2,000 leaves retained, leaf labels hidden. Half-stadium arch export of the same 2,000-gene hclust heatmap with the six sample columns in fixed order and the shared blue–white–red row z-score scale (limits ±2.0203). Leaf labels are hidden; all 2,000 leaves are retained. Exported as PNG and PDF.

### S63. Aligned arch clustering heatmap (arch_align)

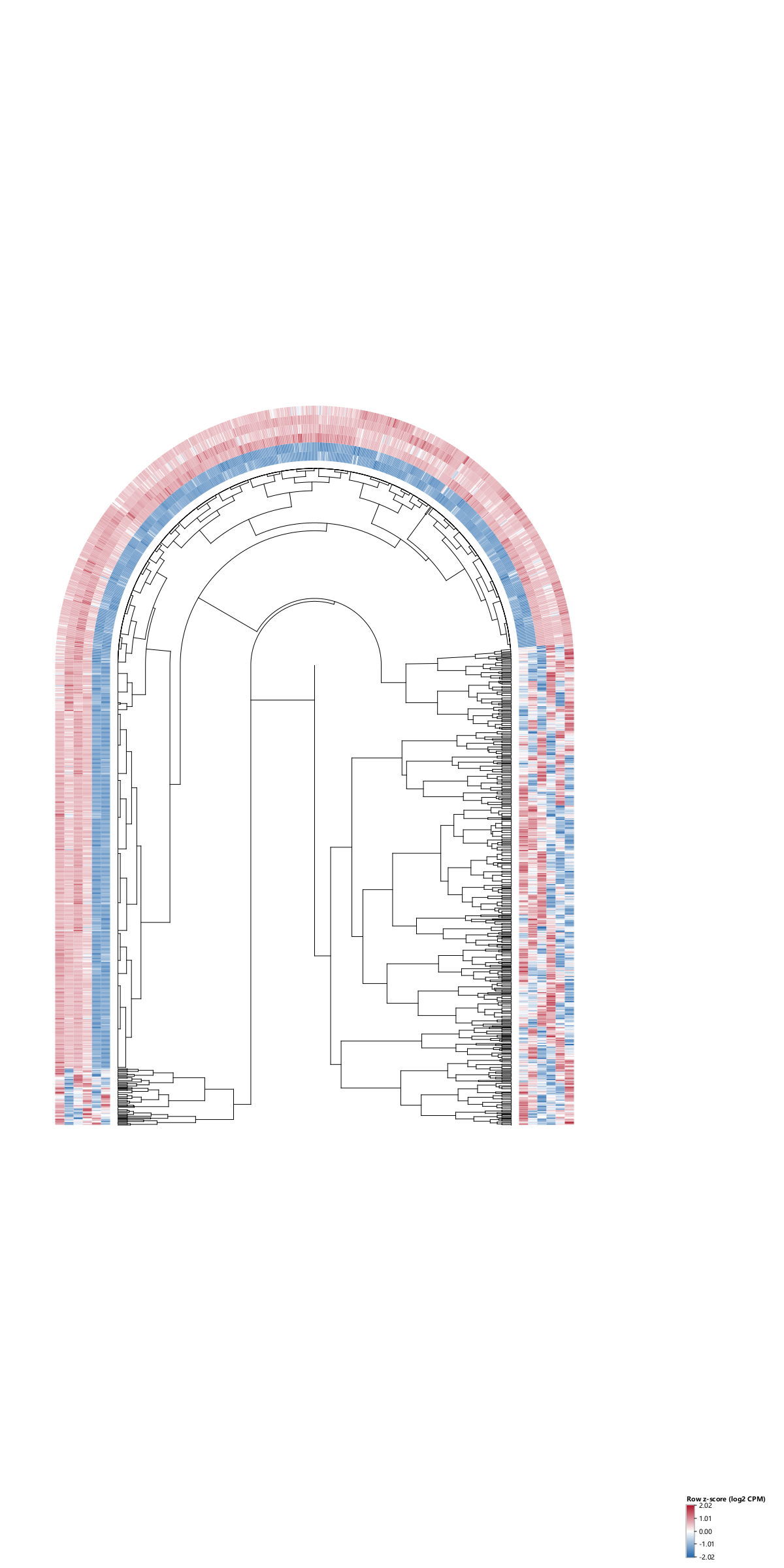

**Supp. Fig. S63. Aligned arch clustering heatmap (arch_align).** Two-thousand-gene clustering heatmap across the six samples (columns: 0h_1A, 0h_2A, 0h_3A, 6h_1A, 6h_2A, 6h_3A) showing row-wise z-scores of log2(CPM + 1) on a shared blue–white–red scale (limits ±2.0203). Canvas: 1,200 × 2,400 logical pixels; 2,000 leaves retained, leaf labels hidden. Aligned arch export of the same ultrametric hclust tree. Leaf placement and the PNG raster are identical to S62; PNG and PDF were exported separately. Exported as PNG and PDF.

### S64. Rightward slant clustering heatmap (slant, right)

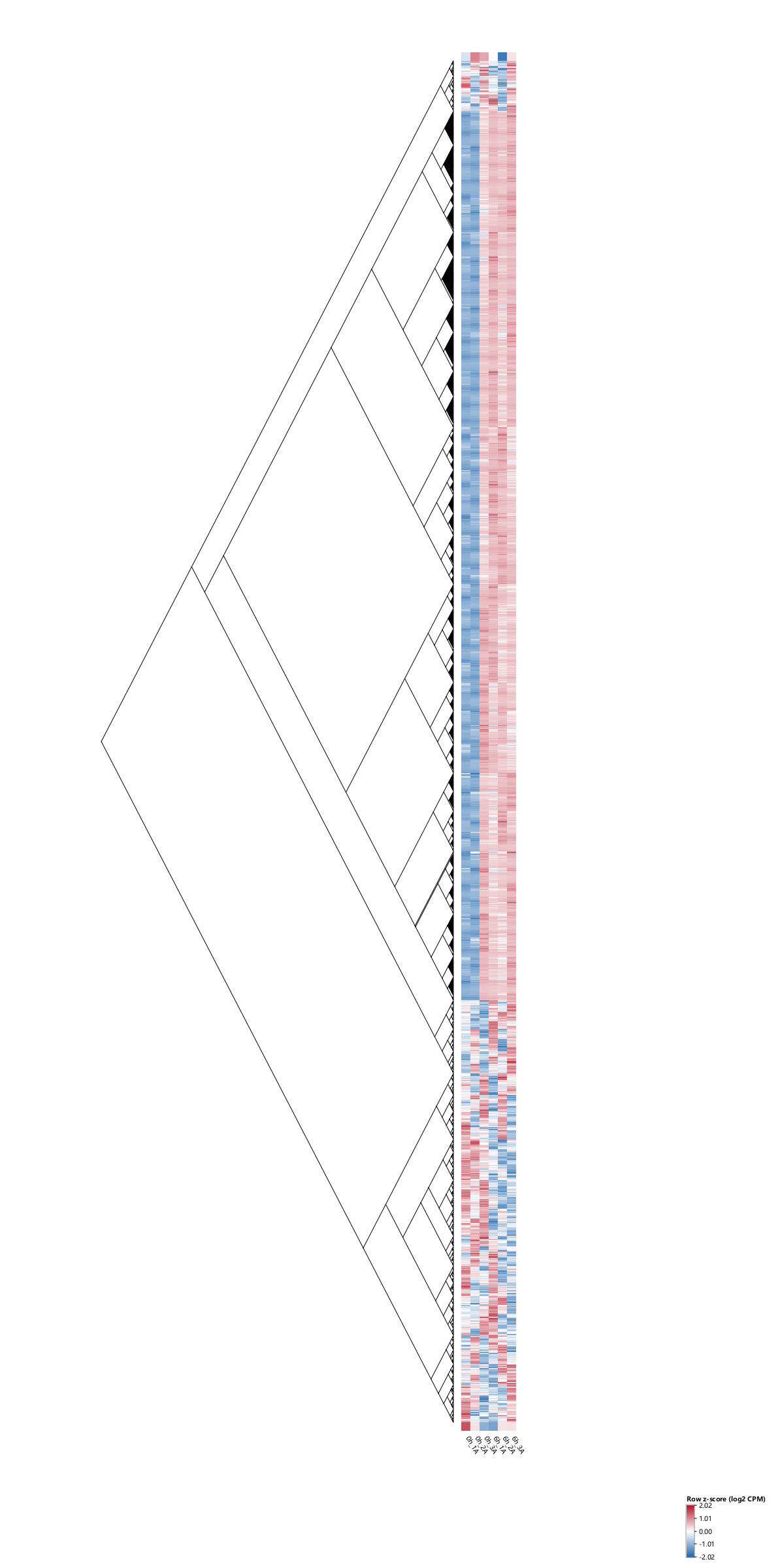

**Supp. Fig. S64. Rightward slant clustering heatmap (slant, right).** Two-thousand-gene clustering heatmap across the six samples (columns: 0h_1A, 0h_2A, 0h_3A, 6h_1A, 6h_2A, 6h_3A) showing row-wise z-scores of log2(CPM + 1) on a shared blue–white–red scale (limits ±2.0203). Canvas: 1,200 × 2,400 logical pixels; 2,000 leaves retained, leaf labels hidden. Slant layout rotated to the rightward orientation for the same 2,000-gene hclust heatmap and shared blue–white–red row z-score scale (limits ±2.0203). Leaf labels are hidden; all 2,000 leaves are retained. Exported as PNG and PDF.

### S65. Downward slant clustering heatmap (slant, down)

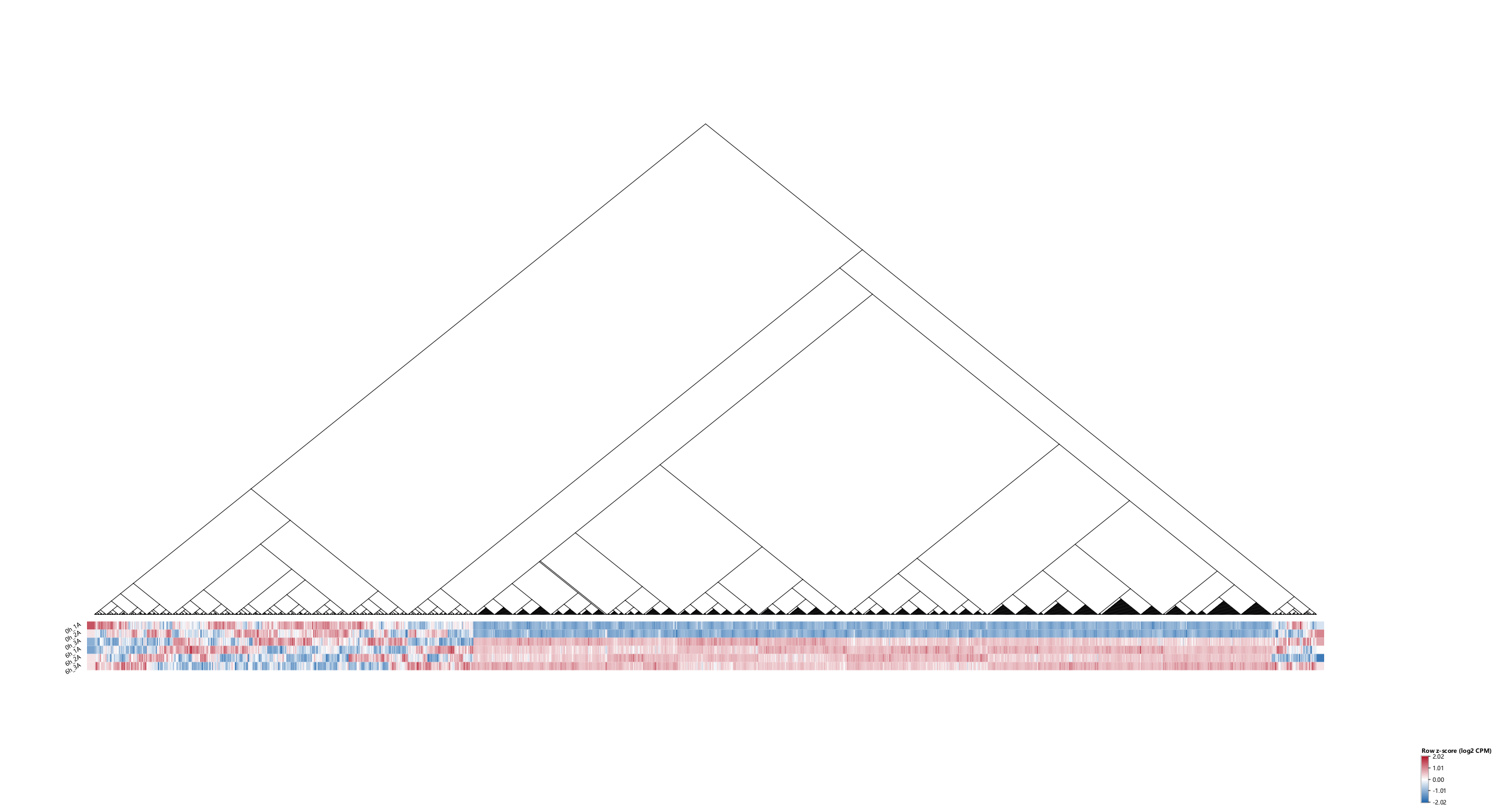

**Supp. Fig. S65. Downward slant clustering heatmap (slant, down).** Two-thousand-gene clustering heatmap across the six samples (columns: 0h_1A, 0h_2A, 0h_3A, 6h_1A, 6h_2A, 6h_3A) showing row-wise z-scores of log2(CPM + 1) on a shared blue–white–red scale (limits ±2.0203). Canvas: 2,600 × 1,400 logical pixels; 2,000 leaves retained, leaf labels hidden. Slant layout rotated to the downward orientation for the same 2,000-gene hclust heatmap and shared blue–white–red row z-score scale (limits ±2.0203). Leaf labels are hidden; all 2,000 leaves are retained. Exported as PNG and PDF.

### S66. Leftward slant clustering heatmap (slant, left)

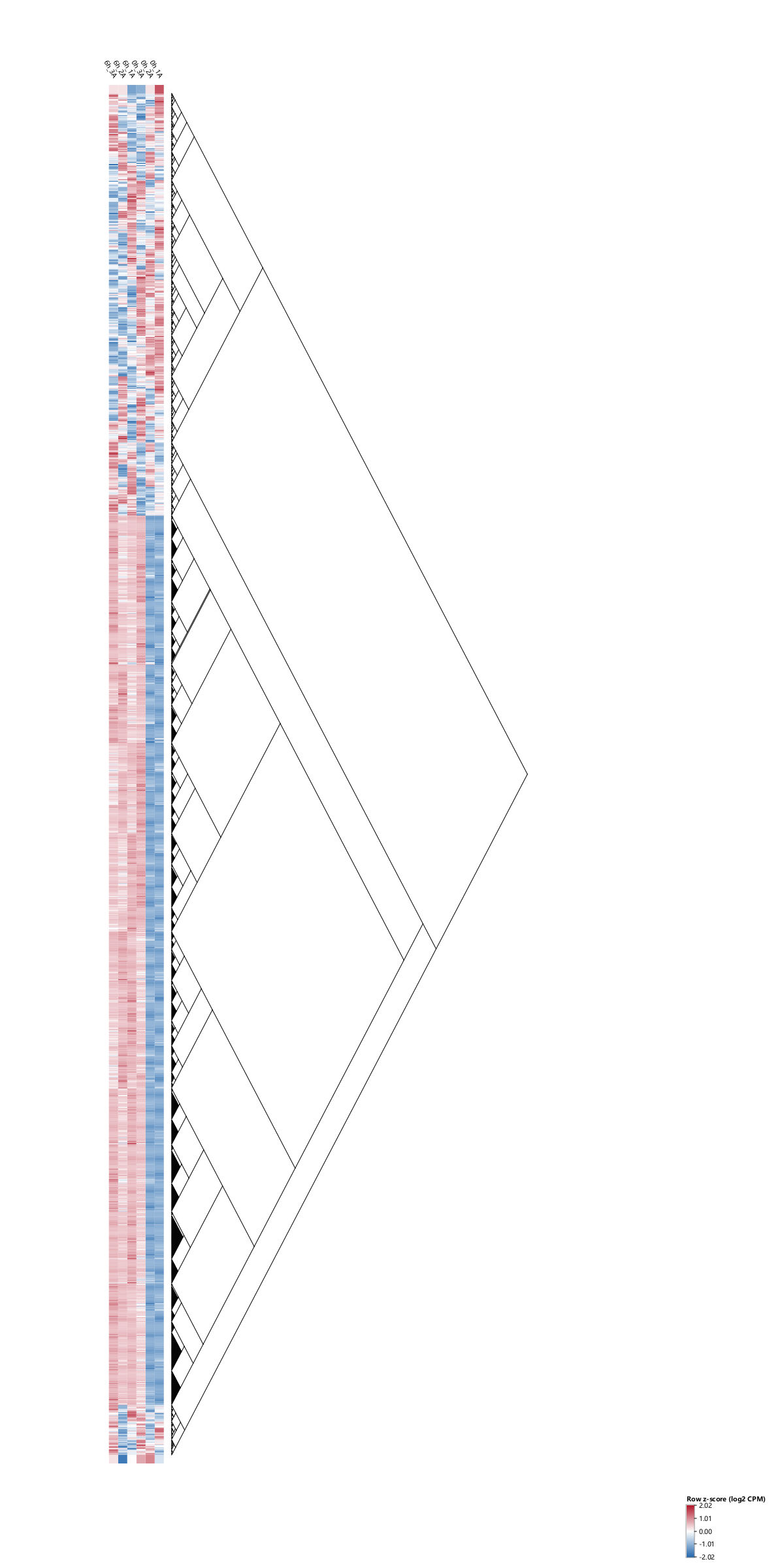

**Supp. Fig. S66. Leftward slant clustering heatmap (slant, left).** Two-thousand-gene clustering heatmap across the six samples (columns: 0h_1A, 0h_2A, 0h_3A, 6h_1A, 6h_2A, 6h_3A) showing row-wise z-scores of log2(CPM + 1) on a shared blue–white–red scale (limits ±2.0203). Canvas: 1,200 × 2,400 logical pixels; 2,000 leaves retained, leaf labels hidden. Slant layout rotated to the leftward orientation for the same 2,000-gene hclust heatmap and shared blue–white–red row z-score scale (limits ±2.0203). Leaf labels are hidden; all 2,000 leaves are retained. Exported as PNG and PDF.

### S67. Upward slant clustering heatmap (slant, up)

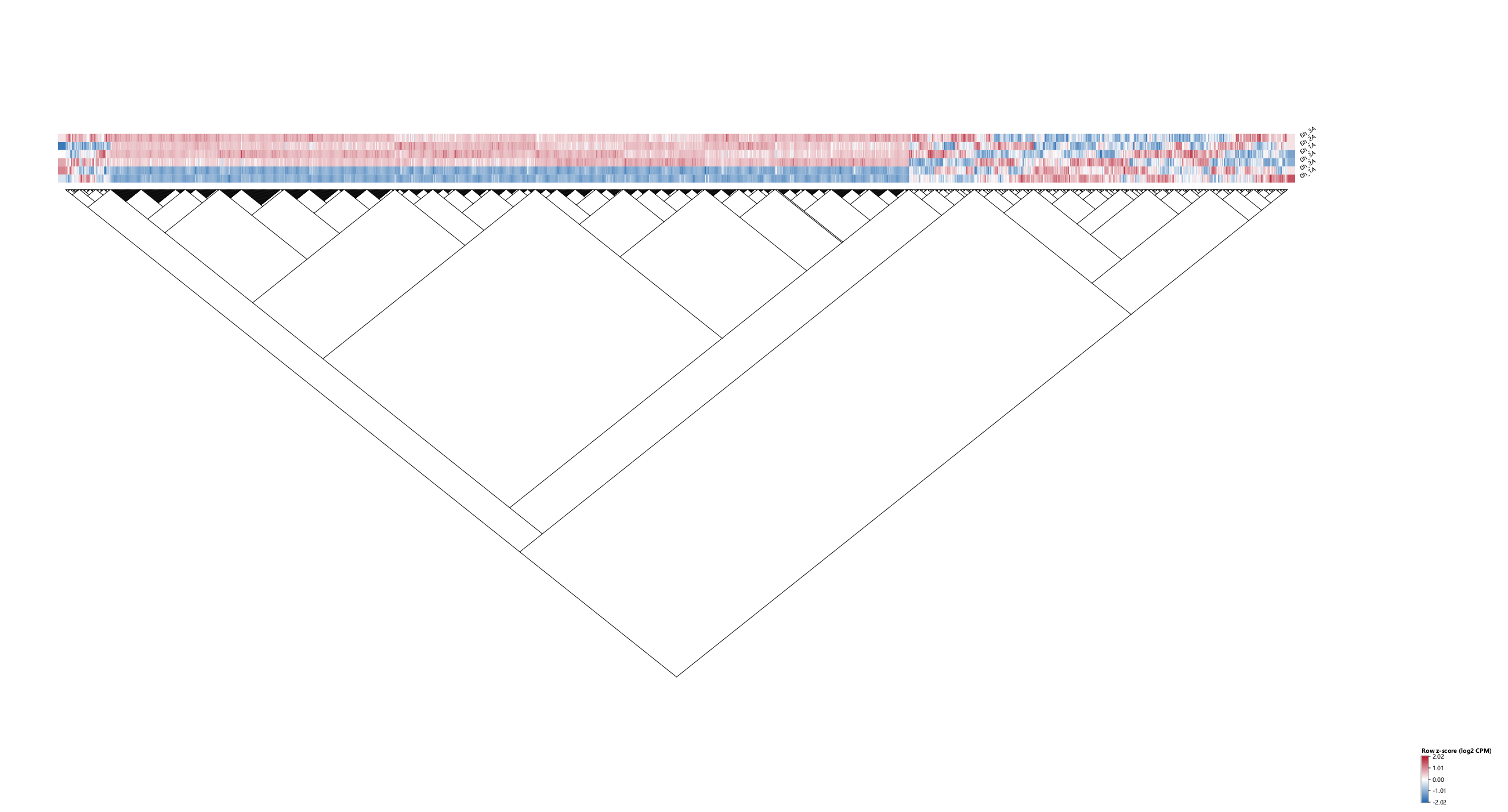

**Supp. Fig. S67. Upward slant clustering heatmap (slant, up).** Two-thousand-gene clustering heatmap across the six samples (columns: 0h_1A, 0h_2A, 0h_3A, 6h_1A, 6h_2A, 6h_3A) showing row-wise z-scores of log2(CPM + 1) on a shared blue–white–red scale (limits ±2.0203). Canvas: 2,600 × 1,400 logical pixels; 2,000 leaves retained, leaf labels hidden. Slant layout rotated to the upward orientation for the same 2,000-gene hclust heatmap and shared blue–white–red row z-score scale (limits ±2.0203). Leaf labels are hidden; all 2,000 leaves are retained. Exported as PNG and PDF.
